# A somatic model of IDH-mutant astrocytoma reveals spatially organized tumor states conserved in human disease

**DOI:** 10.64898/2026.12.02.770562

**Authors:** Aditya Shroff, Yu-Jui Ho, Cenk Celik, Aleksandra Bzura, Guidantonio Malagoli Tagliazucchi, Evangelia Fourli, Marina Wakid, Antonella Montinaro, Pinzhang Lu, Melanie Clements, Gordon Beattie, Felipe Galvez-Cancino, Jude Kendall, Craig Thrussell, Quan Shi, Yinchun Su, Sha Tian, Azadeh Ebrahimi, Thomas S. Jacques, Sergio A. Quezada, Nada Jabado, Timour Baslan, Emre Kocakavuk, Simona Parrinello, Paolo Salomoni, Maria Secrier, Scott W. Lowe, Henning Walczak

**Author notes:** These authors contributed equally to this work (Aditya Shroff, Yu-Jui Ho, Cenk Celik, Aleksandra Bzura). Shared senior authorship (Paolo Salomoni, Maria Secrier, Scott W. Lowe, Henning Walczak).

## Abstract

IDH-mutant (*IDH^mut^*) gliomas are incurable brain malignancies whose biology remains poorly understood because faithful models are limited. We established a somatic, immunocompetent mouse model of *IDH^mut^* astrocytoma (IDH-A) by combining *IDH1^R132H^* expression with *Trp53* loss and *Atrx* knockdown. Resulting tumors recapitulated histologic, genomic, epigenetic, and transcriptional features of human IDH-A. Multiregional and spatial transcriptomic analyses identified two previously unrecognized tumor states, neuro-developmental (*Neuro*) and tumor-immune microenvironmental (*TiME*), that coexisted within individual tumors in spatially segregated domains. *Neuro* and *TiME* were not uniquely associated with inferred genetic clones and were conserved in human *IDH^mut^* gliomas, where low *Neuro* in IDH-A and high *TiME* in *IDH^mut^* oligodendroglioma were independently associated with shorter overall survival. Thus, this model recapitulates key features of human disease while revealing conserved, clinically relevant intratumoral heterogeneity, providing a platform for discovering new biology and therapeutic vulnerabilities in *IDH^mut^* glioma.

**Statement of significance:** We establish a genetically and pathologically faithful somatic mouse model of IDH-mutant astrocytoma (IDH-A) that enables investigation of this difficult-to-model disease. The model uncovers spatially organized tumor states coupled to distinct tissue niches, revealing an additional dimension of glioma biology that can inform studies of disease progression and therapeutic response.

## Introduction

Most adult astrocytomas carry gain-of-function (GoF) mutations in the genes encoding isocitrate dehydrogenase (IDH) 1 or 2 (*IDH^mut^*). Since glioblastomas (GB) are IDH-wildtype (*IDH^wt^)* (1, 2), IDH mutations serve as diagnostic and prognostic markers for both *IDH^mut^* astrocytoma and oligodendroglioma (IDH-A and IDH-O) (3-5). IDH-A and IDH-O pose significant clinical challenges (6-9) because, despite surgery and subsequent chemo- and/or radiotherapy, patients often progress from lower- to higher-grade forms (1, 2, 10-15). While the molecular characterization of *IDH^mut^* gliomas has shed light on tumor heterogeneity, our grasp of the biology underlying their development and progression remains limited (16-21). A major barrier has been the paucity of faithful preclinical models that recapitulate the defining features and protracted evolution of human *IDH^mut^* gliomas. Such models are needed to investigate how these tumors develop, diversify, and progress, and to identify biological features that may create therapeutic vulnerabilities.

In IDH-O, *IDH* mutations coincide with co-deletion of chromosomal arms 1p and 19q, but rarely with mutations in the tumor suppressor *TP53* (encoding p53) (19, 22-24). In contrast, IDH-A typically harbors inactivating mutations in *TP53* and in the chromatin-remodeling factor *ATRX,* as well as a distinct set of copy number alterations (CNAs) (1, 2). Mutated IDH proteins possess neomorphic enzymatic activity that produces the oncometabolite D-2-hydroxyglutarate (2-HG), which competes for α-ketoglutarate-dependent dioxygenases, including the DNA and histone demethylating enzymes, thereby promoting broad increases in CpG island methylation and histone methylation, hallmarks of *IDH^mut^*-driven neoplasms (25-27). These genome-wide epigenetic changes have been linked to stalled glial differentiation (28, 29).

This mechanistic understanding of how IDH mutations drive cancer has provided a strong rationale for targeting mutant IDH therapeutically. Indeed, the neomorphic activity of mutant IDH proteins provides a compelling target for tumor-specific cancer therapies, and drugs targeting this activity were recently approved for patients with relapsed/refractory *IDH^mut^* acute myelogenous leukemia (30). Similarly, the mutant IDH inhibitor vorasidenib significantly improves progression-free survival in patients with grade 2 *IDH^mut^* gliomas (31), underscoring the therapeutic value of targeting a defining genetic lesion. However, *IDH^mut^* gliomas remain incurable and eventually progress, highlighting the need to understand the broader biological changes that accompany disease evolution.

The paucity of preclinical models that accurately replicate the molecular and histopathological features of *IDH^mut^* gliomas represents a significant barrier to studying their biology in an experimentally tractable setting. Existing genetically engineered mouse models (GEMMs) have various limitations, including the lethality associated with *IDHmut* expression during development and reliance on oncogenic alterations not typically found in human low-grade *IDH^mut^* gliomas, leading to high-grade glioma independent of *IDH^mut^* (32-36). Other models fail to show full neoplastic transformation (37) or are characterized by limited penetrance (38). Consequently, faithful and tractable preclinical models that recapitulate *IDH^mut^* gliomas would provide a powerful platform for investigating tumor development, evolution, intra-tumoral heterogeneity, and interactions with the tumor microenvironment (TME), while enabling the discovery of new therapeutic strategies tailored to these gliomas.

To overcome these limitations, we employed *in-vivo* somatic tissue engineering to generate a novel preclinical model of human IDH-A by targeting neural stem/progenitor cells (NPCs) in the early postnatal mouse brain (39-45). This approach yielded high-penetrance gliomas that faithfully recapitulate the histopathology and molecular features of human grade-3 IDH-A. Using this model as a discovery platform, integrative genomic, multiregional, and spatial analyses uncovered two previously unrecognized tumor states — *TiME* and *Neuro* — defined by distinct transcriptional programs and spatial organization. Intriguingly, these states co-occur within individual tumors but occupy distinct spatial niches associated with different proliferative and microenvironmental features. Importantly, these tumor states are conserved in human *IDH^mut^* gliomas and are associated with clinical outcomes, underscoring both the translational relevance of the model and its ability to reveal clinically meaningful biology.

## Results

### Somatic genome engineering models human *IDH^mut^* astrocytoma

To model the molecular features of human IDH-A, we used somatic engineering to introduce genetic elements that mirror the three main genetic drivers of human IDH-A (*IDH1*^R132H^, *TP53* loss, and *ATRX* loss) into the brains of postnatal mice via *in-vivo* postnatal electroporation (PE) at postnatal day 1-2 (P1-P2) (39, 40, 44-46) **(Figure 1A).** Specifically, the subventricular zone (SVZ) neural stem/progenitor cell (NSC/NPC) niche was electroporated with a mixture of four plasmids – (*i*) a transposon-integratable vector expressing *IDH1*^R132H^ (*IDH^mut^*) or wild-type *IDH1* (*IDH^wt^)* with a green fluorescent protein (GFP) reporter, (*ii*) a transposon-integratable vector expressing a pre-validated *Atrx*-targeting shRNA, (*iii*) a non-integrating plasmid co-expressing a *Trp53*-targeting single guide RNA (sgRNA) and Cas9 [47], and (*iv*) a transposase vector (44) (**Figure 1A**; *IDH^mut^*-AP). As controls, we electroporated the same niche with an EV-AP four-plasmid mixture, in which the *IDH1*-encoding plasmid was replaced with empty vector (EV) or with an EV-Control mixture consisting of EV combined with a scrambled sgRNA and shRNA (**Figures S1A and S1B**). These combinations, designated *IDH^mut^*-AP and *IDH^wt^*-AP, were designed to produce stable expression of *IDH^mut^* or *IDH^wt^*, knockdown of *Atrx*, and CRISPR–Cas9-mediated disruption of the *Trp53* gene.

**Figure 1.**
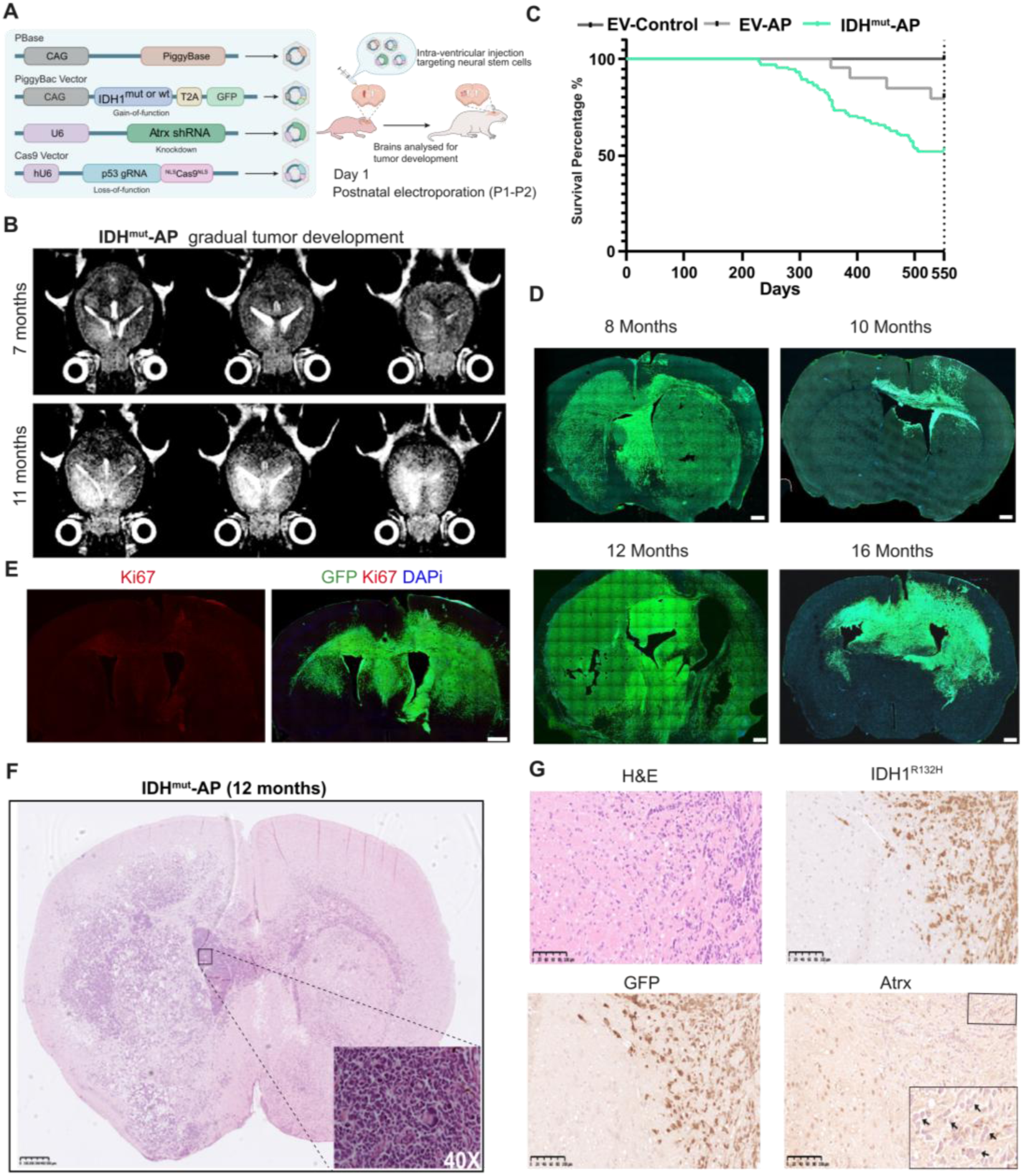
Expression of mutant IDH1 combined with inactivation of p53 and Atrx induces diffuse tumorigenesis. **A.** Schematic of the process of targeting NPC/NSCs in postnatal pups. **B.** MRI scans display tumor growth over time. Each row displays sequential images from one MRI scan at the mentioned time points, arranged from inferior/ventral (left) to superior/dorsal (right). Together these show the presence of the tumor in different regions of the brain. The images shown are representative of 4 mice analysed between 4 and 12 months. **C.** Kaplan–Meier survival curve comparing *IDH^mut^*-AP (n=76; 37 reached the humane endpoint due to brain tumors; median survival 367 days), EV-AP (n=21; 4 reached the humane endpoint due to brain tumors), and EV-Control (n=5). **D.** Confocal image of immunofluorescence (IF) for GFP along with DAPI staining on 50μm coronal sections of *IDH^mut^*-AP fixed brain tissue at the mentioned times post-PE. Tile scans were generated using confocal microscopy. Scale bar: 500μm. **E.** Confocal image of IF staining on a 50μm coronal section of fixed brain tissue from an *IDH^mut^*-AP mouse. Images are representative of results from 5 such mice at 10-15 months post-PE. Confocal images display co-staining with GFP, proliferation marker Ki67, and DAPi. Scale bar: 500μm. **F.** Histopathological analysis with Haematoxylin and Eosin (H&E) staining of brain from an *IDH^mut^*-AP mouse at the humane endpoint. The image is representative of results from 8 mice analyzed. Scale bar, 500μm. **G.** Immunohistochemistry (IHC) staining correlated *IDH^mut^*-AP tumor cells with GFP and IDH1^R132H^ expression with the absence of Atrx expression from sequential sections obtained from the same mouse brain. Scale bar, 50μm.

Electroporated mice were monitored using longitudinal small-animal magnetic resonance imaging (MRI), and brain neoplasms were collected and analysed when they reached either the humane (see Methods) or experimental endpoint (550 days post PE). MRI assessment revealed that a subset of *IDH^mut^*-AP mice developed lesions at 4-7 months (**Figures 1B and S1C**). These lesions progressed slowly into diffuse, infiltrating neoplasms by 7-11 months (**Figure 1B**), with ∼50% of mice succumbing between 7.5 and 18 months after PE (median survival: 367 days) (**Figures 1C and 1D**). At the experimental endpoint, ∼30% of *IDH^mut^*-AP mice remained tumor-free, whereas an additional ∼20% harbored microscopic lesions characterized by GFP+Ki67+ cells outside of the targeted SVZ region, consistent with early neoplasia with incomplete transformation (**Figure S1D**). In agreement with a previous study reporting the transforming capacity of *IDH^wt^* overexpression in another glioma model (47), ∼35% of *IDH^wt^*-AP mice also developed tumors **(Figure S1E)**. Whilst some EV-AP mice developed tumors, they occurred less frequently (∼18%) and with substantially longer latency than *IDH^mut^*-AP tumors (**Figure S1D**).

Histopathologically, *IDH^mut^*-AP tumors closely resembled human diffuse astrocytomas, similar to Astrocytoma, IDH mutant, CNS WHO Grade 3, displaying diffuse parenchymal infiltration, cytological anaplasia, focal vacuolation, and subventricular invasion (10, 48, 49) (**Figure 1F, Table S1**). Immunohistochemical (IHC) analysis of sequential tumor sections confirmed that GFP positivity correlated with *IDH^mut^* expression and *Atrx* knockdown (**Figures 1G; S1F, S1G**), and sequencing of DNA isolated from tumor-containing regions revealed indels at the targeted *Trp53* locus (**Figure S2A-D and Table S2**). Most tumors (∼80%) contained a uniform single-base-pair indel, consistent with derivation from a dominant genetic clone, although several displayed multiple editing events consistent with multiple tumor-initiating events (**Figures S2B-D**). Collectively, these findings demonstrate that somatic introduction of the defining genetic alterations of human IDH-A is sufficient to generate diffusely infiltrating astrocytomas that recapitulate key histopathological features of the human disease.

### The somatic IDH-A model recapitulates the phenotypic and genomic features of the human disease

Having established that somatic genome engineering generates diffusely infiltrating IDH^mut^ astrocytoma in the mouse brain, we next asked whether these tumors recapitulate the phenotypic and genomic features of human disease. To characterize the resulting tumors, we performed immunofluorescence (IF) analysis to visualize the major CNS cellular lineages. During the early stages (i.e., 4-5 months after PE), *IDH^mut^*-AP lesions were positive for the astrocyte lineage cell marker GFAP (**Figure S1C; bottom panel**). At endpoint, tumors co-expressed GFAP and the NPC marker Nestin, which is often expressed in human gliomas (50) (**Figures 2A and S2E**). GFP+ cells were largely Ki67-positive and frequently lacked expression of the neuronal marker NeuN (**Figures 1E, 2A, S2E and S2F**). *IDH^wt^*-AP tumors displayed a similar pattern of Ki67, Nestin, and NeuN expression (**Figure S2G**). Thus, *IDH^mut^*-AP brain tumors display an immunophenotype characteristic of poorly differentiated astrocytic gliomas.

**Figure 2.**
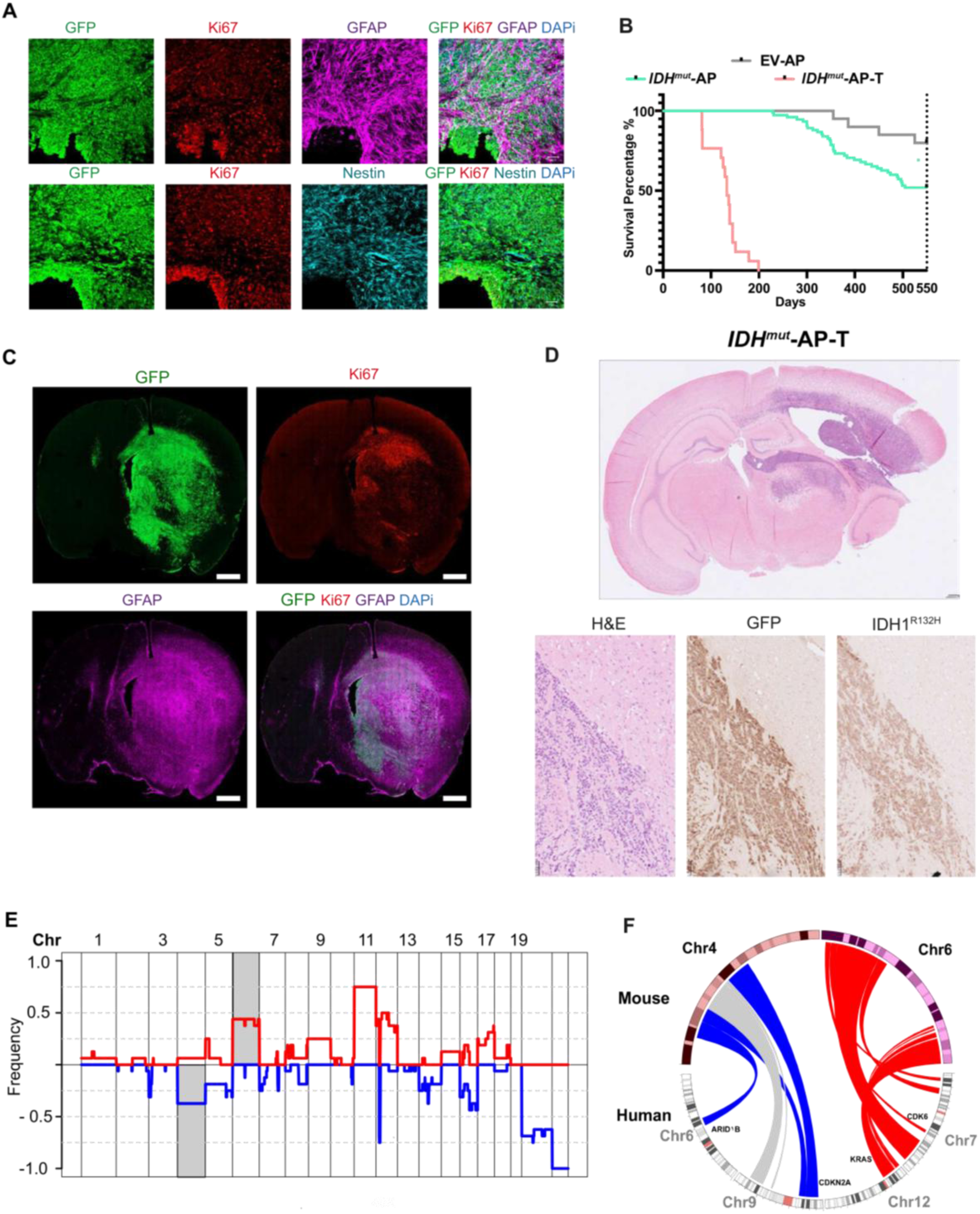
PE-derived primary and transplanted *IDH^mut^* murine glioma phenotypes, with an altered chromosomal landscape, closely recapitulate human IDH-A tumors. **A.** Representative confocal images of immunofluorescence (IF) staining on 50μm coronal sections of *IDH^mut^*-AP fixed tumor tissue analysis with GFP, proliferation marker Ki67, GFAP, and Nestin, along with DAPI when mice reached humane endpoint. Images are representative of results from 10 mice. Scale bars, 50μm. **B.** Kaplan–Meier survival curve comparing the EV-AP mice (n=21); *IDH^mut^*-AP mice (PE-derived primary; n=76); and *IDH^mut^*-AP-T mice (transplant-derived; n=17; median survival 133 days). The EV-AP and *IDH^mut^*-AP mice are the same as those shown in Figure 1C. **C.** Representative confocal tile scan image of immunofluorescence (IF) for GFP, Ki67 and GFAP on coronal sections of post-transplantation tumors (*IDH^mut^*-AP-T) in mice that reached the humane endpoint. Images are representative of results from 5 mice. Scale bar 500μm. **D.** H&E staining and IHC for GFP and IDH1R132H of *IDH^mut^*-AP-T tumors developed from the syngeneic model. Images are representative of results from 5 mice. Scale bars: 250 μm (top), 50μm (bottom). **E.** Frequency-plot depiction of recurrent CNAs found from sequencing *IDH^mut^*-AP tumors (n=17). Chromosome annotations highlighted with grey columns indicate the locations of alterations found to be recurrent at statistically significant frequencies. **F.** Human-mouse synteny Circos plot rendering of selected alterations on mouse chromosomes 4 and 6 from the mouse *IDH^mut^*-AP tumors (n=17) and human TCGA IDH-A tumors (n=147). Red, gains; blue, losses; grey, non-significant.

To assess the tumor-propagating potential of *IDH^mut^*-AP tumors, we performed syngeneic transplantation experiments. A total of 1x10^5^ tumor cells derived from micro-dissected primary tumors were injected intracranially into immunocompetent recipient mice (**Figure S3A**). All mice that had received such *IDH^mut^*-AP primary tumor cell transplants developed brain tumors (*IDH^mut^*-AP-T) with significantly shorter latency (median survival: 133 days) (**Figure 2B**). Transplanted tumors retained the histological characteristics of the primary lesions, including extensive GFAP+ regions (**Figures 2C, 2D, and S3B**). Serial transplantation of *IDH^mut^*-AP-T tumor cells resulted in more rapidly progressing tumors that retained *IDH^mut^* expression (**Figures S3C and S3D**). These findings establish a robust and renewable platform for mechanistic and preclinical studies.

Because recurrent CNAs represent a defining molecular feature of human IDH-A (51-53), we next asked whether they also arise during tumor evolution in our model. Sparse whole-genome sequencing (sWGS) of transplanted tumors revealed altered karyotypes containing recurrent CNAs (2, 23, 24) (**Figures 2E, 2F, S3E, S3F and Table S3**), including gains on chromosome 6 encompassing the validated glioma oncogenes *Cdk4* and *Ccnd2,* as well as *Kras*, and losses on chromosome 4 containing the tumor suppressor genes *Cdkn2a/b* (19, 52, 53), *mTap*, and the type-I interferon (IFN-I) gene cluster (54). These alterations are syntenic with recurrent CNAs observed in human IDH-A, including gains of chromosomal arms 7q and 12p (syntenic to murine chromosome 6), and deletions of 9p and 6q (syntenic to murine chromosome 4) (**Figure 2F**) (2, 55, 56). Notably, deletion of the syntenic 9p region, encompassing both the *CDKN2A/B* and *IFN-I* loci, has been associated in patients with progression to higher-grade IDH-A and poor clinical outcome (57) (58). Thus, in addition to recapitulating recurrent genomic features of human IDH-A, the model acquires molecular alterations associated with human disease progression. This convergence suggests that tumors arising in the model undergo selective genomic changes similar to those observed during progression of human IDH-A.

### The somatic IDH-A model recapitulates the epigenetic hallmarks of human *IDH^mut^* **astrocytoma**

Human *IDH^mut^* gliomas display a distinct epigenetic landscape, including the CpG island hypermethylation phenotype (CIMP+), which is primarily driven by 2-HG-mediated inhibition of the ten-eleven translocation (TET) family of methylcytosine (mC) dioxygenases (25, 26) and declines as tumors transition to higher grade gliomas (59). To determine whether the somatic IDH-A model recapitulates this defining epigenetic hallmark, we first assessed the functional consequences of mutant IDH expression. Mass-spectrometric analysis of primary tumors revealed an ∼1,000-fold increase in 2-HG levels in *IDH^mut^*-AP tumors compared to *IDH^wt^*-AP lesions (**Figure 3A**). Immunofluorescence of tumor sections revealed that this increase in 2-HG was accompanied by a marked decrease in 5-hydroxy-mc (5-hmc) levels, but no detectable change in 5-mc levels, observed within GFP-positive tumor regions (**Figures 3B and S4A**), consistent with inhibition of TET activity by mutant IDH. Together, these findings confirm that mutant IDH is functionally active in the model and induces biochemical changes associated with the characteristic epigenetic landscape of human *IDH^mut^* gliomas.

**Figure 3.**
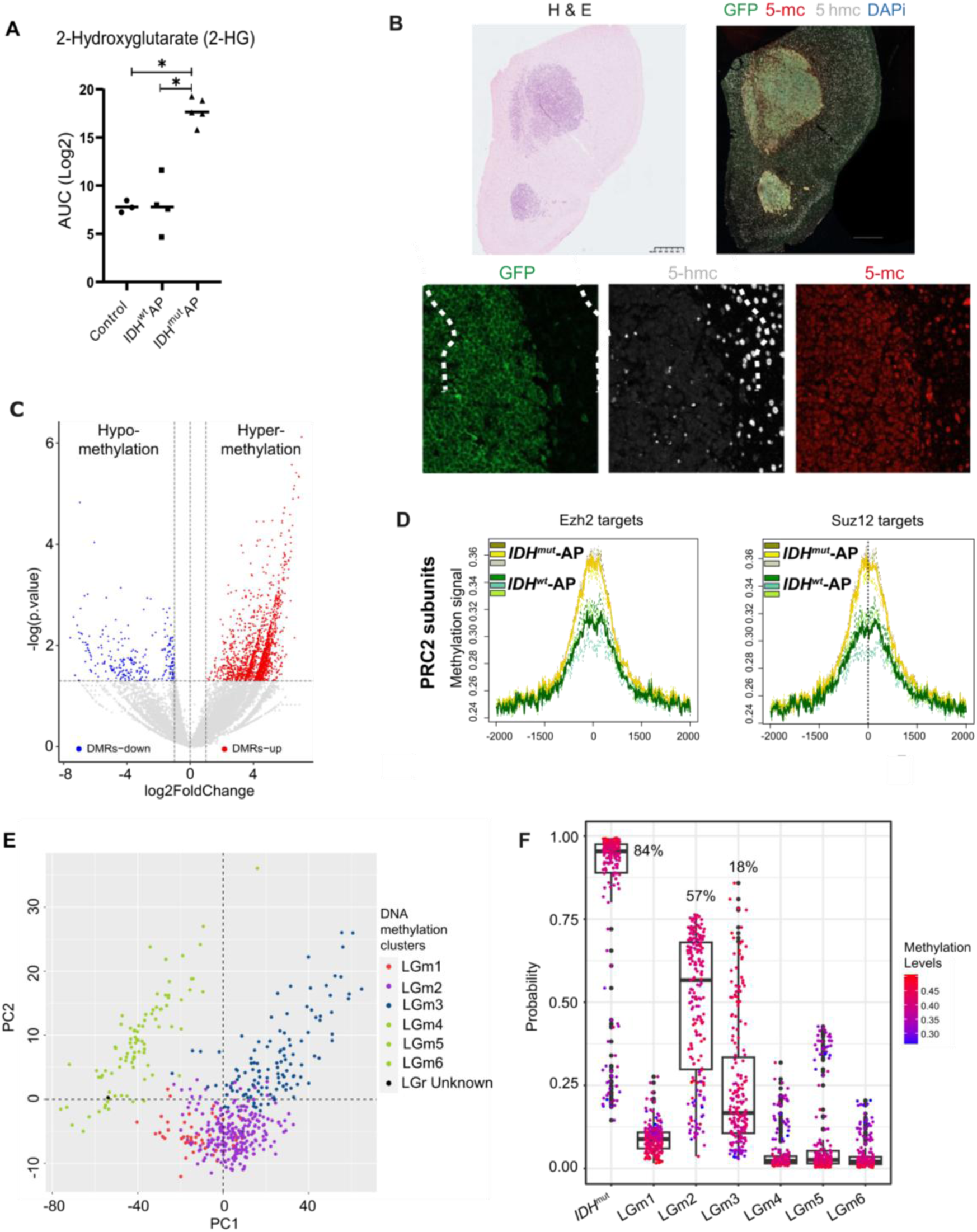
Murine *IDH^mut^* gliomas recapitulate the hypermethylation phenotype of human IDH-A. **A.** Mass spectrometry analysis run on normal and tumor tissue to calculate 2-HG metabolite area under the curve normalized to brain tissue weight. EV-Control, n=3 mice; *IDH^wt^*-AP, n=4; *IDH^mut^*-AP, n=5. **B.** Top: H&E of *IDH^mut^*-AP tissue section followed by IF staining on the subsequent paraffin-embedded sections. Bottom: Representative images of each stain near the tumor margin. Scale 50μm. **C.** Volcano plot highlighting differentially methylated regions (DMRs) identified by bisulphite sequencing comparing *IDHmut*-AP vs. *IDHwt*-AP tumor tissue (n = 3 mice per condition). Red and blue dots indicate regions that are hypermethylated or hypomethylated, respectively, in the mutant compared to the wild type and meet both thresholds (*p* ≤ 0.05 and |log₂ fold change| > 1). **D.** DNA methylation mean signal in each of three *IDH^mut^*-AP samples and three *IDH^wt^*-AP samples within a 4kb window around the binding site of the respective TF targets. Each color represents one mouse. **E.** PCA plot applying the murine *IDH^mut^*-AP methylation signature to TCGA-LGG tumor samples. The individual human tumors are colored according to previously defined methylation subgroups by Ceccarelli et al.(16). The murine signature distinguishes the LGm4, 5, and 6 tumors (green), which are typically *IDH^wt^*, from the LGm1 (red), LGm2 (purple), and LGm3 (blue) tumors, which are typically *IDH^mut^*. **F.** Results of the machine learning classifier trained to identify methylation profiles resembling the murine tumor signature. based on global methylation profile of TCGA glioma patient samples. The classifier was applied to TCGA glioma samples, grouped on the x-axis according to their known molecular classification, including IDH status and IDH-mutant methylation subgroups LGm1–6. The y-axis represents the probability assigned by the classifier that each sample exhibits a murine-like methylation signature. Every dot corresponds to a sample, and it is colored according to its global methylation level. In box-and-whisker plots, the upper and lower hinges represent the 75th and 25th percentiles, respectively. The center line represents the median. The whiskers extend to the largest and smallest values within 1.5 times the interquartile range. The percentages displayed beside selected boxes indicate the fraction of samples within the respective known TCGA group classified as exhibiting a murine-like methylation signature with a probability threshold of >50% (i.e. 84% of all true *IDH^mut^* samples, 57% of true LGm2 samples and 18% of true LGm3 samples).

To define these epigenetic alterations at genome-wide resolution, we performed whole-genome bisulfite sequencing on *IDH^mut^*-AP and *IDH^wt^*-AP tumors (n=3 for each condition). *IDH^mut^*-AP tumors exhibited widespread DNA hypermethylation relative to *IDH^wt^*-AP tumors (**Figures S4B-C**), together with distinct clustering based on CpG methylation patterns (**Figure S4D**). Differential methylation analysis between the two groups identified 1,973 differentially methylated regions (DMRs) (**Figures 3C and S4E**). Hypermethylated DMRs predominantly included exons (21%) and promoters (16%) (**Figure S4F**).

To identify the biological processes associated with these epigenetic alterations, gene ontology (GO) analysis of genes associated with hypermethylated DMRs revealed enrichment for programs linked to FGFR signaling, neuronal differentiation, Wnt signaling, cell adhesion, and lipid metabolism (**Figures S4G-H**). Furthermore, hypermethylated regions were enriched for targets of enhancer of zeste 2 (EZH2) and suppressor of zeste 12 (SUZ12), essential components of the Polycomb Repressive Complex 2 (PRC2) (60). (**Figures 3D, S4G and S4H**). These findings are consistent with previous reports demonstrating coordinated DNA and histone methylation-mediated silencing of PRC2 target genes in *IDH^mut^* gliomas (61, 62).

We next asked whether these epigenetic alterations are conserved in human disease. To this end, we applied a logistic regression classifier, as previously described (63) (see Methods), to compare the DNA methylation patterns of murine *IDH^mut^*-AP tumors with patterns observed in different human *IDH^mut^* glioma methylation subtypes (LGm1-3) and the associated CpG island methylator phenotype (CIMP) (16, 26). Using human gliomas from The Cancer Genome Atlas (TCGA) (16), we examined methylation levels at genomic regions corresponding to the murine *IDH^mu^*^t^-AP DMRs. Applied to TCGA lower-grade gliomas, the murine signature separated the LGm4–6 methylation subgroups, which are typically IDH^wt^, from the LGm1–3 subgroups, which are typically IDH^mut^ (**Figure 3E**). Based on methylation patterns at these loci, the classifier distinguished human *IDH^mut^*-CIMP-positive from *IDH^wt^*-CIMP-negative gliomas (**Figure S4I**) and assigned *IDH^mut^* samples in the TCGA cohort a high probability (84%) of exhibiting a murine-like methylation signature (**Figure 3F**). When evaluated across the established methylation subclasses, the murine *IDH^mu^*^t^-AP methylation profiles showed the strongest probability of belonging to the LGm2 subtype (16), which predominantly comprises triple-mutant (*IDH^mut^; ATRX^def^; TP53^def^*) IDH-A (**Figure 3F**). Collectively, these findings establish that the somatic IDH-A mouse model recapitulates key epigenetic features of human *IDH^mut^* astrocytoma, including methylation patterns of the human disease.

### Transcriptional programs of human *IDH^mut^* astrocytoma are conserved in the somatic IDH-A model

Because epigenetic alterations ultimately shape transcriptional output, we next asked whether the methylation landscape observed in the somatic IDH-A model is accompanied by transcriptional programs characteristic of human *IDH^mut^* astrocytoma. To address this, we integrated bulk RNA-sequencing (RNA-seq) data from murine gliomas with patient-derived transcriptomic datasets. Principal-component analysis (PCA) and unsupervised clustering of differentially expressed genes (DEGs) clearly separated murine *IDH^mut^*-AP from *IDH^wt^-*AP gliomas and controls (**Figures 4A, 4B and Table S4**). Gene set enrichment analysis (GSEA) demonstrated enrichment of transcriptional programs associated with malignant transformation, including DNA replication, cell cycle regulation, differentiation, DNA damage, and mismatch DNA repair (**Figures 4C and S5A-C**), similar to transcriptional programs previously described in human *IDH^mut^* gliomas (16, 64, 65). Similar transcriptomic profiles were observed in transplanted *IDH^mut^*-AP-T tumors (**Figures S5D and S5E**), indicating that these transcriptional programs are maintained during serial tumor propagation.

**Figure 4.**
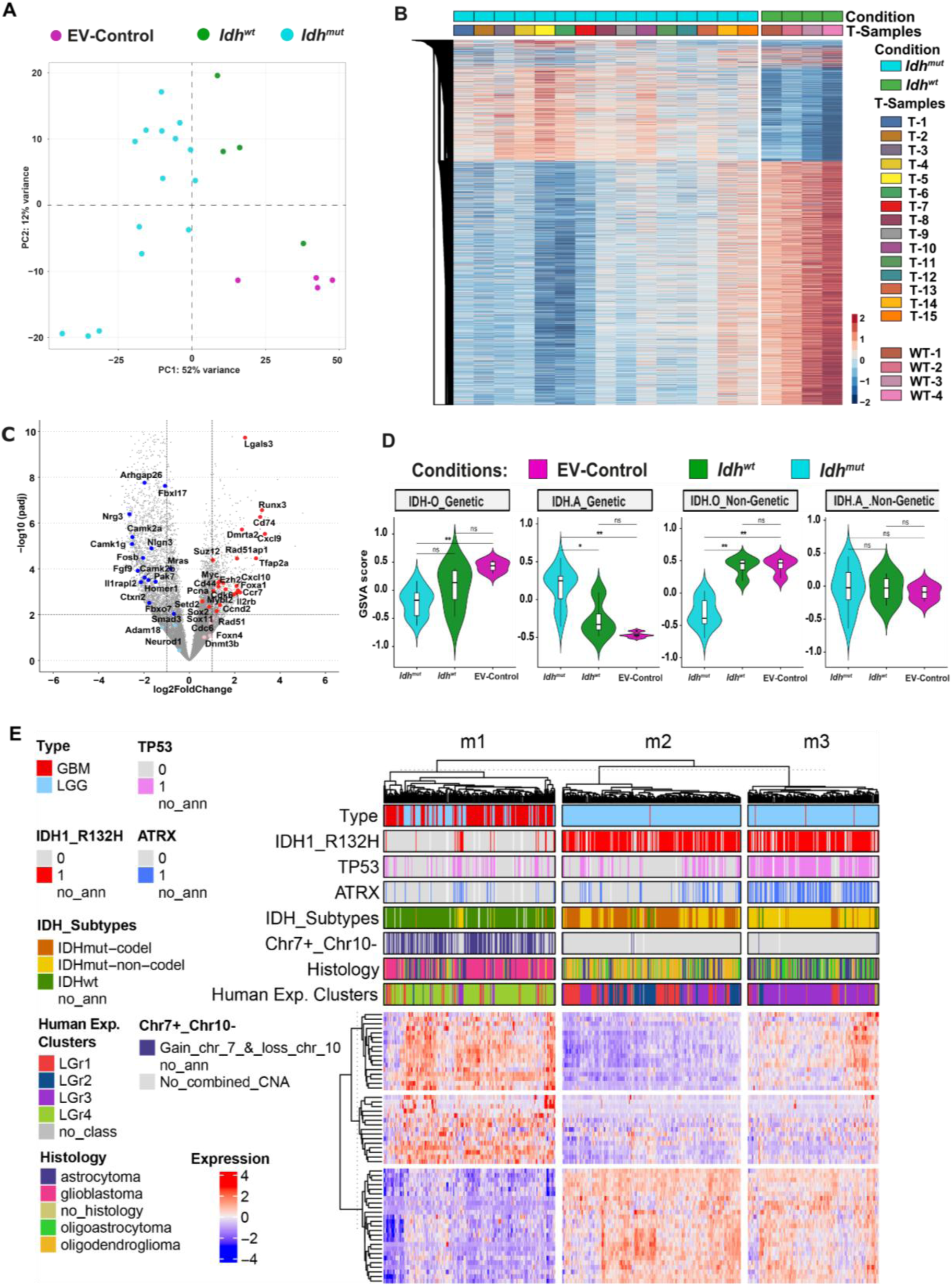
Transcriptional profiles of murine *IDH^mut^* astrocytomas are consistent with human *IDH^mut^* glioma subtypes. **A.** PCA-plot displaying differences in the transcriptome of the normal brain tissue (EV-Control) compared to the tumor tissue. **B.** Differential gene expression between *IDH^mut^*-AP (n=15) and *IDH^wt^*-AP (n=4) from RNA-sequencing of multi-region tumor tissue samples. Genes were subjected to unsupervised clustering, and the heatmaps shows DEGs (gene expression with greater than 2-fold change between *IDH^mut^*-AP and *IDH^wt^*-AP and q-value <0.01). **C.** Volcano-plot identifying significantly upregulated and downregulated (DESeq2) genes comparing *IDH^mut^*-AP vs. *IDH^wt^*-AP tumor samples. The highlighted genes are associated with biological programs (Figure S5B-C). **D.** Violin plots displaying Gene Set Variation Analysis scores for transcriptional signatures derived from IDH-A and IDH-O patients applied to the murine tumors. The signatures, derived from single-cell analysis, were defined by Venteicher et al., 2017. “Genetic” IDH-Oand IDH-A signatures relate to gene expression differences that can be attributed to genetic differences (genes residing in chromosome arms 1p or 19q, genes activated by CIC, genes repressed by CIC, and p53 target genes), whereas “non-genetic” signatures reflect differences in the TME of IDH-O and IDH-A tumors, as outlined in Venteicher et al. [66]. **E.** Heatmap representing unsupervised cluster analysis of 667 TCGA glioma samples driven by murine IDH-mutant expression signature. Ceccarelli et al.^14^ annotated these samples into *IDH^wt^* (LGr4) and *IDH^mut^* (LGr1-3) patient expression subgroups. New murine-driven clusters are labelled Cluster m1-3.

We next addressed the question whether the model also recapitulates the lineage specification programs characteristic of human *IDH^mut^* gliomas (66). To this end, we derived sample-specific scores reflecting enrichment for lineage-specific signatures (see Methods and **Table S5**). Consistent with the impaired glial differentiation reported in human *IDH^mut^* gliomas [27], *IDH^mut^*-AP tumors displayed significantly elevated astrocytic programs, whilst oligodendrocyte-like and neuronal-like programs were significantly reduced (**Figures 4D and S5F)**. In contrast, stemness-associated signatures were similarly elevated in *IDH^mut^*-AP and *IDH^w^*^t^-AP tumors compared to controls (**Figure S5F**), suggesting that “stemness” reflects the neoplastic state rather than an *IDH^mut^*-specific transcriptional program.

Finally, we determined whether transcriptional programs identified in the murine *IDH^mut^*-AP model were conserved in human glioma. Clustering TCGA lower-grade gliomas and GB samples using murine *IDH^mut^*-AP DEGs clearly segregated IDH-O (*IDH^mut^*-codel; m2 cluster) from IDH-A (*IDH^mut^*-noncodel, m3 cluster) tumors (**Figure 4E**). Notably, the most of triple-mutant (*IDH^mut^; ATRX^def^; p53^def^*) tumors mapped to the m3 cluster (95% CI: 82-91%) (**Figure S5G**). Together, these findings indicate that tumors arising in the *IDH^mut^*-AP model recapitulate the main transcriptional programs defining the corresponding human neoplasms.

### Multiregional profiling identifies *Neuro* and *TiME* tumor states in *IDH^mut^* glioma

Intratumor heterogeneity is a hallmark of human glioma that is often obscured by bulk transcriptomic profiling of whole tumors (18, 66, 67). To address this, we performed multi-region RNA-seq on 12 microdissected *IDH^mut^*-AP tumors, sampling between two and five GFP-positive regions from each tumor. Unsupervised analysis of regional transcriptomes using non-negative matrix factorization (NMF) identified two statistically significant transcriptional programs, confirmed with corresponding separation by PCA (**Figure 5A, S6A**). One program was enriched for neurodevelopmental and neuronal pathways, which we termed *Neuro*, whereas the second showed enrichment for pathways associated with the tumor-immune microenvironment, termed *TiME* (**Figures 5B, 5C and S6B**). Only four of the twelve tumors contained a single transcriptional program, whilst the remainder contained both *Neuro* and *TiME* regions (**Figure 5E, Tumors A–D**), indicating that tumors arising from the same initiating genetic alterations can contain distinct coexisting transcriptional phenotypes. Thus, *Neuro* and *TiME* define a previously unrecognized axis of intratumor heterogeneity in *IDH^mut^* glioma.

**Figure 5.**
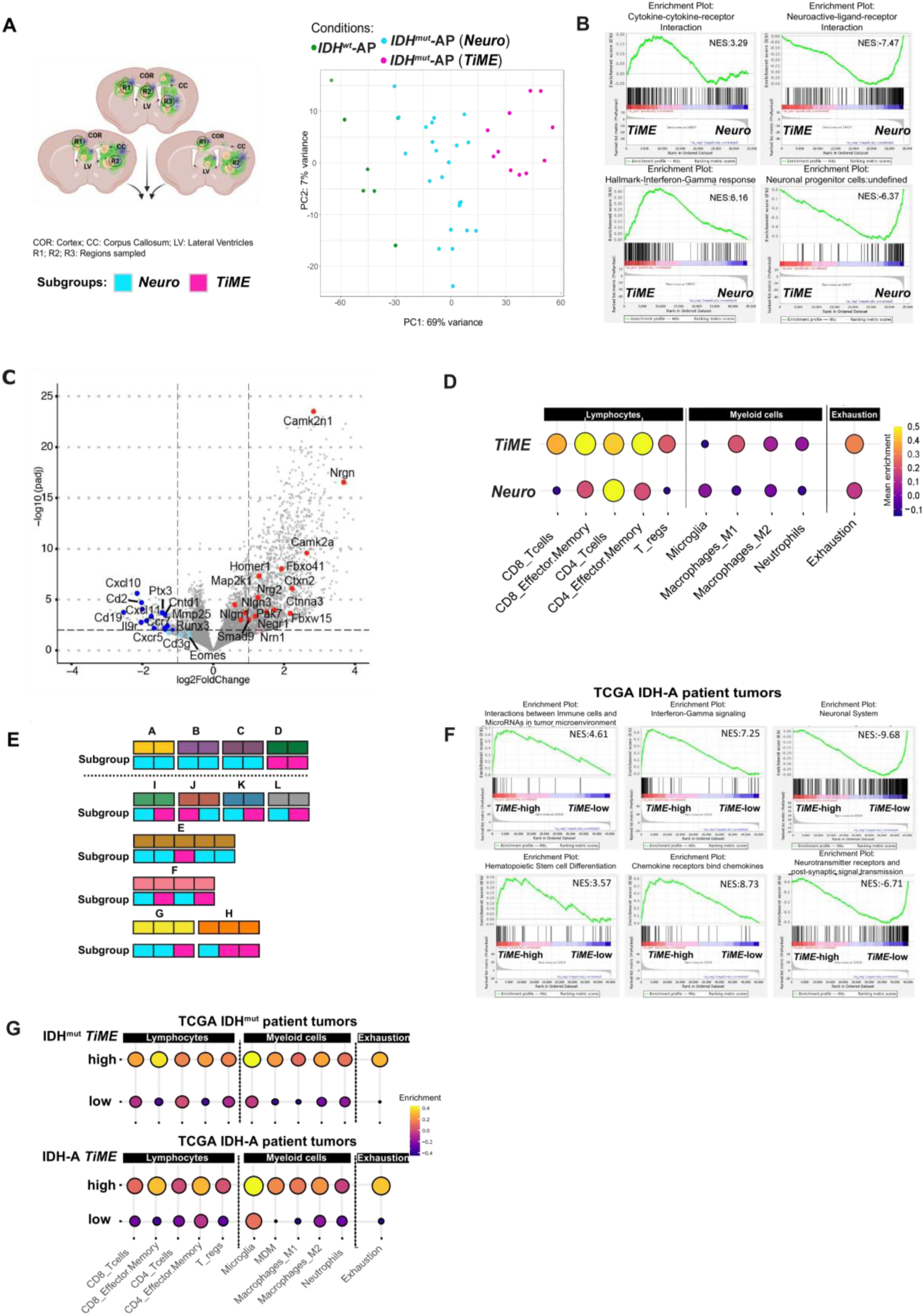
Multiregional profiling reveals distinct *Neuro* and *TiME* transcriptional programs in murine *IDH^mut^* astrocytomas. **A.** Segregation of *IDH^mut^*-AP samples into two distinct subgroups, *Neuro* and *TiME*. The PCA plot shows clustering of the RNA-seq data for tumor samples, including multi-region samples from *IDH^mut^*-AP tumors (Blue and pink; n=34 samples) and *IDH^wt^*-AP tumors (Green; n=7 samples). **B.** Gene set enrichment analysis (GSEA) plots comparing *TiME* and *Neuro* tumor samples for the indicated terms from the KEGG and REACTOME databases. **C.** Volcano plot displaying significantly upregulated and downregulated genes in the *Neuro* versus *TiME* tumor samples. **D.** Immune infiltration and activity in the murine *Neuro* and *TiME* sample subgroups. For each subgroup, the bubble plot displays the mean enrichment scores, calculated using Gene Set Variation Analysis, for lymphocytes, myeloid cells and exhaustion. Values greater than 0 denote relative enrichment, and those less than 0 donate depletion. The size and color of the circles reflect the relative enrichment/depletion. **E.** Left, schematic overview of multi-region sampling of *IDH^mut^*-AP tumors. Right, classification of the tumor regions sampled. Each tumor is lettered (A-L), and the boxes below represent the regional samples and their subgroup classification according to enrichment of Neuro or TiME transcriptional programs. **F.** GSEA plots from *TiME^high^* and *TiME^low^* samples associated with the indicated terms. The analysis used the TCGA IDH-A patient tumor cohort. **G.** Immune infiltration and activity differences between the *TiME^high^* and *TiME^low^* tumor subgroups of *IDH^mut^* glioma and IDH-A patients in TCGA. The mean enrichment of lymphocytes, myeloid cells and exhaustion is displayed for each subgroup. Values greater than 0 denote relative enrichment, and those less than 0 donate depletion. The size and color of the circles reflect the relative enrichment/depletion.

We next asked whether these transcriptional phenotypes were associated with distinct TMEs. We estimated the relative enrichment of immune-cell signatures in multi-region bulk RNA-seq using single-cell-derived gene sets and Gene Set Variation Analysis (66, 68, 69). These analyses predicted *TiME* regions to be enriched in lymphoid populations, particularly CD4^+^ and CD8^+^ T cells displaying effector-memory programs, together with regulatory T cells (T regs) and exhausted CD8^+^ T cells (**Figures 5D, S6C and Table S6**). By contrast, *TiME* and *Neuro* regions displayed no significant differences in the myeloid compartment, including microglia and macrophages (Wilcoxon rank-sum test p>0.05, **Figure 5D**). To further characterize the immune phenotype, we performed immunophenotyped transplanted *IDH^mut^*-AP(-T) tumors. Approximately 40% of CD4⁺ and CD8⁺ T cells co-expressed the exhaustion markers PD1 and Tim3 (**Figures S6D-G**), demonstrating an exhausted T-cell TME that is maintained following serial transplantation.

To determine whether the *TiME* program identified in the murine IDH-A model was conserved in human gliomas, we assessed the murine *TiME* signature in RNA-seq datasets of human IDH-A and IDH-O from TCGA (2) and the German Glioma Network (GGN) (8). We assigned tumor *TiME* scores based on the geometric mean expression of *TiME* genes (see Methods) and dichotomized them into *TiME^high^* and *TiME^low^* groups (**Figures S7A, S7B and Table S9**). Consistent with the murine model, *TiME^high^* gliomas exhibited elevated cytokine and chemokine expression together with immune exhaustion and myeloid enrichment (**Figures 5F, S7C–F**). Notably, *TiME^high^* human tumors also showed significant enrichment of exhausted CD4^+^ and CD8^+^ T cells (**Figure 5G**). Together, these findings establish that the *TiME* program and its associated immune features are conserved in human *IDH^mut^* glioma.

### *Neuro* and *TiME* tumor states are spatially segregated and not uniquely defined by genotype

We next asked whether the distinct biological properties of *Neuro* and *TiME* are reflected in their spatial organization within individual tumors. Because multi-regional RNA-seq does not preserve local tissue context (66, 67, 70, 71), we performed Visium spatial transcriptomic analysis on two tumors (B, G) (**Figure S8A**). Tumor-containing Visium spots were identified based on *Mki67* expression or CNAs inferred by inferCNVpy (Figure **S8B**) and all captured spots were scored according to the *Neuro* and *TiME* signatures (**Figure 6A**) (see Methods). Strikingly, across multiple tumor slices, *Neuro* and *TiME* phenotypes occupied broadly distinct spatial domains, with *TiME* being more abundant than *Neuro* at the leading edge and margin of the tumor (**Figure 6B, Figure S8C**). This fine-scale organization was not captured by multiregional sampling; notably, spatial profiling identified *TiME* regions in tumor B, which had been classified exclusively as *Neuro* in the multiregion samples. This difference likely reflects differences in spatial resolution and the regions sampled, rather than a discrepancy between the two approaches. Thus, spatial profiling revealed that *Neuro* and *TiME* occupy distinct domains within individual *IDH^mut^* astrocytomas.

**Figure 6.**
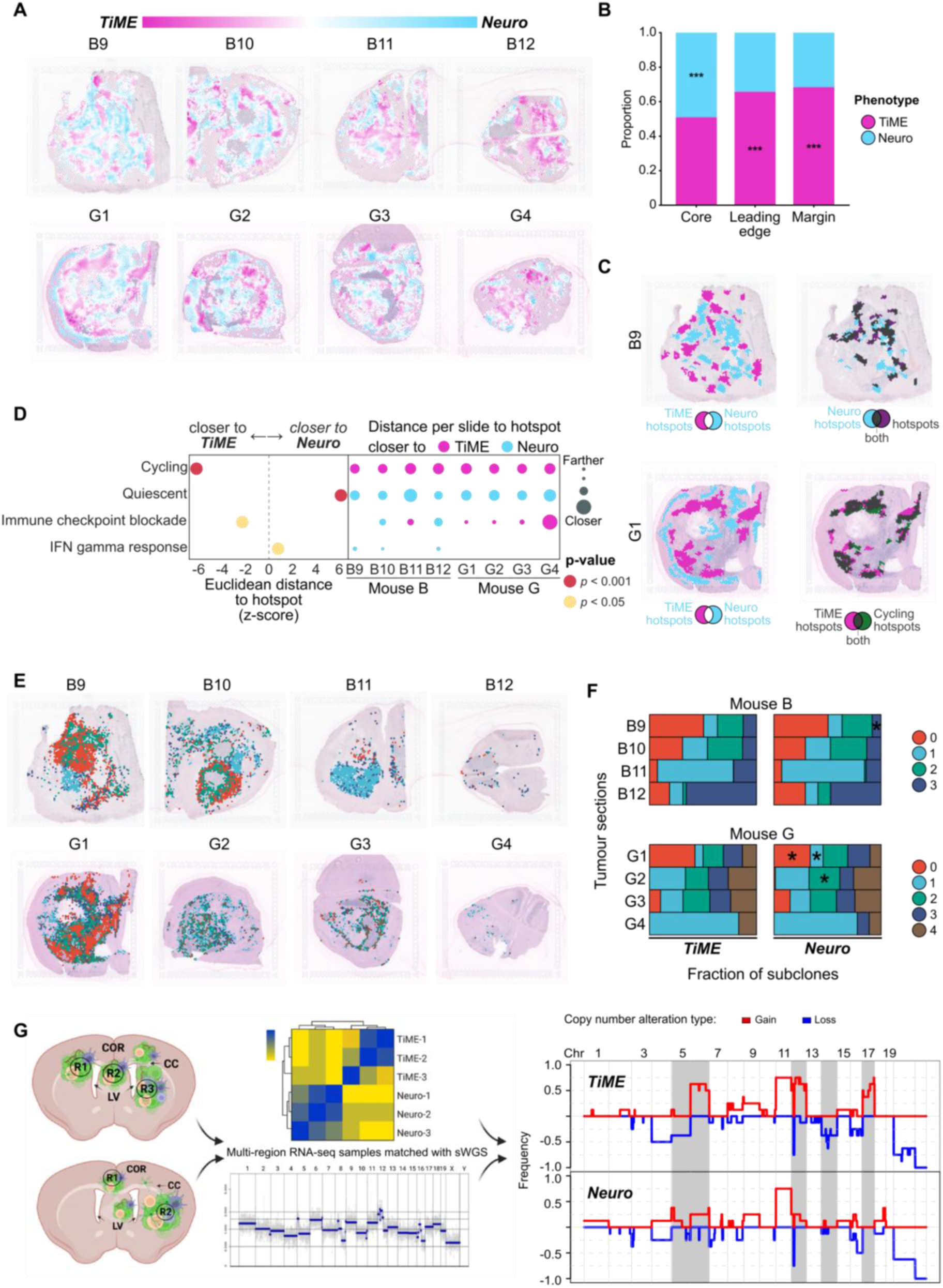
*Neuro* and *TiME* tumor states occupy distinct spatial territories with divergent proliferative and immune features. **A.** Spatial transcriptomic (10X Visium) analysis on four coronal sections from *IDH^mut^*-AP murine tumor B (B9: posterior -B12: anterior) and *IDH^mut^*-AP murine tumor G (G1: posterior – G4: anterior), showing H&E-stained images with overlaid *TiME/Neuro* scores for each tumor spot. The spots identified as *Neuro* (blue) and *TiME* (magenta) were defined based on dominance of EnrichMap-derived signature scores. **B.** Significant differences in the *TiME*/*Neuro* spot abundance within the core, margin and leading-edge regions of the eight profiled tumor slices. *TiME* /*Neuro* spot abundance is compared within each region to the rest using Fisher’s exact tests. ***p<0.001. **C.** Tumor hotspots identified by SpottedPy in tumor slides B9 and G1, contrasting: *TiME* versus *Neuro* hotspots, *TiME* versus cycling hotspots, and Neuro versus quiescence hotspots. Regions with overlapping hotspot signals between both categories are shown in dark grey. **D.** Left: Distances between *TiME*/*Neuro* hotspots and areas presenting key cancer hallmarks, including cycling or quiescent behaviour, immune checkpoint blockade or IFN gamma response (rows). The proximity to these hallmark areas is calculated by SpottedPy based on the shortest path between the *Time/Neuro* hotspot and the respective hallmark area. The z-score-transformed median Euclidean distance, measured in spots (where each spot is 55 µm), between the depicted regions across all slides is shown on the x-axis (a higher z-score indicates greater proximity to the respective hotspot). The color of the circle denotes whether the hallmark is significantly closer to the *TiME* or *Neuro* hotspots. The color of the circle denotes the statistical significance for the hallmark being significantly closer to either the *TiME* or the *Neuro* hotspots. Right: Distances from *TiME*/*Neuro* hotspots to each hallmark region (rows) are shown per tumor slice (columns), revealing consistent spatial associations across independent sections. Magenta depicts hallmarks that are significantly closer to *TiME* hotspots and blue represents hallmarks that are significantly closer to *Neuro* hotspots (Student’s t-test p<0.05), adjusted for multiple testing using the Bonferroni correction. The spot size denotes the proximity to hotspot (the bigger the closer). Only significant associations are shown. **E.** Subclonal composition of spatially profiled murine tumors B and G (four sections each) inferred using inferCNVpy. The different colors denote different subclones, as annotated in F. Subclone assignments are unique to each tumor, and there is no correspondence between subclone colors shown for tumurs B and G. Tissue slices from the same tumor were aggregated to summarise the overall subclonal composition. Not all subclones were consistently detected across individual slices due to spatial heterogeneity and sampling. Tumor spots not assigned to a subclone were not found to present CNAs by inferCNVpy. **F.** Relative abundance of subclones across tumor slices, grouped by *TiME* and *Neuro* categories. Sections from tumors B and G are shown on the Y-axis and the fractions of the spots represented by each subclone are on the X-axis. Subclones from different tumors are shown in distinct colors. There is no correspondence between subclone colors from tumors B and G. Asterisks denote significant enrichment/depletion of a subclone in *TiME* versus *Neuro*. **G.** (Left) Schematic of how the RNA seq-defined multi-region samples were matched with the sWGS samples from individual *IDH^mut^*-AP mouse tumors. (Right) Frequency plot of recurrent CNAs from sequencing of *TiME* (n = 8) and *Neuro* (n = 14) tumor tissue at glioma endpoint. The chromosomes highlighted in grey denote significant regions recurrently altered in *TiME* samples. Top row: summary plot of all *TiME* samples. Bottom row: summary plot of all *Neuro* samples. Red denotes copy number gains; blue denotes copy number losses.

To determine whether these spatial domains were associated with distinct biological features, we applied SpottedPy (72) to characterize proliferative and immune features of *Neuro*- or *TiME*-enriched hotspots (see Methods, **Figure 6C**, Table **S7**). *TiME* regions coincided with areas of active proliferation and showed higher activity of key cell cycle regulators such as *Cdk4*, *Foxm1* and *Ube2s*, whereas *Neuro* areas were associated with quiescence or lower proliferative activity (**Figures 6C-D, S8D-F**). *Neuro* and *TiME* regions were also associated with distinct immune features, with *Neuro* regions showing occasional IFN-γ response signatures while *TiME* hotspots were enriched for immune checkpoint signaling, consistent with a more immunoregulatory and potentially immunosuppressive TME **(Figure 6D**, **S8D**). Thus, the spatial organization of *Neuro* and *TiME* is associated with distinct proliferative and microenvironmental features.

Because *Neuro* and *TiME* frequently coexist within the same gliomas despite their distinct biological properties, we next asked whether these phenotypes reflect underlying genetic heterogeneity. Reconstruction of the subclonal architecture of tumors B and G based on CNAs inferred using inferCNVpy revealed that no inferred subclone was uniquely associated with either the *Neuro* or *TiME* compartment, although individual subclones were occasionally enriched in one phenotype (**Figure 6E-F**, **Table S8**). Thus, at the resolution afforded by spatial expression-based CNA inference, *Neuro* and *TiME* do not segregate into distinct clonal populations. Together with evidence that most *IDH^mut^*-AP tumors contain a dominant Trp53-edited clone (**Figures S2B-D**), these observations suggest that *Neuro* and *TiME* phenotypes need not be specified by distinct genetic clones.

However, independent sWGS of 16 multi-region samples from six tumors identified recurrent *TiME*-associated CNAs, including deletions on chromosomes 5 and 14, and gains on chromosomes 6, 12 and 17 (**Figures 6G and S9**). Thus, although *Neuro* and *TiME* are not uniquely defined by distinct genetic clones, genomic diversification can accompany these phenotypic differences in tumor state. The recurrent association of specific CNAs with *TiME* further raises the possibility that genetic alterations may favor or stabilize this state without uniquely determining it. Together, these results suggest that *Neuro* and *TiME* represent transcriptional phenotypes that can occur within shared genetic backgrounds. Their association with distinct proliferative and microenvironmental features supports their interpretation as alternative tumor states rather than distinct genetic lineages.

### *Neuro* and *TiME* tumor states stratify outcome within molecularly defined *IDH^mut^* gliomas

Having identified *Neuro* and *TiME* states in the murine model and their counterparts in human disease, we asked whether these signatures were associated with outcome within the two major molecular subtypes of human *IDH^mut^* glioma. We performed survival analyses in an integrated cohort of 690 primary *IDH^mut^* gliomas with RNA-seq and curated clinical data from TCGA (2), CGGA (73) and GLASS (7). Using harmonized and batch-corrected signature assignments across the three datasets, we examined overall survival stratified by genetic subtype (**Figure 7A and 7B**). Among patients with *IDH^mut^*-noncodel (corresponding to IDH-A), those classified as *Neuro^high^* had significantly better overall survival than those classified as *Neuro^low^* (P=0.03) (**Figure 7B**). Estimated 12-year overall survival was 35% for patients with *Neuro^high^ IDH^mut^*-noncodel, compared to only 10% for those with *Neuro^low^ IDH^mut^*-noncodel. Among patients with *IDH^mut^*-codel (corresponding to IDH-O), however, the *Neuro* signature had no appreciable impact on survival (P=0.5) (**Figure 7A)**. Conversely, *TiME^high^* was significantly associated with poorer survival of patients with *IDH^mut^*-codel (log-rank test, P=0.031), whereas only a trend was observed in patients with *IDH^mut^*-noncodel (P=0.055) **(Figure 7C and 7D**). Together, these analyses indicate that *Neuro* and *TiME* capture distinct and complementary dimensions of clinically relevant heterogeneity, with *Neuro* stratifying outcome in *IDH^mut^*-noncodel and *TiME* identifying a poor-prognosis subset of *IDH^mut^*-codel, Thus, notably, despite both programs having been identified in a mouse model of IDH-A which corresponds to *IDH^mut^*-noncodel, *Neuro* and *TiME* stratify patients with either subtype of *IDH^mut^* glioma, yet intriguingly, in ways that are distinct from one another.

**Figure 7.**
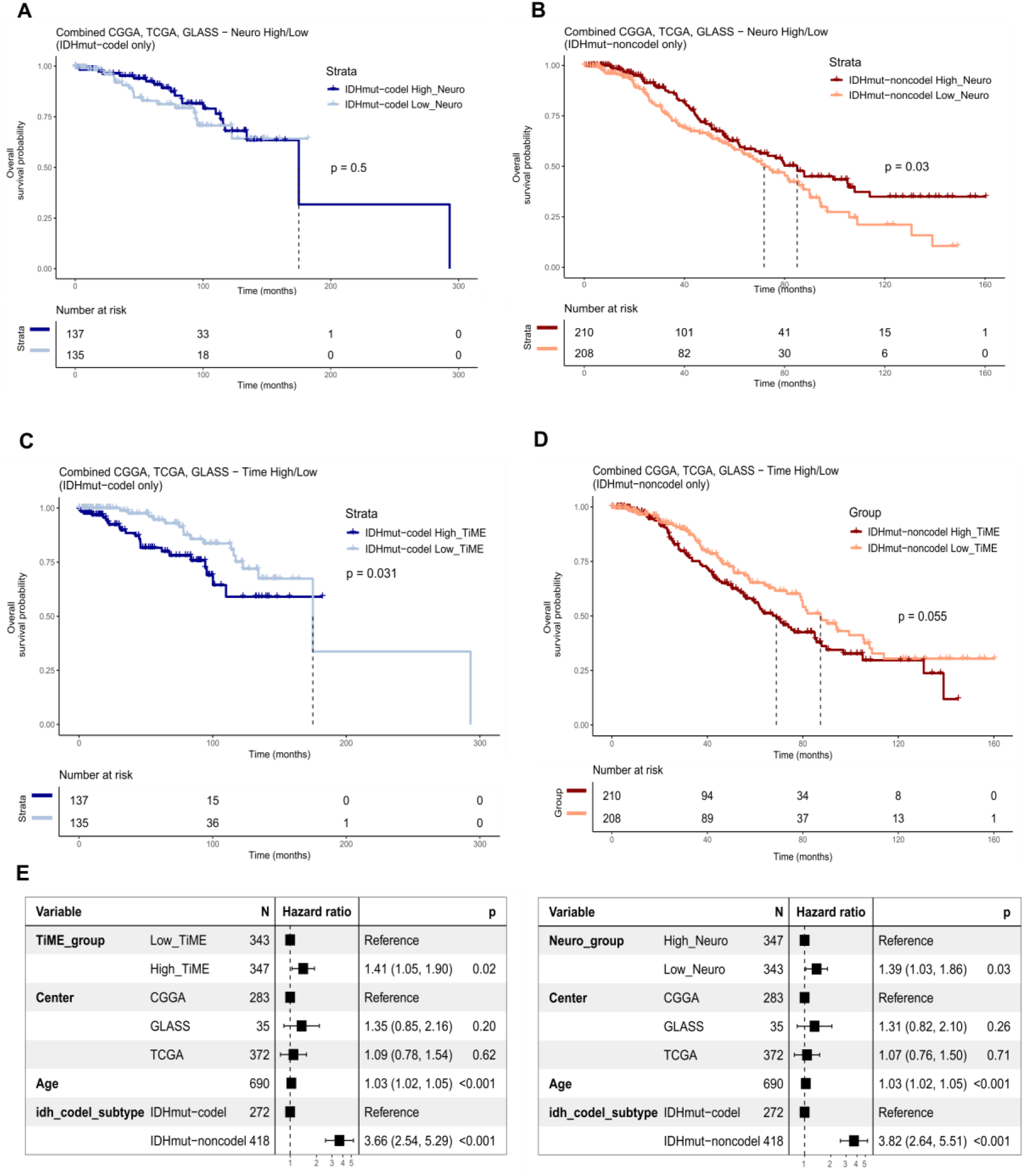
Murine IDH-A-model-derived *Neuro* and *TiME* signatures stratify survival outcomes for patients with IDH-A and IDH-O. **A.** Kaplan–Meier survival curves applying the murine *Neuro* signature to the combined CGGA, TCGA and GLASS cohort of *IDH^mut^*-codel (corresponding to IDH-O), gliomas, displaying overall survival differences between *Neuro^low^* (light blue) and *Neuro^high^* (dark blue) patients. High and low scores were defined with respect to the median expression of the *Neuro* signature in each patient sample. **B.** Kaplan–Meier survival curves applying the murine *Neuro* signature to the combined CGGA, TCGA and GLASS cohort of *IDH^mut^*-noncodel gliomas (corresponding to IDH-A), displaying overall survival differences between *Neuro^low^* (light orange) and *Neuro^high^* (dark red) patients. High and low scores were defined with respect to the median expression of the *Neuro* signature in each patient sample. **C.** Kaplan–Meier survival curves applying the murine *TiME* signature to the combined CGGA, TCGA and GLASS cohort of IDHmut-codel gliomas, displaying overall survival differences between *TiME^low^* (light blue) and *TiME^high^* (dark blue) patients. High and low scores were defined with respect to the median expression of the *TiME* signature in each patient sample. **D.** Kaplan–Meier survival curves applying the murine *TiME* signature to the combined CGGA, TCGA and GLASS cohort of *IDH^mut^*-noncodel gliomas, displaying overall survival differences between *TiME^low^* (light orange) and *TiME^high^* (dark red) patients. High and low scores were defined based on the median expression of the *TiME* signature in each patient sample. **E.** Multivariable Cox proportional hazards regression analyses were performed across the integrated IDHmut glioma cohort adjusting for cohort origin, age and IDH subtype status. Forest plots display hazard ratios and 95% confidence intervals for *TiME* and *Neuro* signature associations with overall survival.

To account for potential confounders and batch effects introduced by combining three independent datasets, we next performed multivariable Cox regression analyses, adjusting for age, *IDH^mut^* glioma type and center/batch (**Figure 7E**). In these models, high *TiME* scores remained independently associated with shorter overall survival (P=0.02), and low *Neuro* scores likewise remained independently associated with poorer outcome (P=0.03). These results indicate that *Neuro* and *TiME* capture biologically and clinically meaningful heterogeneity beyond the established molecular classification of *IDH^mut^* gliomas. Thus, *Neuro* and *TiME* capture prognostic information not represented by established molecular subtype or clinical covariates.

Together, these findings establish that tumor states first identified in the somatic IDH-A mouse model are conserved in the corresponding human disease, yet capture clinically relevant heterogeneity within both subtypes of human *IDH^mut^* glioma, i.e., astrocytoma and oligodendroglioma. Hence, more broadly, they identify tumor state as a dimension of *IDH^mut^* glioma biology that complements genotype and carries independent information about patient outcome.

## Discussion

Diffuse *IDH^mut^* astrocytomas remain incurable despite substantial advances in their molecular characterization, owing in part to the lack of experimentally tractable models that faithfully reproduce human disease (2, 24, 74, 75). Here, we address this limitation by establishing a somatic, autochthonous mouse model that recapitulates key histopathological, genomic, epigenetic, and transcriptional features of human *IDH^mut^* astrocytoma while preserving the native tissue and immune environment. Importantly, the model served not simply as a surrogate for human disease, but as a discovery platform: hence, multiregional and spatial analyses of these tumors identified two previously unrecognized tumor states, *Neuro* and *TiME.* Notably, these two tumor states coexist within individual mouse tumors, occupy distinct spatial domains, and are associated with different proliferative and microenvironmental features. Related transcriptional programs are conserved in human *IDH^mut^* gliomas and carry clinically relevant information, illustrating how faithful experimental models can reveal biological features of human disease that may be difficult to resolve from patient cohorts alone.

The model itself represents an important advance for studying *IDH^mut^* glioma. Although somatic engineering approaches have been successfully applied to a range of carcinomas and other brain tumor types (41-43, 45, 76-79), comparable systems for *IDH^mut^* glioma have remained limited. Our somatic approach enables defined combinations of genetic alterations to be rapidly introduced and modified without generating and intercrossing multiple germline strains. The resulting gliomas arise autochthonously in immunocompetent animals and acquire recurrent genomic alterations observed in human IDH-A while reproducing defining epigenetic and transcriptional features of the disease. Moreover, the ability to derive transplantable tumors provides a complementary system for rapid mechanistic studies and preclinical testing, while the genetic flexibility of the somatic model should enable systematic interrogation of how specific genetic alterations and environmental perturbations influence tumor initiation, progression, and evolution. Together, the autochthonous and transplantable systems provide a versatile platform for dissecting the biology and therapeutic vulnerabilities of a clinically important but historically difficult-to-model disease.

The identification of *Neuro* and *TiME* reveals an additional dimension of intratumoral heterogeneity in *IDH^mut^* glioma. What establishes and maintains the *Neuro* and *TiME* tumor states, however, remains unresolved. Their incomplete correspondence with inferred genotype raises the possibility that these states reflect phenotypic plasticity, although our data do not establish that individual cells interconvert between these states. Nor do they establish the directionality between malignant-cell state and the associated ecosystem. Local signals could influence tumor-cell phenotype, tumor cells could remodel their environment, or reciprocal interactions could reinforce both. Similarly, genetic alterations acquired during progression could promote or stabilize particular states without being required for their establishment (80). The experimental tractability of the model now provides a means to distinguish between these possibilities.

The conservation of *Neuro* and *TiME* in human gliomas demonstrates that the biology uncovered in the mouse model extends to human disease. *Neuro* preferentially stratified outcome in *IDH^mut^* astrocytoma, whereas *TiME* identified a poor-prognosis subset of *IDH^mut^* oligodendroglioma, with both retaining independent associations with outcome after adjustment for established clinical and molecular variables. Thus, the distinction between *Neuro* and *TiME* tumor states captures information not fully represented by current molecular classification and may, therefore, help explain differences in the behavior of otherwise genetically related tumors. Whether these states also confer distinct therapeutic vulnerabilities remains unknown, but their divergent proliferative and microenvironmental features provide a rationale for testing whether therapeutic response is state-dependent. In particular, the immune features associated with *TiME* suggests the possibility that the biological context for immune-directed therapy differs among *IDH^mut^* gliomas.

Several limitations define the scope of these conclusions. Our spatial analyses identify reproducible *Neuro* and *TiME* regions and their associated tissue ecosystems, but their resolution does not allow these states to be assigned unambiguously to individual malignant cells or genetic lineages, nor do they establish the temporal sequence through which these states emerge or the directionality of interactions between malignant cells and their associated ecosystems. Accordingly, the current data cannot distinguish whether *Neuro* and *TiME* reflect reversible phenotypic states, genetically distinct subpopulations, or a combination of both. Future single-cell, lineage resolved, and functional studies should clarify how genetic evolution, tumor state, and the local environment interact during disease progression.

Despite these unresolved questions, the present study establishes a faithful and experimentally tractable model of *IDH^mut^* astrocytoma and illustrates its value as a platform for biological discovery. By revealing conserved tumor states whose organization is related to, but not dictated by, genetic evolution, the study supports a framework in which genotype, tumor state, and local tissue environment jointly shape *IDH^mut^* glioma biology. More broadly, these findings highlight how somatic cancer models can move beyond reproducing human pathology to reveal unanticipated biology that may expose state-dependent vulnerabilities and inform rational therapeutic strategies.

## Acknowledgments

We thank the members of the Walczak, Salomoni, Parrinello and Lowe laboratories for helpful discussions, Janet Novak for paper editing, Ulrich Herrlinger (University Hospital Bonn) and Thomas Wälchli (UCL Cancer Institute) for discussing and commenting on the manuscript. In addition, we thank the members of the Histology, Microscopy and Genomics Core Facilities at the UCL Cancer Institute for their support. This study was supported through funds provided by Cancer Research UK (Programme Grant A27323), the Wellcome Trust (Investigator Award 214342/Z/18/Z), the Alexander von Humboldt Foundation (Professorship Award) and the Medical Research Council (Grant MR/S00811X/1) awarded to H.W., a UKRI Future Leaders Fellowship (MR/T042184/1, MR/Y034031/1) awarded to M.S. and C.C., a Wellcome Seed Award (215296/Z/19/Z) awarded to M.S. and G.M.T., a BBSRC equipment grant (BB/R01356X/1) and a Wellcome Institutional Strategic Support Fund (204841/Z/16/Z) awarded to M.S., funds from the DZNE, the ERC (Consolidator Award H3.3Cancer, No. 616744) and the Wilhelm Sander Stiftung awarded to P.S. and an MSKCC Support grant (P30 CA008748), support from the Marie Josée and Henry Kravis Cancer Ecosystems Project, and R01CA233944 awarded to S.W.L. S.W.L. is the Geoffrey Beene Chair of Cancer Biology and a Howard Hughes Medical Institute Investigator. G.M.T. was supported by a Wellcome Seed Award in Science (215296/Z/19/Z). We thank the Helmholtz-Gemeinschaft Aging and Metabolic Programming (AMPro) Consortium (to P.S.) and the Ministry of Culture and Science of the State of Northrhine Westphalia, Germany (CANcer TARgeting, CANTAR program as part of “Netzwerke 2021” to H.W. and P.S.) and the German Cancer Aid-funded THUNDER program (P.S.). P.S. is a member of the Bonn Centre of Neuroscience. P.L. is member of the Bonn International Graduate Program. We would like to thank present and former members of the Salomoni lab, particularly Manav Pathania, Deli A, Nicola Maestro and the DZNE Animal Research Facility and the Light Microscope Facility. P.S. held an Honorary Professorship at University College London until 2025. TSJ is grateful for funding from the Brain Tumour Charity (including the EVEREST Centre (GN-000707). Olivia Hodson Cancer Fund, Cancer Research UK, Great Ormond Street Children’s Charity, CCLG, Action Medical Research and the National Institute for Health and Care Research. All research at Great Ormond Street Hospital NHS Foundation Trust and UCL Great Ormond Street Institute of Child Health is made possible by the NIHR Great Ormond Street Hospital Biomedical Research Centre. The views expressed are those of the author(s) and not necessarily those of the NHS, the NIHR or the Department of Health. M.C. is funded by the Oli Hilsdon Foundation through The Brain Tumour Charity, grant number (GN-000595). G.B. is funded by the Cancer Research UK City of London Centre Single Cell Genomics Facility and UCL Cancer Institute Bioinformatics Hub is supported by the CRUK City of London Centre Award [CTRQQR-2021\100004].

This article is subject to HHMI’s Immediate Access to Research policy, which requires that this article be made publicly available as initial and revised preprints deposited on a designated preprint server under a CC BY 4.0 license.

## Author contributions

Conceptualization – A.S., P.S., M.S., S.W.L., H.W.; Methodology & Investigation – A.S., M.S., Y-J.H., T.B., G.M.T., C.C., A.B., A.M., E.F., A.E., M.W., M.C., G.B., J.K., Q.S., Y,S., F.G.C., C.T., S.T., S.A.Q., T.S.J., N.J., E.K., S.P., P.L.; Writing – Original Draft, Review & Editing – A.S., A.B., P.S., M.S., S.W.L., H.W.; Funding Acquisition – P.S., M.S., S.W.L., H.W.; Resources -P.S., M.S., S.W.L., H.W.; Supervision -P.S., M.S., S.W.L., H.W.

## Declaration of generative AI and AI-assisted technologies

No generative AI and AI-assisted technologies were used in the writing process.

## Resource availability

### Lead contact

Further information and requests for resources and reagents should be directed to, and will be fulfilled by, the lead contact, Henning Walczak.

### Materials availability

All unique/stable reagents generated in this study are available from the lead contact upon completion of a material transfer agreement.

### Data and code availability

The code developed for methylation and spatial analyses is deposited at GitHub under https://github.com/secrierlab/IDH_mutant_glioma_subtypes. The murine bulk and multi-regional RNA-seq data have been deposited in NCBI’s Gene Expression Omnibus (GEO) under accession GSE317648, and the murine spatial RNA-seq data under accession GSE347739. Any additional information required to reanalyze the data reported in this paper is available from the lead contact upon request.

## Methods

### Mice and *in-vivo* procedures

All animal procedures and protocols were followed according to the institutional, Animal Welfare and Ethical Review Body (AWERB) and UK Home Office guidelines (Project license: 70/8240, PP5770663, PP3889251 and PP6471236). Female and male C57BL/6J mice pups were used for *in vivo* postnatal electroporation. Female NOD SCID and C57BL/6J mice were used for the transplantation experiments. Mice were monitored daily for neurological symptoms of brain tumors: weight loss, motor function impairment, lethargy; and euthanized immediately when recommended by veterinary and biological services staff members or achieved experimental endpoint.

### *In-vivo* electroporation

Pregnant females were closely monitored and around postnatal day 1 or day 2, electroporation was carried out. Plasmid mix was injected into the ventricle of isoflurane-immobilized pups using an Eppendorf Femtojet microinjector (Eppendorf, 5247000030), followed by electroporation (5 square pulses, 50 msec/pulse at 100V, with 850 msec intervals). PiggyBac vectors mixed at 0.5-0.7ug/ml, a molar ratio of 1:1 was diluted in saline (0.9% NaCl) containing 0.1% fast green (Sigma, F7258). After injection, the pups were immediately returned to the mother and closely observed.

### Stereotactic intracranial transplantations

For the orthotopic experiments, GFP+ tumor regions were micro-dissected from primary tumors and dissociated into single cell suspension. Stereotaxic injection of 1×10^5^ cells were performed on 8- to 10-weeks-old *NOD SCID* and *C57BL/6J* mice females. Mice were anesthetized with isoflurane and mounted in the frame under a heat mat with the eyes covered with lubricant to prevent desiccation. Cells were injected into the brain at co-ordinates: 0 mm anterior, 2.25 mm lateral to bregma and 3.4 mm ventral. The incision was sutured-up and the mice were given wet mash and rimadyl in the water for two days following the operation.

Mice were monitored for distress, weight loss, neurological symptoms, any significant discomfort and euthanized immediately when recommended by veterinary and biological services staff members or achieved experimental endpoint. Survival was analyzed using the Kaplan–Meier method and significance calculated using the log rank Mantel–Cox test with GraphPad Prism.

### Construction of plasmids

Plasmid constructs were generated using Qiagen Kits (Cat. # 1054578), Gibson assembly and T4 DNA Ligase (NEB, M0202S), following the manufacturer’s instructions. Plasmids were transformed in Stbl3 bacteria strain (Thermo Fisher, C737303). Plasmids were designed and verified using Snapgene software.

The PiggyBac vector system was used to transduce NSC/NPCs as described previously (44). CAG-PBase, PB-CAG-GFP and Atrx shRNA vectors were a kind gift from Prof. Paolo Salomoni. PB-CAG-IDH1WT-2A-GFP and PB-CAG-IDH1R132H-2A-GFP were generated by linearizing PB-CAG-GFP using EcoRI/NotI and using HIFI Gibson assembly (NEB, E5520) to insert human cDNA encoding above mentioned IDH1 gene followed by a P2A self-cleaving linker and the EGFP sequence. The stop codon was removed following the cDNA to allow for polycistronic mRNA translation. A control (ctrl) shRNA vector was constructed using a scrambled shRNA sequence (5’-CCAACTCTTGTTTCAGCCG-3’) lacking homology to any known mouse and human genes as described previously. CRISPR/Cas9 pX330 vectors containing negative control (5’-GCGACCAATACGCGAACGTC-3’) or Tp53-targeting gRNA (5’-ACAGCCATCACCTCACTGCA-3’) sequences (44).

### Brain tissue isolation and processing

#### Micro-dissection, isolation and generation of ex-vivo cell lines

Animals were euthanized by terminal anesthesia and/or cervical dislocation and were rapidly dissected in ice-cold dissociation Hibernate (Life Technologies) medium with 100 U/mL penicillin, 100 mg/mL streptomycin, 5 mg/ml plasmocin and 100 mg/ml primocin. GFP+ regions were micro-dissected under a Leica epifluorescence stereomicroscope and enzymatically digested into a single-cell suspension using the Papain Dissociation System (Worthington Biochemicals). Following multiple centrifugation steps to remove debris, GFP+ cells were sorted using a FACSAria III or LSRFortessa X-20 (BD Biosciences). Sorted cells were plated into NeuroCult NSC proliferation media (STEMCELL Technologies) containing 10 ng/ml of both epidermal growth factor (hEGF, Peprotech Cat# 100-15-500ug) and basic fibroblast growth factor (hFGF, Peprotech Cat# 100-26-100ug) in laminin-coated culture vessels (Sigma) to generate ex vivo cell lines. The cells were maintained using NeuroCult™ Basal Medium (Mouse & Rat, Cat #05700, StemCell Technologies) together with NeuroCult™ Supplement (Cat #05701; StemCell Technologies), 100 UI/mL penicillin, 100 μg/mL streptomycin (Cat#15140-122, Gibco).

In the case of the flow cytometry staining experiment, brain tissue was enzymatically digested using a mix of 0.35ug/mL Liberase TL (Roche, Cat#5401020001) and 0.23ug/mL DNAse (Cat #101041590001, Sigma) in RPMI. The cells were filtered and resuspended in PBS and prepared for flow cytometry staining.

#### Tissue preparation and immunostaining

Mice were harvested at different timepoints under terminal anesthesia and transcardially perfused with ice-cold PBS followed by ice-cold 4% paraformaldehyde (PFA) in PBS (Thermo. Cat# 28908). Brains were dissected and post-fixed overnight in 4% PFA. Vibratome sections (50µm) were prepared using Leica VT1200S and stored in cryo-preservative (glycerol: ethylene glycol: PBS 1:1:2) prior to staining.

### Immunofluorescence (IF) staining

For staining, free-*floating* or slide-mounted sections were incubated in a blocking solution (10% goat or donkey serum, 3% BSA, 0.3% Triton-X100 in PBS) for 1 hr at room temperature (RT) and then were permeabilized overnight (1% Triton-X100, 10% serum in PBS) at 4°C, incubated in primary antibody overnight at 4°C. Sections were washed in PBS-Tween (0.05%) before addition of Alexa Fluor- or DyLight-conjugated secondary antibodies in blocking solution for 2 hr at RT. Following the washes, sections were stained with DAPI and mounted with mounting solution (Prolong gold antifade mountant, Thermo Fisher, P36934). Images were acquired on the Zeiss confocal LSM-880 and SD-900 microscopes.

### Immunohistochemical (IHC) staining

Using previously published protocol for standard IHC staining, slides were deparaffinized in Histoclear (2x), and hydrated in 100%, 95%, 70%, and 50% alcohol respectively for 3 minutes each. The endogenous peroxidase activity was blocked with 3% H2O2 solution in methanol for 10 minutes at RT (2x). Followed-by antigen retrieval with 10 mM citrate buffer, pH 6.0 for 15 minutes. The slides were rinsed in PBS for 5 minutes each (2x). Blocking buffer (10% Donkey serum in PBS) was added onto the slides and incubate in a humidified chamber for 1 hour at RT. Slides were incubated with appropriately diluted primary antibody in a humidified chamber for 1-2 hour at RT. Followed by washes in PBS (2x) and incubation with biotinylated secondary antibody for 30 minutes at RT. After repeated washes, the DAB substrate solution (freshly made) was used to reveal the staining under the microscope. Slides were counter-stained in Hematoxylin for 1-2 minutes, rinsed in running tap water and dehydrated before mounting (Permount). The mounted slides can be stored at RT. For histopathology assessment, brains were post-fixed in formalin overnight before tissue processing and paraffin embedding. 5µm sections were cut and stained with hematoxylin and eosin using standard methods.

### Flow cytometry staining and analysis

Isolated mice brain cells from micro-dissected GFP+ tumor regions were incubated for 10 minutes at 4°C with a blocking mixture of mouse, rat and calf serum containing anti-CD16/32 blocking antibodies (Clone 2.4G2, BioXcell, Cat# BE0307). Followed by fixation/permeabilization buffer (BD CytoFix/Cytoperm; Cat# 554714 or Foxp3 Transcription Factor Staining Buffer set; Cat#00-5523-00) and staining with directly conjugated antibodies listed in **Supplementary Table**. The stained sample acquisition was performed on a FACSymphony cytometer (BD Bioscience), and the collected data was analyzed using FlowJo v.10.8.1 software (TreeStar). The FCS files were then clustered using Cytofkit and FlowSom, restricted to 20 clusters. Multiple cell-stained clusters were then visualized using Uniform Manifold Approximation and Projection (UMAP). All data was analyzed using R version 3.6.2 with a modified version of the code published by (81), or with the corresponding FlowJo plugins.

### Cell counting and quantification

Cells were manually counted using the multi-point tool in ImageJ in a blind manner. GFP+ astrocytes and oligodendrocytes were identified using both morphology and cell type-specific markers (astrocytes: GFAP/glutamine synthetase;).

### Magnetic Resonance Imaging

Mice were scanned at multiple time points. The images represent different brain coordinates with the images from the same mouse. Images were acquired on a small animal 1 T MRI scanner (Bruker ICON) with a 26 mm diameter mouse head coil. Images were acquired using a 2D T2-weighted sequence (TR = 3202 ms, TE = 85 ms, resolution = 0.21 × 0.21 × 0.50 mm^3^, averages = 15; acquisition time of 6 min), axial orientation.

### Extraction of RNA and DNA

Using the AllPrep DNA/RNA/protein Universal Kit (Qiagen Cat. No. 80004), total RNA and genomic DNA was extracted from isolated tumor ex-vivo cell lines and primary tumor tissues micro-dissected and flash frozen. Manufacturer protocols and instructions were followed.

### GC/MS Sample Preparation and Metabolite Measurements

Flash frozen brain tumor tissues were weighed and placed in pre-chilled Eppendorf brand tubes to which 1 ml of 80% methanol/water was added along with four 2.8mm ceramic beads. Samples were subjected to 45 sec of bead beating at 50Hz (4x) (SpeedMill Plus homogenizer). Samples were centrifuged (15,000 rpm) and the supernatants were transferred to new pre-chilled tubes containing 1 µl of 800 ng/µl 2H27-Myristic in pyridine. Followed by vacuum drying of the samples.

After drying, samples were subjected to a two-step derivatization;(i) Samples were resuspended in 30 µl of 10 mg/ml Methoxyamine:HCl in anhydrous pyridine (MOX). (ii) Samples were sonicated and vortexed 15 seconds (3x), centrifuged for 3 minutes at RT and incubated for 30 minutes. The samples were centrifuged for 2 minutes and supernatants transferred to GC/MS sample vials containing 250 µl glass inserts with 70 µl of N-tert-butyldimethylsilyl-N-methyltrifluoroacetamide (MTBSTFA) and incubated at 70°C for 60 minutes. An Agilent 5975C GC-MS equipped with a DB-5MS+DG (30 m x 250 µm x 0.25 µm) capillary column (Agilent J&W, Santa Clara, CA, USA) was used for all GC-MS experiments and data collected by electron impact set at 70 eV both in scan (50-1000 m/z) and single ion monitoring modes. A total of 1 µl of derivatized sample was injected per run in splitless mode with inlet temperature set to 280°C, using helium as a carrier gas with a flow rate such that (2H27-myristic acid 18 minutes). At specific temperatures, sample data were acquired in scan mode (50-1000 m/z) or in single ion monitoring (SIM) where the M-57 [M+•-C4H9•]+ fragment was used for relative quantitation (area under the curve) in both modes of data acquisition, except for citrate and isocitrate where the M/z 459 as describe previously (82). The spectra and retention times of all metabolites reported were confirmed by methoxylamine – tert-butyldimethylsilylated authentic standards. For saturating metabolites, samples were diluted 1:19 with the same ratio of derivatization reagents and re-run in both scan and SIM modes. The metabolite area under the curve was normalized to tissue weight.

### Methylation sequencing and analysis

Mice were sacrificed by cervical dislocation and flash frozen, micro-dissected primary brain tumor tissue was analyzed. Whole-Genome Bisulfite Sequencing (WGBS) raw data (reads) were submitted to Bismark (version 0.22.3) for mapping and methylation calling, against mouse genome version mm10/GRCm38, discarding duplicate reads. Briefly, the methylation level at a CpG site was the number of reads with that site methylated divided by the total number of reads covering the site. To ensure comparability of region DNA methylation levels across all samples, only CpGs covered by ≥ 5x in all samples were retained for the computation of DNA methylation levels. We defined the average methylation for a genomic region as the coverage-weighted mean of the methylation levels of the individual CpGs within the region.

Subsequently, we averaged a region’s DNA methylation level over condition samples. Differentially methylated regions (DMRs) were identified by using an inhouse custom approach (unpublished), built around a two approach methodology, that combines a dynamic fragment strategy to define a methylated region (setting maximal distance between 2 adjacent common cytosines to 100bp and maximal fragment size to 1000bp with minimal CpG number of 10 in one fragment) and a two region weighted t-test on the difference of the average methylation values of each methylated region (p<0.01 & mR > 0.1 -thresholds to select DMRs).

We derived intergenic regions, exons, introns, and CGI (CpG Islands) from the RefSeq mouse gene model downloaded from the UCSC browser and we defined promoters as the regions 2000 bp upstream and 500 bp downstream of the same Refseq gene model. We used GREAT (Genomic Region Enrichment of Annotation Tool) to associate DMRs with genes. We limited the associations to genes within 20kb of DMRs and used an FDR threshold of 10^−6^ and a fold enrichment threshold of 2 (83)

A large-scale regularized classification approach similar to the one described in Amin *et al.* (63) using the LiblineaR R package was applied to distinguish *IDH^mut^* from *IDH^wt^* tumors based on methylation at loci that were differentially methylated in murine *IDH^mut^*-AP tumors. Specifically, we fit an L2-regularised logistic regression classifier to human LGG methylation data from TCGA focusing on DMR CpGs located in orthologous regions between human and mouse, inferred using the biomaRt R package. A 60%-40% split was used for training and validation.

### RNA-sequencing (RNA-seq) and analysis

#### Analysis of murine samples

Mice were sacrificed by cervical dislocation flash frozen, micro-dissected brain tumor tissue was analyzed. RNA was extracted from the brain tumor tissue with the use of the AllPrep DNA/RNA/protein Universal Kit (Qiagen Cat. No. 80004).

Purified polyA-mRNA was subsequently fragmented, and first and second strand cDNA synthesis performed using standard Illumina mRNA TruSeq library preparation protocols. Double stranded cDNA was subsequently processed for TruSeq dual-index Illumina library generation. For sequencing, pooled multiplexed libraries were run on a HiSeq 2500 machine on RAPID mode. Approximately 10 million 76bp single-end reads were retrieved per replicate condition. Resulting RNA-Seq data was analyzed by removing adaptor sequences using Trimmomatic (84), aligning sequencing data to GRCm38 – mm10 with STAR (85), and genome wide transcript count was quantified using featureCounts (86) to generate a raw and normalized (TPM) count matrix. Genes were identified as differentially expressed using R package DESeq2 with a cutoff of absolute log2FoldChange >= 1 and adjusted p value < 0.05 between experimental conditions (87). Functional enrichments of these differentially expressed genes were performed with enrichment analysis tool Enrichr (88) and the retrieved combined score (-log(p value) * odds ratio) was displayed.

#### Applying murine signatures to human expression profiles

Mouse and human gene IDs were interconverted using the biomaRt R package. RNA-seq data was retrieved for TCGA-LGG and TCGA-GB samples, along with mutational and clinical annotation using the TCGAbiolinks R package. Samples were clustered based on differentially expressed genes in mice using hierarchical clustering with Euclidean distance metric employing the ComplexHeatmap R package.

### Clustering and Gene Set Enrichment Analysis (GSEA)

Principal component analysis was performed using the DESeq2 package in R. Gene expressions of RNA-Seq data were clustered using hierarchical clustering based on one minus Pearson correlation test. For pathway enrichment analysis, the weighted GSEA Preranked mode was used on a set of curated signatures from the molecular signatures database (MSigDB v2023.2) (https://www.broadinstitute.org/gsea/msigdb/index.jsp). The metric scores were calculated using the sign of the fold change multiplied by the inverse of the p-value. Signatures with 15-500 genes were only considered for the further analyses, enriched signatures with an adjusted p value less than 0.05 were considered as statistically significant.

### Sparse whole-genome sequencing (sWGS) analysis

Mice were sacrificed by cervical dislocation and flash frozen, micro-dissected brain tumor tissue was analyzed. WES was conducted on genomic DNA (gDNA) isolated using the DNeasy Blood & Tissue Kit (QIAGEN) and WES was conducted and sequenced by BGI. The data was then processed through the Illumina (HiSeq) Exome Variant Detection Pipeline for detecting variants by the Bioinformatics Core at MSKCC. First, the FASTQ files were processed to remove any adaptor sequences at the end of the reads using cutadapt (v1.6). The files were then mapped using the BWA mapper (bwa mem v0.7.12). After mapping the SAM files were sorted and read group tags added using the PICARD tools. After sorting in coordinate order, the BAMs were processed with PICARD MarkDuplicates. The marked BAMfiles were then processed using the GATK toolkit (v 3.2) according to the best practices for tumor normal pairs. They were first realigned using ABRA (v 0.92) and then the base quality values recalibrated with the BaseQRecalibrator. Somatic variants were then called in the processed BAMs using muTect (v1.1.7) for SNV and the Haplotype caller from GATK with a custom post-processing script to call somatic indels. Mutations that occurred more than once among all in vivo mouse brain tumor samples, but did not appear in vitro prior to transplantation, were removed. Based on the information provided by Agilent SureSelect XT Mouse All Exon Kit, the total exome coverage was about 49.6MB. This coverage length was used to calculate mutations per MB and compared with publicly available mutational data downloaded from Alexandrov *et al*., 2013 (89).

### Human–mouse synteny analysis

Human–mouse synteny analysis was performed as described previously. Human reference human build hg19 and mouse reference genome build mm9 were used for the analysis while selecting a resolution of 400 kb of contiguous sequence (90).

### Tumor microenvironment and cell lineage deconvolution

The composition of the tumor microenvironment in bulk human and mouse samples was inferred using Gene Set Variation Analysis via the GSVA R package. The immune signatures were derived from the LGG-specific microenvironment signatures provided by ConsensusTME (91), supplemented with signatures as shown in **Supplementary Table 7**. Cell lineage was inferred in a similar manner via GSVA using lineage-specific signatures from Venteicher *et al.* (66), Verhaak *et al*. (65), Alcantara Llaguno *et al*. (92), and Neftel *et al*. (18), as listed in **Supplementary Table 6**.

### 10X spatial transcriptomic analysis

Mouse brains were isolated and fresh-frozen in methyl-butane cooled in liquid nitrogen cooled dry ice. Cryostat sections (10μm) were mounted on 10X Genomics Visium spatial transcriptomics slides and cDNA prepared according to the manufacturer’s recommendations including permeabilization for 36 minutes. Libraries were prepared using 10X Genomics library prep kit. Raw fastq files, alongside H&E images, were mapped and spatially resolved using spaceranger (v1.2.2, 10X Genomics) to a mm10 transcriptome modified to contain the eGFP sequence. Tumor spots were defined as either expressing the proliferation marker Ki67 or presenting evidence of CNAs, inferred by inferCNVpy. Gene signature scores for TiME and Neuro programs were calculated using EnrichMap’s signed weights module (93). To classify tissue regions based on these scores, each spot was assigned to one of two categories whether the EnrichMap score is above zero (TiME) or not (Neuro).

CNA inference was performed using inferCNVpy, with CNA signals estimated from spatially resolved transcriptomic profiles to identify genomic alterations across different tumor regions. To infer similar subclones within each mouse, the expression matrices from the same mouse were merged.

Tumor hotspots were identified using SpottedPy (72). Cycling and quiescent regions were defined using our previously developed G0 arrest signature (94) and the spots were categorized in the same way described above for *TiME*/*Neuro*. Cycling, quiescent, immune checkpoint blockade, and IFN gamma programs (Table S7) were scored across the slides using EnrichMap. Distances between hotspots were calculated using SpottedPy.

### Patient survival analysis

For each of the *TiME* and *Neuro* signatures, we dichotomized tumors into “high” and “low” groups using genetic-subtype– and center/batch–specific medians of the signature score (i.e. separate medians were computed within *IDH^mut^*-noncodel and *IDH^mut^*-codel for each cohort/batch). Kaplan–Meier curves and log-rank tests were used to compare overall survival between signature-defined groups in the full *IDH^mut^* cohort, as well as separately within *IDH^mut^*-codel and *IDH^mut^*-noncodel subsets. To adjust for potential confounding by clinical and technical variables, we fitted multivariable Cox proportional hazards models including signature group (high vs low), age at diagnosis, *IDH^mut^*-codel subtype and center/batch as covariates, reporting hazard ratios and 95% confidence intervals.

Overall survival analyses were performed in an integrated cohort of primary IDH-mutant gliomas assembled from three independent datasets (The Cancer Genome Atlas (TCGA), Chinese Glioma Genome Atlas (CGGA) and Glioma Longitudinal Analysis (GLASS). We restricted the analysis to tumors annotated as primary at diagnosis to avoid duplication of cases and over-inflation of survival events. Clinical variables were curated and harmonized across cohorts according to the WHO 2021 classification of brain tumors (CNS5), including age at diagnosis, IDH-codel subtype (IDHmut-codel vs IDHmut-noncodel) and center/batch. After filtering for cases with both RNA-seq and complete clinical data, the final dataset comprised n = 690 IDH-mutant gliomas (n = 418 IDH-mut non-codel / IDH-A; n = 272 IDH-mut codel / IDH-O).

### Data visualization and statistical analysis

Analyses and visualization of the data were performed in R and Python. Graphs were generated using either the ggplot2, ggpubr R packages or matplotlib and seaborn Python libraries. Statistical significance between groups was calculated by two-tailed Student’s t test unless specified otherwise in the figure legend. Data are expressed as mean ± SEM. Group size was determined based on the results of preliminary experiments, and no statistical method was used to predetermine sample size. The indicated sample size (n) represents biological replicates. All samples that met proper experimental conditions were included in the analysis. Survival was measured using the Kaplan–Meier method. Statistical significance was determined by one- and two-way ANOVA, Student’s t test, and log-rank test using Prism 9 software (GraphPad Software) as indicated. Significance was set at ∗p < 0.05, ∗∗p < 0.01 or ∗∗∗p < 0.001.

### Antibody list

- Chicken polyclonal anti-GFP Abcam Cat# ab13970
- Mouse monoclonal anti-IDH1 R132H Dianova Cat# DIA-H09
- Rabbit polyclonal anti-ATRX Santa Cruz Biotechnology Cat# sc-15408
- Rabbit polyclonal anti-p53 Novocastra Cat# NCL-p53-CM5p
- Mouse monoclonal anti-GAPDH Santa Cruz Biotechnology Cat# sc-32233
- Mouse monoclonal anti-a-Tubulin Sigma Cat# T5168
- Rabbit monoclonal anti-Ki67 Abcam Cat# ab16667
- Mouse monoclonal anti-Nestin EMD Millipore Cat# MAB353
- Mouse monoclonal anti-GFAP EMD Millipore Cat# MAB360
- Rabbit monoclonal anti-NeuN Abcam Cat# ab177487
- Rabbit polyclonal anti-Olig2 EMD Millipore Cat# AB9610
- Goat polyclonal anti-PDGFRA R&D Systems Cat# AF1062
- Rabbit polyclonal anti-MBP EMD Millipore Cat# AB980
- Rat monoclonal anti-CD31 BD Pharmingen Cat# 550274
- Rabbit monoclonal 5-Methylcytosine (5mc)-Epigentek; Cat#A-1014-100
- Rabbit polyclonal 5-Hydroxymethylcytosine (5hmc)-Activemotif Cat#39769

