## Supplementary Material for "A somatic model of IDH-mutant astrocytoma reveals spatially organized tumor states conserved in human disease"

[†]Correspondence to: h.walczak@ucl.ac.uk or lowes@mskcc.org

### Supplementary Tables

Table S1: Histological summary of mouse brain tissue analyzed by neuropathologist.

| Slide label | Best fit WHO diagnosis | Diagnostic Features |
| --- | --- | --- |
| EV Control | No tumor | – |
| EV Control | No tumor | – |
| EV Control | No tumor | – |
| $IDH^{mut}$-AP # 1 | Astrocytoma, IDH-mutant, CNS WHO grade 3 | fairly severe anaplasia, some well-defined border but also infiltrative and leptomeningeal infiltration, vague pseudo-rosetting |
| $IDH^{mut}$-AP # 2 | Astrocytoma, IDH-mutant, CNS WHO grade 3 | diffusely infiltrative moderate anaplasia |
| $IDH^{mut}$-AP # 3 | Astrocytoma, IDH-mutant, CNS WHO grade 3 | fairly severe anaplasia, very diffuse infiltration, coarse vacuolation |
| $IDH^{mut}$-AP # 4 | Astrocytoma, IDH-mutant, CNS WHO grade 3 | diffusely infiltrative, moderate anaplasia, vacuolation |
| $IDH^{mut}$-AP # 5 | Astrocytoma, IDH-mutant, CNS WHO grade 3 | diffusely infiltrative, severe anaplasia, vacuolation |
| $IDH^{mut}$-AP # 6 | Astrocytoma, IDH-mutant, CNS WHO grade 3 | diffusely infiltrative, moderate anaplasia, vacuolation |
| $IDH^{mut}$-AP # 7 | Astrocytoma, IDH-mutant, CNS WHO grade 3 | diffusely infiltrative astrocytoma with leptomeningeal and diffuse parenchymal infiltration (with neuronal satellitosis). Some focal vacuolation and subventricular infiltration |
| $IDH^{mut}$-AP # 8 | Astrocytoma, IDH-mutant, CNS WHO grade 3 | Diffusely infiltrating small cell tumor with frequent mitoses. Subpial, perivascular and perineuronal infiltrate. |
| $IDH^{mut}$-AP # 9 | Astrocytoma, IDH-mutant, CNS WHO grade 3 | very diffusely infiltrative, moderate anaplasia, vacuolation with subventricular infiltration |

| | | |
| --- | --- | --- |
| $IDH^{mut}$-AP # 10 | Astrocytoma, IDH-mutant, CNS WHO grade 3 | pleomorphic, vacuolated, intraventricular, diffusely infiltrative |
| $IDH^{wt}$-AP # 1 | Astrocytoma, IDH-mutant, CNS WHO grade 3 | high grade tumor, surrounding tissue is vacuolated, diffusely infiltrative |
| $IDH^{wt}$-AP # 2 | Astrocytoma, IDH-mutant, CNS WHO grade 3 | Diffusely infiltrating small cell tumor with frequent mitoses. Subpial, perivascular and perineuronal infiltrate. |
| $IDH^{wt}$-AP # 3 | Astrocytoma, IDH-mutant, CNS WHO grade 3 | Diffusely infiltrating small cell tumor with frequent mitoses. Subpial, perivascular and perineuronal infiltrate. |
| $IDH^{wt}$-AP # 4 | Astrocytoma, IDH-mutant, CNS WHO grade 3 | Diffusely infiltrating small cell tumor with frequent mitoses. Scattered pleomorphism with bizarre multinucleate cells. Subpial, perivascular and perineuronal infiltrate. |
| $IDH^{wt}$-AP # 5 | Astrocytoma, IDH-mutant, CNS WHO grade 3 | Diffusely infiltrating small cell tumor with frequent mitoses. Subpial, perivascular and perineuronal infiltrate. |
| $IDH^{mut}$-AP-T # 1 | Astrocytoma, IDH-mutant, CNS WHO grade 3 | Diffusely infiltrating small cell tumor with frequent mitoses. Subpial, perivascular and perineuronal infiltrate. |
| $IDH^{mut}$-AP-T # 2 | Astrocytoma, IDH-mutant, CNS WHO grade 3 | Diffusely infiltrating small cell tumor with frequent mitoses. Subpial, perivascular and perineuronal infiltrate. |
| $IDH^{mut}$-AP-T # 3 | Astrocytoma, IDH-mutant, CNS WHO grade 3 | Diffusely infiltrating small cell tumor with frequent mitoses. Subpial, perivascular and perineuronal infiltrate. Focal vacuolation |
| $IDH^{mut}$-AP-T # 4 | Astrocytoma, IDH-mutant, CNS WHO grade 3 | Diffusely infiltrating small cell tumor with frequent mitoses. Subpial, perivascular and perineuronal infiltrate. |
| $IDH^{mut}$-AP-T # 5 | Astrocytoma, IDH-mutant, CNS WHO grade 3 | diffusely infiltrative tumor, cellular, mitotic, vacuolated |

Table S2: Summary of the results of Sanger sequencing of the *Trp53* locus in mouse brain tissue.

| Condition | Indel percentage | Knockout Score | Knock-in Score | ICE d Score | R Squared | Indels |
|---|---|---|---|---|---|---|
| $IDH^{mut}$-AP -*k* | 95 | 95 | none | 91 | 0.99 | {'0': 4.0, '1': 95.0} |
| $IDH^{mut}$-AP -*p* | 94 | 94 | none | 95 | 0.96 | {'0': 2.0, '1': 47.0, '-2': 47.0} |
| $IDH^{mut}$-AP -*d* | 87 | 87 | none | 85 | 0.98 | {'0': 11.0, '1': 87.0} |
| $IDH^{mut}$-AP -*g* | 89 | 89 | none | 86 | 0.98 | {'0': 9.0, '1': 89.0} |
| $IDH^{mut}$-AP -*i* | 89 | 89 | none | 95 | 0.93 | {'0': 4.0, '-1': 46.0, '-7': 43.0} |
| $IDH^{mut}$-AP -*f* | 99 | 99 | none | 96 | 0.99 | {'1': 99.0} |
| $IDH^{mut}$-AP -*z* | 96 | 96 | none | 97 | 0.96 | {'1': 59.0, '-2': 37.0} |
| $IDH^{mut}$-AP -*m* | 99 | 99 | none | 97 | 0.99 | {'1': 99.0} |
| $IDH^{mut}$-AP -*b* | 96 | 96 | none | 98 | 0.96 | {'1': 33.0, '-2': 63.0} |
| $IDH^{mut}$-AP -*h* | 84 | 84 | none | 83 | 0.98 | {'0': 14.0, '1': 84.0} |
| $IDH^{mut}$-AP -*l* | 99 | 99 | none | 96 | 0.99 | {'1': 99.0} |
| $IDH^{mut}$-AP -*d* | 99 | 99 | none | 96 | 0.99 | {'1': 99.0} |
| $IDH^{mut}$-AP -*y* | 99 | 99 | none | 96 | 0.99 | {'1': 99.0} |
| $IDH^{mut}$-AP -*e* | 87 | 87 | none | 85 | 0.97 | {'0': 10.0, '-1': 87.0} |
| $IDH^{mut}$-AP -*x* | 99 | 99 | none | 98 | 0.99 | {'1': 99.0} |
| $IDH^{wt}$-AP -*1* | 97 | 97 | none | 92 | 0.99 | {'0': 2.0, '1': 97.0} |
| $IDH^{wt}$-AP -*2* | 60 | 60 | none | 60 | 0.96 | {'0': 36.0, '1': 60.0} |
| $IDH^{wt}$-AP -*3* | 96 | 96 | none | 100 | 0.96 | {'-1': 49.0, '-4': 47.0} |
| *EV-Control* | 0 | 0 | none | 1 | 1 | {'0': 100.0, '-1': 0.0} |
| *EV-Control* | 0 | 0 | none | 1 | 1 | {'0': 100.0, '-1': 0.0} |

***ICE d**: Score reflecting the discordance between the edited and control sequencing traces. Specifically, the ICE-d reflects the **Δ** d, or the difference between the control and edited alignment before the cut site and after the cut site.*

Table S3: sWGS murine sample annotations

| Murine sample ID | *IDHwt* or *IDHmut* | Fig 2F |
|---|---|---|
| mm10.TB00121 | WT | NO |
| mm10.TB00122 | WT | NO |
| mm10.TB00123 | MUT | YES |
| mm10.TB00124 | MUT | YES |
| mm10.TB00125 | MUT | YES |
| mm10.TB00126 | MUT | YES |
| mm10.TB00127 | MUT | YES |
| mm10.TB00133 | MUT | YES |
| mm10.TB00134 | MUT | YES |
| mm10.TB00135 | MUT | YES |
| mm10.TB00141 | WT | NO |
| mm10.TB00142 | MUT | YES |
| mm10.TB00143 | MUT | YES |
| mm10.TB00144 | MUT | YES |
| mm10.TB00145 | MUT | YES |
| mm10.TB00146 | MUT | YES |
| mm10.TB00147 | MUT | YES |
| mm10.TB00152 | MUT | YES |
| mm10.TB00165 | MUT | YES |
| mm10.TB00166 | MUT | NO |
| mm10.TB00167 | MUT | NO |
| mm10.TB00168 | MUT | NO |
| mm10.TB00169 | MUT | YES |
| mm10.TB00170 | MUT | NO |
| mm10.TB00140 | Control | NO |
| mm10.TB00153 | Control | NO |
| mm10.TB00154 | Control | NO |

Table S4: RNA-seq sample annotations

| Sample Name | IDH | P53 | ATRX | Condition |
| --- | --- | --- | --- | --- |
| $IDH^{mut}$-AP ***-1a*** | R132H | gRNA | shRNA | Neuro |
| $IDH^{mut}$-AP ***-1b*** | R132H | gRNA | shRNA | Neuro |
| $IDH^{mut}$-AP ***-1c*** | R132H | gRNA | shRNA | Neuro |
| $IDH^{mut}$-AP ***-1d*** | R132H | gRNA | shRNA | Neuro |
| $IDH^{mut}$-AP ***-1e*** | R132H | gRNA | shRNA | Neuro |
| $IDH^{mut}$-AP ***-2a*** | R132H | gRNA | shRNA | Neuro |
| $IDH^{mut}$-AP ***-2b*** | R132H | gRNA | shRNA | TiME |
| $IDH^{mut}$-AP ***-3a*** | R132H | gRNA | shRNA | Neuro |
| $IDH^{mut}$-AP ***-3b*** | R132H | gRNA | shRNA | Neuro |
| $IDH^{mut}$-AP ***-3c*** | R132H | gRNA | shRNA | TiME |
| $IDH^{mut}$-AP ***-4a*** | R132H | gRNA | shRNA | TiME |
| $IDH^{mut}$-AP ***-4b*** | R132H | gRNA | shRNA | TiME |
| $IDH^{mut}$-AP ***-4c*** | R132H | gRNA | shRNA | Neuro |
| $IDH^{mut}$-AP ***-5a*** | R132H | gRNA | shRNA | Neuro |
| $IDH^{mut}$-AP ***-5b*** | R132H | gRNA | shRNA | Neuro |
| $IDH^{mut}$-AP ***-6a*** | R132H | gRNA | shRNA | TiME |
| $IDH^{mut}$-AP ***-6b*** | R132H | gRNA | shRNA | Neuro |
| $IDH^{mut}$-AP ***-7a*** | R132H | gRNA | shRNA | TiME |
| $IDH^{mut}$-AP ***-7b*** | R132H | gRNA | shRNA | TiME |
| $IDH^{mut}$-AP ***-8a*** | R132H | gRNA | shRNA | Neuro |
| $IDH^{mut}$-AP ***-8b*** | R132H | gRNA | shRNA | Neuro |
| $IDH^{mut}$-AP ***-9a*** | R132H | gRNA | shRNA | Neuro |
| $IDH^{mut}$-AP ***-9b*** | R132H | gRNA | shRNA | TiME |
| $IDH^{mut}$-AP ***-10*** | R132H | gRNA | shRNA | Neuro |
| $IDH^{mut}$-AP ***-11*** | R132H | gRNA | shRNA | Neuro |
| $IDH^{mut}$-AP ***-12*** | R132H | gRNA | shRNA | TiME |
| $IDH^{mut}$-AP ***-13*** | R132H | gRNA | shRNA | Neuro |
| $IDH^{mut}$-AP ***-14*** | R132H | gRNA | shRNA | TiME |

| | | | | |
|---|---|---|---|---|
| $IDH^{mut}$-AP ***-15a*** | R132H | gRNA | shRNA | Neuro |
| $IDH^{mut}$-AP ***-15b*** | R132H | gRNA | shRNA | Neuro |
| $IDH^{mut}$-AP ***-15c*** | R132H | gRNA | shRNA | Neuro |
| $IDH^{mut}$-AP ***-15d*** | R132H | gRNA | shRNA | TiME |
| $IDH^{mut}$-AP ***-16a*** | R132H | gRNA | shRNA | Neuro |
| $IDH^{mut}$-AP ***16b*** | R132H | gRNA | shRNA | Neuro |
| $IDH^{wt}$-AP ***-1*** | WT | gRNA | shRNA | |
| $IDH^{wt}$-AP ***-2a*** | WT | gRNA | shRNA | |
| $IDH^{wt}$-AP ***-2b*** | WT | gRNA | shRNA | |
| $IDH^{wt}$-AP ***-3*** | WT | gRNA | shRNA | |
| $IDH^{wt}$-AP ***-4a*** | WT | gRNA | shRNA | |
| $IDH^{wt}$-AP ***-4b*** | WT | gRNA | shRNA | |
| $IDH^{wt}$-AP ***-4c*** | WT | gRNA | shRNA | |
| ***EV-Control- 1*** | | | | |
| ***EV-Control- 2*** | | | | |
| ***EV-Control- 3*** | | | | |
| ***EV-Control- 4a*** | | | | |
| ***EV-Control- 4b*** | | | | |
| ***EV-Control- 4c*** | | | | |
| ***EV-Control- 4d*** | | | | |

Table S5: Signatures from Venteicher et al. 2017

| Oligo | Astro | Stemness | IDH-O_accountedByGenetics | IDH-A_accountedByGenetics | IDH-O_notaccountedByGenetics | IDH-A_notaccountedByGenetics |
|---|---|---|---|---|---|---|
| OLIG1 | APOE | SOX4 | ANK3 | ACADM | ABCC8 | EGR2 |
| NEU4 | SPARCL1 | DCX | BTBD17 | ADCK4 | ABHD2 | FBXO32 |
| GPR17 | ID4 | IGFBPL1 | CA10 | ADPRHL2 | ACAT2 | FOS |
| SLC1A1 | TIMP3 | SOX11 | CA12 | AKIRIN1 | ACTL6B | HMG20B |
| SIRT2 | MLC1 | TCF4 | CACNG4 | ARHGEF1 | AEN | HSPA1B |
| MYT1 | ID3 | NREP | CDKN1A | BCAS2 | C8orf46 | LDHA |
| OLIG2 | TNC | RND3 | CRTAC1 | BTF3L4 | CDHR1 | NDRG1 |
| TMEFF2 | ARHGEF26 | CCND2 | CSPG5 | CAPNS1 | CHGA | PCDH15 |
| OMG | AGT | MIAT | DUSP6 | CASP9 | CHGB | PDE8A |
| RTKN | RGMA | CAMK2N1 | EPN2 | CCNL2 | CHL1 | PHYH |
| HIP1R | JUN | STMN4 | ETV5 | CDC42 | CMBL | SGK3 |

| | | | | | | |
|---|---|---|---|---|---|---|
| LHFPL3 | EZR | STMN1 | FGFBP3 | CLIC4 | DBC1 | SNAPC2 |
| GRIA4 | SLC1A3 | MYT1L | GFRA1 | CMPK1 | DGCR6 | TSPO |
| SERINC5 | ALDOC | HN1 | GPR17 | CSDE1 | DHCR7 | |
| NXPH1 | DTNA | RNF122 | KCNIP1 | DNAJC16 | DRG2 | |
| BMP4 | SOX9 | PROX1 | KCNIP3 | DR1 | FABP7 | |
| EHD3 | NMB | KLHDC8A | MMD2 | EPS15 | FAM155A | |
| CSPG4 | GFAP | ELAVL4 | NCAN | ERI3 | GABRA3 | |
| DSCAM | SLC1A2 | NMNAT2 | NLGN3 | EVI2A | GABRG2 | |
| GALNT13 | MALAT1 | TUBB | PHLDA3 | EXOSC10 | GRIA1 | |
| LRRN1 | FOS | ROBO1 | ROBO1 | EXOSC5 | HAPLN1 | |
| CNP | FOSB | NELL2 | SHC3 | FAM69A | HMGCR | |
| PDGFRA | ABCA1 | MLLT11 | SLC35F1 | FBL | HMGCS1 | |
| PTGDS | ADHFE1 | CELF4 | SNX22 | FBXO42 | HTRA1 | |

| | | | | | |
|---|---|---|---|---|---|
| BCAS1 | KLF6 | POU3F2 | SPRED2 | FBXO44 | IL11RA |
| PLXNB3 | DOCK7 | H3F3B | TGFA | FOXJ3 | INSIG1 |
| SLC44A1 | IRF2BP2 | ENC1 | | FUBP1 | KCNIP2 |
| PHLDB1 | SPRY2 | GNG2 | | GFAP | KIAA1244 |
| | | ACOT7 | | GNAI3 | LCAT |
| | | AKT3 | | GNB1 | LDLR |
| | | ARL4C | | GNG5 | LMO3 |
| | | FNBP1L | | GPBP1L1 | LRRC4C |
| | | VOPP1 | | HDAC1 | LRRTM4 |
| | | TOX3 | | HP1BP3 | MDK |
| | | TUBB3 | | HYI | MMAB |
| | | SCG2 | | KIF1B | MYT1L |
| | | TMSB15A | | KLHL21 | NELL2 |
| | | TFDP2 | | KLHL4 | NRSN1 |

| | | | | | |
|---|---|---|---|---|---|
| | | TMSB4X | | KPNA6 | NTM |
| | | CDC42 | | LRRC41 | PCSK2 |
| | | STMN2 | | LRRC8D | PPFIBP2 |
| | | KCTD13 | | LSM14A | PREX2 |
| | | RPH3A | | MAD2L2 | PTPRN |
| | | KIF5C | | MRPS15 | RAB31 |
| | | NFIX | | MTF2 | RIMS2 |
| | | CALM1 | | NFIA | RPH3A |
| | | TNPO2 | | NOC2L | RPL22L1 |
| | | BOC | | NRD1 | SCD |
| | | KLHL13 | | OSBPL9 | SCN3B |
| | | PGAP1 | | PEF1 | SEPT8 |
| | | RBFOX2 | | PLOD1 | SEZ6 |

| | | | | | |
|---|---|---|---|---|---|
| | | TMSB10 | | PNRC2 | SEZ6L2 |
| | | DYNLT1 | | PPAP2B | SLC1A2 |
| | | TMSB15B | | PPCS | SLC25A18 |
| | | TCEAL7 | | PRDM2 | SLC38A3 |
| | | PTS | | PRDX1 | SLC6A1 |
| | | BICD1 | | PRPF38B | SNAP25 |
| | | UCHL1 | | PSRC1 | SPOCK1 |
| | | COMMD3 | | RBBP4 | SSTR2 |
| | | MCM7 | | RHOC | ST6GAL2 |
| | | AMZ2 | | RPL11 | STAG3L4 |
| | | PDRG1 | | RPL18 | STMN2 |
| | | DDAH2 | | RPL22 | SVOP |
| | | KLC1 | | RPL5 | SYT4 |
| | | PCSK2 | | RPS16 | TMEM97 |

| | | | | | |
|---|---|---|---|---|---|
| | | OAZ1 | | RPS8 | TNFRSF10B |
| | | TIMM17A | | S100PBP | VAT1L |
| | | YWHAG | | SCP2 | VSTM2A |
| | | CBX1 | | SERBP1 | ZDHHC22 |
| | | SMS | | SERTAD1 | ZMAT3 |
| | | DGUOK | | SH3GLB1 | |
| | | SNRPG | | SHKBP1 | |
| | | CDK6 | | TMEM167B | |
| | | GOLT1B | | TRIT1 | |
| | | DUSP10 | | TXLNA | |
| | | ATP5J | | TXNDC12 | |
| | | DYNLRB1 | | UBA2 | |
| | | TCP1 | | WDR77 | |
| | | GADD45G | | YBX1 | |

| | | | | |
|---|---|---|---|---|
| | | SEC31A | | YTHDF2 |
| | | CNOT7 | | ZBTB17 |
| | | DDX39A | | ZNF146 |
| | | SRGAP2 | | ZNF644 |
| | | MAST2 | | |
| | | PGK1 | | |
| | | CELF3 | | |
| | | ZFAS1 | | |
| | | ENO2 | | |
| | | SNRPB | | |
| | | DRG1 | | |

68 Table S6: Signatures employed for Immune deconvolution analysis.

| Signature | Gene | Source |
| --- | --- | --- |
| MDM_Joyce | ACP5 | Joyce |
| MDM_Joyce | ADAMDEC1 | Joyce |
| MDM_Joyce | ANXA1 | Joyce |
| MDM_Joyce | CCL3 | Joyce |
| MDM_Joyce | CD207 | Joyce |
| MDM_Joyce | CD209C | Joyce |
| MDM_Joyce | CD209D | Joyce |
| MDM_Joyce | CD209E | Joyce |
| MDM_Joyce | CD209B | Joyce |
| MDM_Joyce | CD209A | Joyce |
| MDM_Joyce | CD72 | Joyce |
| MDM_Joyce | CLEC10A | Joyce |
| MDM_Joyce | MGL2 | Joyce |
| MDM_Joyce | F13A1 | Joyce |
| MDM_Joyce | FCER1A | Joyce |
| MDM_Joyce | FCGR3 | Joyce |
| MDM_Joyce | FCGR2B | Joyce |
| MDM_Joyce | FPR-RS6 | Joyce |
| MDM_Joyce | FPR-RS4 | Joyce |
| MDM_Joyce | FPR2 | Joyce |
| MDM_Joyce | FPR-RS3 | Joyce |
| MDM_Joyce | FPR3 | Joyce |
| MDM_Joyce | FPR-RS7 | Joyce |
| MDM_Joyce | GPNMB | Joyce |
| MDM_Joyce | GM49368 | Joyce |
| MDM_Joyce | ITGAM | Joyce |
| MDM_Joyce | LGALS3 | Joyce |
| MDM_Joyce | MMP12 | Joyce |

| | | |
|---|---|---|
| MDM_Joyce | PTPRC | Joyce |
| MDM_Joyce | SDS | Joyce |
| MDM_Joyce | SLC16A10 | Joyce |
| MDM_Joyce | TGFBI | Joyce |
| MDM_Joyce | VCAN | Joyce |
| MDM_Consensus | ACP5 | Becher&Joyce |
| MDM_Consensus | ADAMDEC1 | Becher&Joyce |
| MDM_Consensus | CCL3 | Becher&Joyce |
| MDM_Consensus | CD207 | Becher&Joyce |
| MDM_Consensus | CD209C | Becher&Joyce |
| MDM_Consensus | CD209D | Becher&Joyce |
| MDM_Consensus | CD209E | Becher&Joyce |
| MDM_Consensus | CD209B | Becher&Joyce |
| MDM_Consensus | CD209A | Becher&Joyce |
| MDM_Consensus | CD72 | Becher&Joyce |
| MDM_Consensus | CLEC10A | Becher&Joyce |
| MDM_Consensus | MGL2 | Becher&Joyce |
| MDM_Consensus | F13A1 | Becher&Joyce |
| MDM_Consensus | FCER1A | Becher&Joyce |
| MDM_Consensus | FCGR3 | Becher&Joyce |
| MDM_Consensus | FCGR2B | Becher&Joyce |
| MDM_Consensus | FPR-RS6 | Becher&Joyce |
| MDM_Consensus | FPR-RS4 | Becher&Joyce |
| MDM_Consensus | FPR2 | Becher&Joyce |
| MDM_Consensus | FPR-RS3 | Becher&Joyce |
| MDM_Consensus | FPR3 | Becher&Joyce |
| MDM_Consensus | FPR-RS7 | Becher&Joyce |
| MDM_Consensus | ITGA4 | Becher&Joyce |
| MDM_Consensus | GM49368 | Becher&Joyce |

| | | |
| --- | --- | --- |
| MDM_Consensus | ITGAM | Becher&Joyce |
| MDM_Consensus | MMP12 | Becher&Joyce |
| MDM_Consensus | PTPRC | Becher&Joyce |
| MDM_Consensus | SDS | Becher&Joyce |
| MDM_Consensus | SLC16A10 | Becher&Joyce |
| MDM_Consensus | TGFBI | Becher&Joyce |
| Microglia_Joyce | ACSM5 | Joyce |
| Microglia_Joyce | ACY3 | Joyce |
| Microglia_Joyce | BHLHE41 | Joyce |
| Microglia_Joyce | CX3CR1 | Joyce |
| Microglia_Joyce | HAMP | Joyce |
| Microglia_Joyce | HAMP2 | Joyce |
| Microglia_Joyce | HS3ST4 | Joyce |
| Microglia_Joyce | IL1A | Joyce |
| Microglia_Joyce | GM49368 | Joyce |
| Microglia_Joyce | ITGAM | Joyce |
| Microglia_Joyce | MED12L | Joyce |
| Microglia_Joyce | MLXIPL | Joyce |
| Microglia_Joyce | P2RY12 | Joyce |
| Microglia_Joyce | P2RY13 | Joyce |
| Microglia_Joyce | PTCRA | Joyce |
| Microglia_Joyce | PTPRC | Joyce |
| Microglia_Joyce | RYR1 | Joyce |
| Microglia_Joyce | SCIN | Joyce |
| Microglia_Joyce | SELPLG | Joyce |
| Microglia_Joyce | SLC2A5 | Joyce |
| Microglia_Joyce | ST6GAL1 | Joyce |
| Microglia_Joyce | TAL1 | Joyce |
| Microglia_Joyce | TLR3 | Joyce |

| | | |
|---|---|---|
| Microglia_Joyce | TMEM119 | Joyce |
| Microglia_Joyce | TNFRSF13C | Joyce |
| Microglia_Consensus | ACSM5 | Becher&Joyce&Venteicher |
| Microglia_Consensus | ACY3 | Becher&Joyce&Venteicher |
| Microglia_Consensus | BHLHE41 | Becher&Joyce&Venteicher |
| Microglia_Consensus | CX3CR1 | Becher&Joyce&Venteicher |
| Microglia_Consensus | HAMP | Becher&Joyce&Venteicher |
| Microglia_Consensus | HAMP2 | Becher&Joyce&Venteicher |
| Microglia_Consensus | HS3ST4 | Becher&Joyce&Venteicher |
| Microglia_Consensus | IL1A | Becher&Joyce&Venteicher |
| Microglia_Consensus | GM49368 | Becher&Joyce&Venteicher |
| Microglia_Consensus | ITGAM | Becher&Joyce&Venteicher |
| Microglia_Consensus | MED12L | Becher&Joyce&Venteicher |
| Microglia_Consensus | MLXIPL | Becher&Joyce&Venteicher |
| Microglia_Consensus | P2RY12 | Becher&Joyce&Venteicher |
| Microglia_Consensus | P2RY13 | Becher&Joyce&Venteicher |
| Microglia_Consensus | PTCRA | Becher&Joyce&Venteicher |
| Microglia_Consensus | PTPRC | Becher&Joyce&Venteicher |
| Microglia_Consensus | RYR1 | Becher&Joyce&Venteicher |
| Microglia_Consensus | SCIN | Becher&Joyce&Venteicher |
| Microglia_Consensus | SELPLG | Becher&Joyce&Venteicher |
| Microglia_Consensus | SLC2A5 | Becher&Joyce&Venteicher |
| Microglia_Consensus | ST6GAL1 | Becher&Joyce&Venteicher |
| Microglia_Consensus | TAL1 | Becher&Joyce&Venteicher |
| Microglia_Consensus | TLR3 | Becher&Joyce&Venteicher |

| | | |
|---|---|---|
| Microglia_Consensus | TMEM119 | Becher&Joyce&Venteicher |
| Microglia_Consensus | TNFRSF13C | Becher&Joyce&Venteicher |
| T.cell.inhibition | ADORA2A | Joyce |
| T.cell.inhibition | BTLA | Joyce |
| T.cell.inhibition | CD160 | Joyce |
| T.cell.inhibition | CTLA4 | Joyce |
| T.cell.inhibition | HAVCR2 | Joyce |
| T.cell.inhibition | LAG3 | Joyce |
| T.cell.inhibition | LAIR1 | Joyce |
| T.cell.inhibition | PDCD1 | Joyce |
| T.cell.inhibition | TIGIT | Joyce |
| T.cell.inhibition | TNFRSF25 | Joyce |
| T.cell.inhibition | TNFRSF8 | Joyce |
| T_cell_activation | ADORA2A | Joyce |
| T_cell_activation | BTLA | Joyce |
| T_cell_activation | CD160 | Joyce |
| T_cell_activation | CD244A | Joyce |
| T_cell_activation | CD27 | Joyce |
| T_cell_activation | CD28 | Joyce |
| T_cell_activation | CD40LG | Joyce |
| T_cell_activation | CD44 | Joyce |
| T_cell_activation | CD48 | Joyce |
| T_cell_activation | CD70 | Joyce |
| T_cell_activation | CTLA4 | Joyce |
| T_cell_activation | HAVCR2 | Joyce |
| T_cell_activation | ICOS | Joyce |
| T_cell_activation | LAG3 | Joyce |

| | | |
| --- | --- | --- |
| T_cell_activation | LAIR1 | Joyce |
| T_cell_activation | PDCD1 | Joyce |
| T_cell_activation | TIGIT | Joyce |
| T_cell_activation | TNFRSF14 | Joyce |
| T_cell_activation | TNFRSF18 | Joyce |
| T_cell_activation | TNFRSF25 | Joyce |
| T_cell_activation | TNFRSF4 | Joyce |
| T_cell_activation | TNFRSF8 | Joyce |
| T_cell_activation | TNFRSF9 | Joyce |
| T_cell_activation | TNFSF14 | Joyce |
| T_cell_activation | TNFSF9 | Joyce |
| Macrophages_M2 | ADORA3 | Joyce |
| Macrophages_M2 | ALOX15 | Joyce |
| Macrophages_M2 | ALOX5AP | Joyce |
| Macrophages_M2 | CCL17 | Joyce |
| Macrophages_M2 | CCL3 | Joyce |
| Macrophages_M2 | CCL4 | Joyce |
| Macrophages_M2 | CD163 | Joyce |
| Macrophages_M2 | CD200R1 | Joyce |
| Macrophages_M2 | CD200R4 | Joyce |
| Macrophages_M2 | CD200R3 | Joyce |
| Macrophages_M2 | CD200R2 | Joyce |
| Macrophages_M2 | F13A1 | Joyce |
| Macrophages_M2 | FN1 | Joyce |
| Macrophages_M2 | IL10 | Joyce |
| Macrophages_M2 | IL17RB | Joyce |
| Macrophages_M2 | IL4RA | Joyce |
| Macrophages_M2 | MARCO | Joyce |
| Macrophages_M2 | MMP1B | Joyce |

| | | |
|---|---|---|
| Macrophages_M2 | MMP1A | Joyce |
| Macrophages_M2 | MMP12 | Joyce |
| Macrophages_M2 | MRC1 | Joyce |
| Macrophages_M2 | STAB1 | Joyce |
| Macrophages_M2 | TG | Joyce |
| Macrophages_M2 | TGFB1 | Joyce |
| Macrophages_M2 | TGFBR2 | Joyce |
| Macrophages_M2 | TGM2 | Joyce |
| CD4_Tcells | ANKRD55 | EPIC |
| CD4_Tcells | DGKA | EPIC |
| CD4_Tcells | FOXP3 | EPIC |
| CD4_Tcells | GCNT4 | EPIC |
| CD4_Tcells | IL2RA | EPIC |
| CD4_Tcells | RCAN3 | EPIC |
| CD4_Tcells | TBC1D4 | EPIC |
| CD4_Tcells | TRAT1 | EPIC |
| MicrogliaMacrophageCorrGenes | APLNR | Venteicher |
| MicrogliaMacrophageCorrGenes | C1RA | Venteicher |
| MicrogliaMacrophageCorrGenes | C1RB | Venteicher |
| MicrogliaMacrophageCorrGenes | C1S2 | Venteicher |
| MicrogliaMacrophageCorrGenes | C1S1 | Venteicher |
| MicrogliaMacrophageCorrGenes | C4B | Venteicher |
| MicrogliaMacrophageCorrGenes | CCDC103 | Venteicher |
| MicrogliaMacrophageCorrGenes | CNN3 | Venteicher |
| MicrogliaMacrophageCorrGenes | CP | Venteicher |
| MicrogliaMacrophageCorrGenes | ECM2 | Venteicher |

| | | |
|---|---|---|
| MicrogliaMacrophageCorrGenes | EFEMP1 | Venteicher |
| MicrogliaMacrophageCorrGenes | FBXO32 | Venteicher |
| MicrogliaMacrophageCorrGenes | GLIS3 | Venteicher |
| MicrogliaMacrophageCorrGenes | HEG1 | Venteicher |
| MicrogliaMacrophageCorrGenes | ITGB4 | Venteicher |
| MicrogliaMacrophageCorrGenes | KCNJ8 | Venteicher |
| MicrogliaMacrophageCorrGenes | LRRC55 | Venteicher |
| MicrogliaMacrophageCorrGenes | LTBP2 | Venteicher |
| MicrogliaMacrophageCorrGenes | MATN2 | Venteicher |
| MicrogliaMacrophageCorrGenes | PMP2 | Venteicher |
| MicrogliaMacrophageCorrGenes | RAB23 | Venteicher |
| MicrogliaMacrophageCorrGenes | RDH10 | Venteicher |
| MicrogliaMacrophageCorrGenes | SERPINA3I | Venteicher |
| MicrogliaMacrophageCorrGenes | SERPINA3N | Venteicher |
| MicrogliaMacrophageCorrGenes | SERPINA3K | Venteicher |
| MicrogliaMacrophageCorrGenes | SERPINA3A | Venteicher |
| MicrogliaMacrophageCorrGenes | SERPINA3M | Venteicher |
| MicrogliaMacrophageCorrGenes | SERPINA3F | Venteicher |
| MicrogliaMacrophageCorrGenes | SERPINA3C | Venteicher |
| MicrogliaMacrophageCorrGenes | SERPINA3J | Venteicher |
| MicrogliaMacrophageCorrGenes | SERPINA3G | Venteicher |
| MicrogliaMacrophageCorrGenes | SERPINA3B | Venteicher |
| MicrogliaMacrophageCorrGenes | SFRP4 | Venteicher |
| MicrogliaMacrophageCorrGenes | VCAM1 | Venteicher |
| MicrogliaMacrophageCorrGenes | ZBTB7B | Venteicher |

| | | |
| --- | --- | --- |
| Bcells | BANK1 | EPIC |
| Bcells | CD79A | EPIC |
| Bcells | CD79B | EPIC |
| Bcells | FCER2A | EPIC |
| Bcells | FCRL5 | EPIC |
| Bcells | MS4A1 | EPIC |
| Bcells | PAX5 | EPIC |
| Bcells | POU2AF1 | EPIC |
| Bcells | STAP1 | EPIC |
| Bcells | TCL1 | EPIC |
| Exhaustion | BTLA | own list |
| Exhaustion | CD160 | own list |
| Exhaustion | CD244A | own list |
| Exhaustion | CD274 | own list |
| Exhaustion | CTLA4 | own list |
| Exhaustion | EOMES | own list |
| Exhaustion | HAVCR2 | own list |
| Exhaustion | LAG3 | own list |
| Exhaustion | PDCD1 | own list |
| Exhaustion | PTGER4 | own list |
| Exhaustion | TBX21 | own list |
| Exhaustion | TIGIT | own list |
| APC.T.cell.inhibition | BTNL2 | Joyce |
| APC.T.cell.inhibition | CD274 | Joyce |
| APC.T.cell.inhibition | CD276 | Joyce |
| APC.T.cell.inhibition | PDCD1LG2 | Joyce |
| APC.T.cell.inhibition | VTCN1 | Joyce |

| | | |
| --- | --- | --- |
| APC_activation | BTNL2 | Joyce |
| APC_activation | CD274 | Joyce |
| APC_activation | CD276 | Joyce |
| APC_activation | CD40 | Joyce |
| APC_activation | CD80 | Joyce |
| APC_activation | CD86 | Joyce |
| APC_activation | ICOSL | Joyce |
| APC_activation | PDCD1LG2 | Joyce |
| APC_activation | TNFSF15 | Joyce |
| APC_activation | TNFSF18 | Joyce |
| APC_activation | TNFSF4 | Joyce |
| APC_activation | VTCN1 | Joyce |
| MDM4_Becher | CADM1 | Becher |
| MDM4_Becher | CD14 | Becher |
| MDM4_Becher | CX3CR1 | Becher |
| MDM4_Becher | FCGR1 | Becher |
| MDM4_Becher | ITGA4 | Becher |
| MDM4_Becher | GM49368 | Becher |
| MDM4_Becher | ITGAM | Becher |
| MDM4_Becher | PTPRC | Becher |
| Monocytes_Becher | CCR2 | Becher |
| Monocytes_Becher | CD14 | Becher |
| Monocytes_Becher | SIGLECF | Becher |
| Monocytes_Becher | SIGLECH | Becher |
| Monocytes_Becher | CD33 | Becher |
| Monocytes_Becher | GM49368 | Becher |
| Monocytes_Becher | ITGAM | Becher |

| | | |
|---|---|---|
| Memory_Tcells | CCR7 | own list |
| Memory_Tcells | CD44 | own list |
| Memory_Tcells | IL7R | own list |
| Memory_Tcells | PTPRC | own list |
| Memory_Tcells | SELL | own list |
| Macrophages_M1 | CCR7 | Joyce |
| Macrophages_M1 | CD40 | Joyce |
| Macrophages_M1 | CXCL10 | Joyce |
| Macrophages_M1 | CXCL11 | Joyce |
| Macrophages_M1 | CXCL9 | Joyce |
| Macrophages_M1 | IDO1 | Joyce |
| Macrophages_M1 | IL12A | Joyce |
| Macrophages_M1 | IL12B | Joyce |
| Macrophages_M1 | IL1B | Joyce |
| Macrophages_M1 | IL23R | Joyce |
| Macrophages_M1 | IL6 | Joyce |
| Macrophages_M1 | KYNU | Joyce |
| Macrophages_M1 | MMP9 | Joyce |
| Macrophages_M1 | PTX3 | Joyce |
| Macrophages_M1 | TNF | Joyce |
| T_regs | CCR8 | own list |
| T_regs | CTLA4 | own list |
| T_regs | FOXP3 | own list |
| T_regs | ICOS | own list |
| T_regs | IL2RA | own list |
| T_regs | LAYN | own list |
| T_regs | MAGEH1 | own list |

| | | |
|---|---|---|
| T_regs | TNFRSF8 | own list |
| MDM3_Becher | CD14 | Becher |
| MDM3_Becher | CD209C | Becher |
| MDM3_Becher | CD209D | Becher |
| MDM3_Becher | CD209E | Becher |
| MDM3_Becher | CD209B | Becher |
| MDM3_Becher | CD209A | Becher |
| MDM3_Becher | CD38 | Becher |
| MDM3_Becher | FCGR1 | Becher |
| MDM3_Becher | ITGA4 | Becher |
| MDM3_Becher | GM49368 | Becher |
| MDM3_Becher | ITGAM | Becher |
| MDM3_Becher | PTPRC | Becher |
| MDM2_Becher | CD14 | Becher |
| MDM2_Becher | CD163 | Becher |
| MDM2_Becher | FCGR1 | Becher |
| MDM2_Becher | ITGA4 | Becher |
| MDM2_Becher | GM49368 | Becher |
| MDM2_Becher | ITGAM | Becher |
| MDM2_Becher | MRC1 | Becher |
| MDM2_Becher | PTPRC | Becher |
| MDM1_Becher | CD14 | Becher |
| MDM1_Becher | FCGR1 | Becher |
| MDM1_Becher | ITGA4 | Becher |
| MDM1_Becher | GM49368 | Becher |
| MDM1_Becher | ITGAM | Becher |
| MDM1_Becher | PTPRC | Becher |

| | | |
|---|---|---|
| MDM_23_patients_survival | CD14 | sorry, I forgot where this one came from but we never ended up using it |
| MDM_23_patients_survival | CD163 | sorry, I forgot where this one came from but we never ended up using it |
| MDM_23_patients_survival | FCGR1 | sorry, I forgot where this one came from but we never ended up using it |
| MDM_23_patients_survival | MRC1 | sorry, I forgot where this one came from but we never ended up using it |
| NKcells | CD160 | EPIC |
| NKcells | CLIC3 | EPIC |
| NKcells | GNPTAB | EPIC |
| NKcells | NCR1 | EPIC |
| NKcells | NKG7 | EPIC |
| NKcells | NMUR1 | EPIC |
| NKcells | S1PR5 | EPIC |
| NKcells | SH2D1B2 | EPIC |
| NKcells | SH2D1B1 | EPIC |
| MDM_Becher | CD163 | Becher |
| MDM_Becher | FCGR1 | Becher |
| MDM_Becher | ITGA4 | Becher |
| MDM_Becher | GM49368 | Becher |
| MDM_Becher | ITGAM | Becher |
| MDM_Becher | PTPRC | Becher |
| Macrophage_Venteicher | CD163 | Venteicher |

| | | |
|---|---|---|
| Macrophage_Venteicher | F13A1 | Venteicher |
| Macrophage_Venteicher | IFITM2 | Venteicher |
| Macrophage_Venteicher | IFITM6 | Venteicher |
| Macrophage_Venteicher | IFITM7 | Venteicher |
| Macrophage_Venteicher | IFITM1 | Venteicher |
| Macrophage_Venteicher | IFITM3 | Venteicher |
| Macrophage_Venteicher | IFITM1 | Venteicher |
| Macrophage_Venteicher | IFITM6 | Venteicher |
| Macrophage_Venteicher | IFITM3 | Venteicher |
| Macrophage_Venteicher | IFITM2 | Venteicher |
| Macrophage_Venteicher | IFITM7 | Venteicher |
| Macrophage_Venteicher | TAGLN2 | Venteicher |
| APC.inhibition | CD200 | Joyce |
| APC.inhibition | CD200R1 | Joyce |
| APC.inhibition | CD200R4 | Joyce |
| APC.inhibition | CD200R3 | Joyce |
| APC.inhibition | CD200R2 | Joyce |
| T.cell.activation | CD244A | Joyce |
| T.cell.activation | CD40LG | Joyce |
| T.cell.activation | CD44 | Joyce |
| T.cell.activation | CD48 | Joyce |
| T.cell.activation | CD70 | Joyce |
| T.cell.co.activation | CD27 | Joyce |
| T.cell.co.activation | CD28 | Joyce |
| T.cell.co.activation | ICOS | Joyce |

| | | |
|---|---|---|
| T.cell.co.activation | TNFRSF14 | Joyce |
| T.cell.co.activation | TNFRSF18 | Joyce |
| T.cell.co.activation | TNFRSF4 | Joyce |
| T.cell.co.activation | TNFRSF9 | Joyce |
| T.cell.co.activation | TNFSF14 | Joyce |
| T.cell.co.activation | TNFSF9 | Joyce |
| APC.T.cell.activation | CD40 | Joyce |
| APC.T.cell.activation | CD80 | Joyce |
| APC.T.cell.activation | CD86 | Joyce |
| APC.T.cell.activation | ICOSL | Joyce |
| APC.T.cell.activation | TNFSF15 | Joyce |
| APC.T.cell.activation | TNFSF18 | Joyce |
| APC.T.cell.activation | TNFSF4 | Joyce |
| CD8_Tcells | CD8A | EPIC |
| CD8_Tcells | CD8B1 | EPIC |
| CD8_Tcells | GZMA | EPIC |
| CD8_Tcells | GZMC | EPIC |
| CD8_Tcells | GZMB | EPIC |
| CD8_Tcells | GZMK | EPIC |
| CD8_Tcells | HAUS3 | EPIC |
| CD8_Tcells | JAKMIP1 | EPIC |
| CD8_Tcells | NAA16 | EPIC |
| CD8_Tcells | TSPYL1 | EPIC |
| Endothelial | CDH5 | EPIC |
| Endothelial | CLDN5 | EPIC |
| Endothelial | CLEC14A | EPIC |
| Endothelial | ECSCR | EPIC |

| | | |
|---|---|---|
| Endothelial | F2RL3 | EPIC |
| Endothelial | FLT1 | EPIC |
| Endothelial | FLT4 | EPIC |
| Endothelial | GPR182 | EPIC |
| Endothelial | GPR4 | EPIC |
| Endothelial | KDR | EPIC |
| Endothelial | MMRN1 | EPIC |
| Endothelial | MMRN2 | EPIC |
| Endothelial | MYCT1 | EPIC |
| Endothelial | PTPRB | EPIC |
| Endothelial | RHOJ | EPIC |
| Endothelial | SLCO2A1 | EPIC |
| Endothelial | SOX18 | EPIC |
| Endothelial | STAB2 | EPIC |
| Endothelial | VWF | EPIC |
| Neutrophils | CEACAM2 | EPIC |
| Neutrophils | CEACAM10 | EPIC |
| Neutrophils | CEACAM1 | EPIC |
| Neutrophils | CNTNAP3 | EPIC |
| Neutrophils | CXCR2 | EPIC |
| Neutrophils | CYP4F18 | EPIC |
| Neutrophils | FFAR2 | EPIC |
| Neutrophils | KY | EPIC |
| Neutrophils | MMP25 | EPIC |
| Neutrophils | PGLYRP1 | EPIC |
| Neutrophils | SLC12A1 | EPIC |
| Neutrophils | TAS2R144 | EPIC |
| Microglia_Venteicher | CX3CR1 | Venteicher |

| | | |
|---|---|---|
| Microglia_Venteicher | P2RY12 | Venteicher |
| Microglia_Venteicher | P2RY13 | Venteicher |
| Microglia_Venteicher | SELPLG | Venteicher |
| Microglia_Becher | CX3CR1 | Becher |
| Microglia_Becher | FCGR1 | Becher |
| Microglia_Becher | ITGA4 | Becher |
| Microglia_Becher | GM49368 | Becher |
| Microglia_Becher | ITGAM | Becher |
| Microglia_Becher | ITGAX | Becher |
| Microglia_Becher | P2RY12 | Becher |
| Microglia_Becher | PTPRC | Becher |
| Metabolic.escape | IDO1 | Klemm &Joyce |
| Metabolic.escape | IDO2 | Klemm &Joyce |
| MDM-Joyce-mouse-from-STM | ITGA4 | Joyce |
| MDM-Joyce-mouse-from-STM | JAM2 | Joyce |
| MDM-Joyce-mouse-from-STM | P2RY12 | Joyce |
| MDM-Joyce-mouse-from-STM | RUNX3 | Joyce |
| MDM-Joyce-mouse-from-STM | SALL1 | Joyce |
| MDM-Joyce-mouse-from-STM | SIGLEC1 | Joyce |
| MDM-Joyce-mouse-from-STM | TMEM119 | Joyce |
| MDM-Joyce-mouse-from-STM | VDR | Joyce |
| CD4_Treg | ACP5 | Suva |
| CD4_Treg | BATF | Suva |
| CD4_Treg | CASP1 | Suva |

| | | |
| --- | --- | --- |
| CD4_Treg | CCR8 | Suva |
| CD4_Treg | CLEC7A | Suva |
| CD4_Treg | CTLA4 | Suva |
| CD4_Treg | CTSC | Suva |
| CD4_Treg | DNPH1 | Suva |
| CD4_Treg | ENTPD1 | Suva |
| CD4_Treg | FANK1 | Suva |
| CD4_Treg | FOXP3 | Suva |
| CD4_Treg | GBP2 | Suva |
| CD4_Treg | GBP2B | Suva |
| CD4_Treg | GLRX | Suva |
| CD4_Treg | H2-DMA | Suva |
| CD4_Treg | H2-EA | Suva |
| CD4_Treg | H2-EB2 | Suva |
| CD4_Treg | ICA1 | Suva |
| CD4_Treg | ICOS | Suva |
| CD4_Treg | IKZF2 | Suva |
| CD4_Treg | IL1R1 | Suva |
| CD4_Treg | IL2RA | Suva |
| CD4_Treg | LAYN | Suva |
| CD4_Treg | MAGEH1 | Suva |
| CD4_Treg | MCM5 | Suva |
| CD4_Treg | NAMPT | Suva |
| CD4_Treg | NDFIP2 | Suva |
| CD4_Treg | PTTG1 | Suva |
| CD4_Treg | RRM2 | Suva |
| CD4_Treg | RTKN2 | Suva |
| CD4_Treg | SDC4 | Suva |
| CD4_Treg | STAM | Suva |
| CD4_Treg | STMN1 | Suva |

| | | |
|---|---|---|
| CD4_Treg | TBC1D4 | Suva |
| CD4_Treg | TIGIT | Suva |
| CD4_Treg | TNFRSF18 | Suva |
| CD4_Treg | TNFRSF4 | Suva |
| CD4_Treg | TNFRSF9 | Suva |
| CD4_Treg | TUBB5 | Suva |
| CD4_Treg | VDR | Suva |
| CD4_Cytotoxicity_Chemokine | AOAH | Suva |
| CD4_Cytotoxicity_Chemokine | CCL4 | Suva |
| CD4_Cytotoxicity_Chemokine | CCL4 | Suva |
| CD4_Cytotoxicity_Chemokine | CRTAM | Suva |
| CD4_Cytotoxicity_Chemokine | CST7 | Suva |
| CD4_Cytotoxicity_Chemokine | CTSW | Suva |
| CD4_Cytotoxicity_Chemokine | F2R | Suva |
| CD4_Cytotoxicity_Chemokine | GZMA | Suva |
| CD4_Cytotoxicity_Chemokine | GZME | Suva |
| CD4_Cytotoxicity_Chemokine | GZMN | Suva |
| CD4_Cytotoxicity_Chemokine | GZMF | Suva |
| CD4_Cytotoxicity_Chemokine | GZMD | Suva |
| CD4_Cytotoxicity_Chemokine | GZMG | Suva |
| CD4_Cytotoxicity_Chemokine | GZMK | Suva |
| CD4_Cytotoxicity_Chemokine | IL10 | Suva |
| CD4_Cytotoxicity_Chemokine | ITM2C | Suva |
| CD4_Cytotoxicity_Chemokine | NKG7 | Suva |
| CD4_Cytotoxicity_Chemokine | PDCD1 | Suva |

| | | |
|---|---|---|
| CD4_Cytotoxicity_Chemokine | PRF1 | Suva |
| CD4_Cytotoxicity_Chemokine | SLAMF7 | Suva |
| CD4_Memory | AREG | Suva |
| CD4_Memory | CCR7 | Suva |
| CD4_Memory | CD55 | Suva |
| CD4_Memory | CD55B | Suva |
| CD4_Memory | LEF1 | Suva |
| CD4_Memory | MAL | Suva |
| CD4_Memory | SELL | Suva |
| CD4_Memory | TCF7 | Suva |
| CD4_Memory | TXK | Suva |
| CD4_Stress | BAG3 | Suva |
| CD4_Stress | DNAJA4 | Suva |
| CD4_Stress | DNAJB1 | Suva |
| CD4_Stress | DNAJB4 | Suva |
| CD4_Stress | EGR1 | Suva |
| CD4_Stress | HSP90AB1 | Suva |
| CD4_Stress | HSPA1B | Suva |
| CD4_Stress | HSPA1A | Suva |
| CD4_Stress | HSPA1A | Suva |
| CD4_Stress | HSPA1B | Suva |
| CD4_Stress | HSPB1 | Suva |
| CD4_Stress | HSPD1 | Suva |
| CD4_Stress | HSPH1 | Suva |
| CD4_Stress | JUN | Suva |
| CD4_Stress | RGS2 | Suva |
| CD4_Stress | ZFAND2A | Suva |

| | | |
|---|---|---|
| CD4_Effector Memory | CAPG | Suva |
| CD4_Effector Memory | CTSH | Suva |
| CD8_Chemokine-IFNg | CCL4 | Suva |
| CD8_Chemokine-IFNg | CRTAM | Suva |
| CD8_Effector Memory | CCR7 | Suva |
| CD8_Effector Memory | GPR183 | Suva |
| CD8_Effector Memory | IL7R | Suva |
| CD8_Effector Memory | SELL | Suva |
| CD8_Interferon | CD38 | Suva |
| CD8_Interferon | MCM7 | Suva |
| CD8_Interferon | PCNA | Suva |
| CD8_Interferon | RRM2 | Suva |
| CD8_Interferon | RSAD2 | Suva |
| CD8_Interferon | STMN1 | Suva |
| CD8_Interferon | TUBB5 | Suva |
| CD8_ND | CISH | Suva |
| CD8_Cytotoxicity-NK | CLIC3 | Suva |
| CD8_Cytotoxicity-NK | CX3CR1 | Suva |
| CD8_Cytotoxicity-NK | FCGR4 | Suva |
| CD8_Cytotoxicity-NK | FCRL1 | Suva |
| CD8_Cytotoxicity-NK | GZMB | Suva |
| CD8_Cytotoxicity-NK | GZMC | Suva |

| | | |
|---|---|---|
| CD8_Cytotoxicity-NK | KLRE1 | Suva |
| CD8_Cytotoxicity-NK | KLRI1 | Suva |
| CD8_Cytotoxicity-NK | CLEC2M | Suva |
| CD8_Cytotoxicity-NK | KLRH1 | Suva |
| CD8_Cytotoxicity-NK | KLRI2 | Suva |
| CD8_Cytotoxicity-NK | KLRE1 | Suva |
| CD8_Cytotoxicity-NK | CLEC2M | Suva |
| CD8_Cytotoxicity-NK | KLRI2 | Suva |
| CD8_Cytotoxicity-NK | KLRH1 | Suva |
| CD8_Cytotoxicity-NK | KLRI1 | Suva |
| CD8_Cytotoxicity-NK | KLRH1 | Suva |
| CD8_Cytotoxicity-NK | KLRI1 | Suva |
| CD8_Cytotoxicity-NK | KLRE1 | Suva |
| CD8_Cytotoxicity-NK | CLEC2M | Suva |
| CD8_Cytotoxicity-NK | KLRI2 | Suva |
| CD8_Cytotoxicity-NK | KLRD1 | Suva |
| CD8_Cytotoxicity-NK | PLAC8 | Suva |
| CD8_Cytotoxicity-NK | S1PR5 | Suva |
| CD8_Cytotoxicity-NK | SPON2 | Suva |
| HighNK | CX3CR1 | Suva |
| HighNK | FCGR4 | Suva |
| HighNK | FCRL1 | Suva |
| HighNK | FGR | Suva |
| HighNK | GZMB | Suva |
| HighNK | GZMC | Suva |
| HighNK | GM49368 | Suva |
| HighNK | ITGAM | Suva |
| HighNK | KLRB1B | Suva |
| HighNK | GM44511 | Suva |

| | | |
|---|---|---|
| HighNK | KLRB1A | Suva |
| HighNK | KLRB1 | Suva |
| HighNK | KLRB1C | Suva |
| HighNK | KLRB1F | Suva |
| HighNK | KLRE1 | Suva |
| HighNK | KLRI1 | Suva |
| HighNK | CLEC2M | Suva |
| HighNK | KLRH1 | Suva |
| HighNK | KLRI2 | Suva |
| HighNK | KLRE1 | Suva |
| HighNK | CLEC2M | Suva |
| HighNK | KLRI2 | Suva |
| HighNK | KLRH1 | Suva |
| HighNK | KLRI1 | Suva |
| HighNK | KLRH1 | Suva |
| HighNK | KLRI1 | Suva |
| HighNK | KLRE1 | Suva |
| HighNK | CLEC2M | Suva |
| HighNK | KLRI2 | Suva |
| HighNK | KLRD1 | Suva |
| HighNK | LILRA5 | Suva |
| HighNK | GM15922 | Suva |
| HighNK | PIRA2 | Suva |
| HighNK | LILRA6 | Suva |
| HighNK | GM14548 | Suva |
| HighNK | GM15448 | Suva |
| HighNK | PIRB | Suva |
| HighNK | OSBPL5 | Suva |
| HighNK | PLAC8 | Suva |
| HighNK | PRSS23 | Suva |

| | | |
|---|---|---|
| HighNK | S1PR5 | Suva |
| HighNK | SPON2 | Suva |
| HighNK | TTC38 | Suva |
| HighNK | TYROBP | Suva |
| CD8_Stress | DNAJA4 | Suva |
| CD8_Stress | DNAJB1 | Suva |
| CD8_Stress | DNAJB4 | Suva |
| CD8_Stress | HSP90AB1 | Suva |
| CD8_Stress | HSPA1B | Suva |
| CD8_Stress | HSPA1A | Suva |
| CD8_Stress | HSPA1A | Suva |
| CD8_Stress | HSPA1B | Suva |
| CD8_Stress | HSPB1 | Suva |
| CD8_Stress | HSPD1 | Suva |
| CD8_Stress | HSPH1 | Suva |
| CD8_Stress | RGS2 | Suva |
| CD8_Stress | ZFAND2A | Suva |
| CD4_Interferon | IFI44L | Suva |
| CD4_Interferon | IFIT3B | Suva |
| CD4_Interferon | IFIT3 | Suva |
| CD4_Interferon | ISG15 | Suva |
| CD4_Interferon | MX1 | Suva |
| CD4_Interferon | MX2 | Suva |
| CD4_Interferon | OAS1G | Suva |
| CD4_Interferon | OAS1C | Suva |
| CD4_Interferon | OAS1F | Suva |
| CD4_Interferon | OAS1A | Suva |
| CD4_Interferon | OAS1B | Suva |

| | | |
| --- | --- | --- |
| CD4_Interferon | OAS1H | Suva |
| CD4_Interferon | OAS1D | Suva |
| CD4_Interferon | OAS1E | Suva |
| CD4_Interferon | OAS3 | Suva |
| CD4_Interferon | OASL1 | Suva |
| CD4_Interferon | PLSCR1 | Suva |
| CD4_Interferon | 1700057G04RIK | Suva |
| CD4_Interferon | PLSCR2 | Suva |
| CD4_Interferon | RSAD2 | Suva |
| CD4_Interferon | STAT1 | Suva |
| CD4_Interferon | USP18 | Suva |

Table S7: Signatures of gene expression programs investigated in the spatial transcriptomics data.

| TiME | Neuro | Quiescence upregulated | Quiescence downregulated | Immune checkpoint blockade | IFN gamma response | Mesenchymal |
| --- | --- | --- | --- | --- | --- | --- |
| 1700109H08Rik | 1500035N22Rik | Cflar | Ncapd2 | Jun | Raf1 | Vim |
| 2510017J16Rik | 1700001L19Rik | CalcoCo1 | Ptbp1 | Klrc1 | Ptpn6 | Foxc2 |
| 4930430E12Rik | 1700003E16Rik | Ypel3 | Mphosph9 | Klrd1 | Ifngr1 | Snai1 |
| 5830473C10Rik | 1700003M07Rik | Cst3 | Nucks1 | Vav1 | Camk2g | Snai2 |
| 9230104L09Rik | 1700014D04Rik | Serinc1 | Tcof1 | Syk | Prkcd | Twist1 |
| Acap1 | 1700023F06Rik | Clip4 | Sart3 | Tnfrsf1b | Ifngr2 | Fn1 |
| Adamts16 | 1700028K03Rik | Pcyox1 | Snrpa | Nfatc1 | Ptpn2 | Itgb6 |
| Akap9 | 1700030C14Rik | Tmem59 | Kif22 | Lck | Camk2a | Mmp2 |
| Anapc4 | 1700056N10Rik | Rgs2 | Hsp90aa1 | Il12rb1 | Jak2 | Mmp3 |
| Ankib1 | 2010300C02Rik | Ypel5 | Wbp11 | Ifng | Sumo1 | Mmp9 |
| Apol9a | 2210406O10Rik | Cd63 | Cad | Cd8a | Ybx1 | Sox10 |
| Areg | 2310030G06Rik | Kiaa1109 | Sf3b2 | Eomes | Pias1 | Zeb1 |
| Arhgap8 | 2310074N15Rik | Cdh13 | Khsrp | Cxcl9 | Socs1 | Zeb2 |
| Atp6v0d2 | 2610028E06Rik | Gsn | Wdr76 | Tbx21 | Socs3 | Twist2 |
| Bcl2l14 | 2810032G03Rik | Mr1 | Nup188 | Gzma | Camk2d | |

| | | | | | |
|---|---|---|---|---|---|
| Blk | 2900011O08Rik | Cyb5r1 | Hsp90ab1 | Gzmb | Ifng |
| Btc | 2900052N01Rik | Azgp1 | Hnrnpm | Prf1 | Camk2b |
| Btla | 2900055J20Rik | Zfyve1 | Smarcb1 | Ncr1 | Mapk3 |
| C3 | 2900072N19Rik | Dmxl1 | Pnn | | Mapk1 |
| Ccl22 | 2900079G21Rik | Eps8l2 | Rbbp7 | | |
| Ccr2 | 3110035E14Rik | Pttg1ip | Nprl3 | | |
| Ccr7 | 4430402I18Rik | Mir22hg | Usp10 | | |
| Cd19 | 4930458D05Rik | Psap | Sgta | | |
| Cd2 | 4930479D17Rik | Golga8b | Mrpl4 | | |
| Cd28 | 4930539E08Rik | Neat1 | Psmd3 | | |
| Cd40 | 4931440F15Rik | Txnip | Kpnb1 | | |
| Cd5 | 4933412O06Rik | | Cbx1 | | |
| Cd5l | 5330413P13Rik | | Lrrc59 | | |
| Cd79a | 5330417C22Rik | | Tmem97 | | |
| Cdk14 | 6030419C18Rik | | Nsd2 | | |
| Cdk6 | 6430548M08Rik | | Prpf19 | | |
| Cep135 | 6430573F11Rik | | Ptges3 | | |
| Chic2 | 6430584L05Rik | | Cpsf6 | | |

| | | | |
|---|---|---|---|
| Cldn12 | 6530403H02Rik | | Srsf3 |
| Clec4d | 6820408C15Rik | | Tcerg1 |
| Clec4e | 8430408G22Rik | | Smc4 |
| Clec9a | 9330102E08Rik | | Eif4g1 |
| Cma1 | 9330111N05Rik | | Zfp142 |
| Cmah | 9430085M18Rik | | Msh6 |
| Cntd1 | A230005M16Rik | | Mrpl37 |
| Cpa3 | A230006K03Rik | | Sfpq |
| Ctla4 | A2ml1 | | Stmn1 |
| Ctsw | A330015K06Rik | | Arid1a |
| Cxcl1 | A330041J22Rik | | Proser1 |
| Cxcl10 | A330048O09Rik | | Ddx39a |
| Cxcr3 | A330094K24Rik | | Exosc9 |
| Cxcr5 | A730009L09Rik | | Usp22 |
| Cytip | A730036I17Rik | | Dek |
| Dbf4 | A730085K08Rik | | Dut |
| Dck | A830009L08Rik | | Ilf3 |
| Dhx15 | A830010M20Rik | | Dnmt1 |

| | | | |
|---|---|---|---|
| Dmc1 | A830018L16Rik | | Nasp |
| Espnl | A830036E02Rik | | Srrm1 |
| Fam111a | A930012L18Rik | | Gnl2 |
| Fam133b | Aadat | | Rnf138 |
| Fcmr | Aass | | Srsf1 |
| Fcrl5 | Aatk | | Tra2b |
| Fcrla | AB041806 | | Smpd4 |
| Foxn4 | Abat | | Anp32b |
| Foxp3 | Abca8b | | Hmga1 |
| Fzd1 | Abhd3 | | Mdc1 |
| G3bp2 | Abi3bp | | Hadh |
| Gatad1 | Ablim2 | | Arhgdia |
| Gimap3 | Ablim3 | | Prcc |
| Gimap4 | AC114585.1 | | Hdgf |
| Gimap7 | AC125351.1 | | Sf3b4 |
| Glycam1 | Acer2 | | Ubap2l |
| Gm13546 | Ache | | Ilf2 |
| Gm26582 | Acot11 | | Parp1 |
| Gm28523 | Acot5 | | Lbr |
| Gm45587 | Acr | | Cnot9 |
| Gm9958 | Acsm5 | | Pprc1 |
| Gpnmb | Acta1 | | Ssrp1 |
| Gpr132 | Actn2 | | Cct5 |
| Gtpbp10 | Actrt3 | | Dlat |
| Gzmc | Acvr1c | | Hnrnpu |
| H2-Eb2 | Adam11 | | Larp1 |
| Hist1h4j | Adamts2 | | Scaf4 |

| | | | |
|---|---|---|---|
| Hsh2d | Adamts3 | | Rrp1b |
| Icos | Adamtsl5 | | Rrp1 |
| Ifi203 | Adap1 | | Chchd4 |
| Ifi205 | Adarb2 | | Gmps |
| Ighm | Adcy1 | | Rfc4 |
| Iglc3 | Adcy2 | | Slbp |
| Il18r1 | Adcy5 | | Psip1 |
| Il18rap | Adcy9 | | Hnrnpk |
| Il1rl1 | Adgra1 | | Ska3 |
| Il27ra | Adgrb2 | | Dis3l |
| Il2ra | Adora1 | | Usp39 |
| Il2rb | Adora2a | | Gps1 |
| Il7r | Adora2b | | Pa2g4 |
| Il9r | Adra2c | | Hcfc1 |
| Irf4 | Adrb3 | | Slc19a1 |
| Irx2 | Agap2 | | Etv4 |
| Klrk1 | Agbl2 | | Rad23a |
| Kmo | Agbl4 | | Dctpp1 |
| Krit1 | Agmat | | Rcc1 |
| Kynu | Ahcyl2 | | Ewsr1 |
| Lat | AI115009 | | Alyref |
| Lilr4b | AI593442 | | Ptma |
| Ltb | Aifm3 | | Hmgb1 |
| Ly6c2 | Ajap1 | | Pom121 |
| Mcoln2 | Ak5 | | Mcmbp |
| Mcpt1 | Akain1 | | Tead4 |
| Mcpt2 | Akap5 | | Champ1 |
| Mcpt4 | Alcam | | Top1 |
| Mefv | Aldh1a2 | | Prrc2a |

| | | | |
|---|---|---|---|
| Mmp25 | Aldh3a1 | | Rbm14 |
| Ms4a1 | Aldoa | | Uhrf1 |
| Ms4a14 | Aldoc | | |
| Ms4a4b | Alox12b | | |
| Ms4a4c | Alox8 | | |
| Ms4a7 | Aloxe3 | | |
| Msr1 | Amn | | |
| Mterf1a | Ank1 | | |
| Mterf1b | Ank3 | | |
| Mthfd2l | Ankdd1a | | |
| Napsa | Ankfn1 | | |
| Nfxl1 | Ankk1 | | |
| Nup54 | Ankrd2 | | |
| P2ry10 | Ankrd33b | | |
| Pex1 | Ankrd34a | | |
| Pi4k2b | Ankrd34c | | |
| Pkp3 | Ankrd35 | | |
| Plac8 | Ankrd45 | | |
| Plbd1 | Ankrd55 | | |
| Ptprcap | Ankrd63 | | |
| Ptx3 | Anks1b | | |
| Rab19 | Ano3 | | |
| Rasl11b | Ano4 | | |
| Rbm48 | Ano5 | | |
| Rchy1 | Aox3 | | |
| Rgs1 | Ap1m2 | | |
| Scin | Aplp1 | | |
| Sdad1 | Apol8 | | |
| Sell | Ar | | |

| | |
|---|---|
| Sepsecs | Arc |
| Serpina3g | Arf3 |
| Sh2d1a | Arfgef3 |
| Siglecg | Arhgap26 |
| Slain2 | Arhgap44 |
| Slfn1 | Arhgef28 |
| Sp8 | Arhgef33 |
| Spib | Arhgef9 |
| Spink2 | Arpp21 |
| Spn | Arxes1 |
| Syce2 | Asb11 |
| Tespa1 | Asgr1 |
| Tfec | Asic4 |
| Tnfrsf9 | Aspa |
| Tpsb2 | Atg9b |
| Trac | Atoh7 |
| Ubd | Atp13a4 |
| Uso1 | Atp1a3 |
| Xlr4a | Atp1b1 |
| Zc3h12d | Atp2b1 |
| Zcchc4 | Atp2b2 |
| | Atp2b3 |
| | Atp2b4 |
| | Atp6ap1l |
| | Atp6v1g2 |
| | Atp8a1 |
| | Atp8a2 |
| | Atxn1 |
| | AU023762 |

| | |
|---|---|
| | AW495222 |
| | AW551984 |
| | B230209E15Rik |
| | B230217O12Rik |
| | B230334C09Rik |
| | B3galt2 |
| | B3gnt2 |
| | Baalc |
| | Baiap2 |
| | Baiap3 |
| | Barx2 |
| | BC030500 |
| | BC067074 |
| | Bcl11b |
| | Bean1 |
| | Bend6 |
| | Bhlha9 |
| | Bmp2 |
| | Bmp3 |
| | Bmp6 |
| | Bmp7 |
| | Brdt |
| | Brinp1 |
| | Btbd16 |
| | Bves |
| | C030014I23Rik |

| | |
|---|---|
| | C030018K13Rik |
| | C130026L21Rik |
| | C130060K24Rik |
| | C1ql3 |
| | C1qtnf4 |
| | C230004F18Rik |
| | C230014O12Rik |
| | C2cd4c |
| | C330011M18Rik |
| | C78197 |
| | Cabcoco1 |
| | Cabp1 |
| | Cabyr |
| | Cacna1a |
| | Cacna1d |
| | Cacna1e |
| | Cacna1i |
| | Cacna2d1 |
| | Cacna2d2 |
| | Cacna2d3 |
| | Cacna2d4 |
| | Cacnb1 |
| | Cacnb2 |
| | Cacnb4 |
| | Cacng3 |

| | |
|---|---|
| | Cacng8 |
| | Cadm2 |
| | Cadps2 |
| | Calb1 |
| | Caln1 |
| | Caly |
| | Camk1d |
| | Camk1g |
| | Camk2a |
| | Camk2b |
| | Camk2n1 |
| | Camk4 |
| | Camkk1 |
| | Camkv |
| | Car10 |
| | Car11 |
| | Car12 |
| | Car2 |
| | Car7 |
| | Car8 |
| | Carlr |
| | Cartpt |
| | Cbarp |
| | Cbln2 |
| | Cbln4 |
| | Ccdc110 |
| | Ccdc129 |
| | Ccdc148 |
| | Ccdc184 |
| | Ccdc187 |

| | |
|---|---|
| | Ccdc42 |
| | Ccdc74a |
| | Ccdc85a |
| | Ccdc87 |
| | Cck |
| | Cckbr |
| | Ccl27a |
| | Ccno |
| | Cd163 |
| | Cd164l2 |
| | Cd209f |
| | Cdh12 |
| | Cdh15 |
| | Cdh18 |
| | Cdh19 |
| | Cdh22 |
| | Cdh23 |
| | Cdh7 |
| | Cdh8 |
| | Cdh9 |
| | Cdk18 |
| | Cdk5r2 |
| | Cdkl1 |
| | Cdkl4 |
| | Cdkl5 |
| | Cds1 |
| | Cemip |
| | Cend1 |
| | Cep126 |
| | Cfap45 |

| | |
|---|---|
| | Cfap65 |
| | Cfap99 |
| | Cgref1 |
| | Chat |
| | Chchd10 |
| | Chd5 |
| | Chdh |
| | Chia1 |
| | Chn1 |
| | Chrm1 |
| | Chrm2 |
| | Chrm3 |
| | Chrm4 |
| | Chrna4 |
| | Chrna7 |
| | Chrnb3 |
| | Chrnb4 |
| | Chst1 |
| | Chst15 |
| | Chst2 |
| | Chst9 |
| | Chsy3 |
| | Cited4 |
| | Ckmt1 |
| | Cldn10 |
| | Cldn11 |
| | Cldn14 |
| | Clec18a |
| | Clec2l |
| | Clmn |

| | |
|---|---|
| | Clstn2 |
| | Clstn3 |
| | Clvs2 |
| | Cmbl |
| | Cmtm5 |
| | Cmya5 |
| | Cnga4 |
| | Cnih2 |
| | Cnih3 |
| | Cnksr2 |
| | Cnnm1 |
| | Cnp |
| | Cnr1 |
| | Cntn3 |
| | Cntn4 |
| | Cntn5 |
| | Cntn6 |
| | Cntnap1 |
| | Cntnap2 |
| | Cntnap3 |
| | Cntnap5b |
| | Cntnap5c |
| | Cobl |
| | Col10a1 |
| | Col13a1 |
| | Col19a1 |
| | Col6a1 |
| | Col6a2 |
| | Coro6 |

| | |
|---|---|
| | Cplx1 |
| | Cplx2 |
| | Cplx3 |
| | Cpne5 |
| | Cpne6 |
| | Cpne7 |
| | Creg2 |
| | Crh |
| | Crhbp |
| | Crhr1 |
| | Crispld1 |
| | Crtac1 |
| | Crybb1 |
| | Crybg2 |
| | Crym |
| | Csgalnact1 |
| | Csmd1 |
| | Csmd3 |
| | Cspg5 |
| | Csrnp3 |
| | Cst6 |
| | Ctnna3 |
| | Ctxn2 |
| | Cux2 |
| | Cx3cl1 |
| | Cxcl14 |
| | Cyb561 |
| | Cyfip2 |
| | Cygb |
| | Cyp2j12 |

| | |
|---|---|
| | Cyp2s1 |
| | Cyp46a1 |
| | Cyp4f15 |
| | Cyp4x1 |
| | Cyr61 |
| | Cystm1 |
| | D130043K22Rik |
| | D330050G23Rik |
| | D430036J16Rik |
| | D7Ertd443e |
| | D830036C21Rik |
| | D930019O06Rik |
| | D930048N14Rik |
| | Daam2 |
| | Dact2 |
| | Dagla |
| | Dazl |
| | Dbndd2 |
| | Dbpht2 |
| | Dcaf12l1 |
| | Dclk3 |
| | Dcst1 |
| | Ddn |
| | Dgat2 |
| | Dgkh |
| | Diras1 |

| | |
|---|---|
| | Diras2 |
| | Disp2 |
| | Dkk3 |
| | Dkkl1 |
| | Dlg2 |
| | Dlg4 |
| | Dlgap2 |
| | Dlk1 |
| | Dmkn |
| | Dmrtc1a |
| | Dmtn |
| | Dnajb3 |
| | Dnajc15 |
| | Dnajc6 |
| | Dnm1 |
| | Dnm3 |
| | Doc2a |
| | Doc2b |
| | Dock3 |
| | Dok6 |
| | Dpp10 |
| | Dpy19l2 |
| | Drc1 |
| | Drd1 |
| | Dsg1c |
| | Dusp14 |
| | Dusp15 |
| | Dusp22 |
| | Dusp27 |
| | Dusp3 |

| | |
|---|---|
| | Dydc2 |
| | Dzank1 |
| | E030013I19Rik |
| | E230025N22Rik |
| | Ecel1 |
| | Eef1a2 |
| | Efcab6 |
| | Efcc1 |
| | Efemp1 |
| | Efhc2 |
| | Efna3 |
| | Efnb2 |
| | Egr3 |
| | Egr4 |
| | Ehd3 |
| | Elfn2 |
| | Elmod1 |
| | Emid1 |
| | Emx1 |
| | Endod1 |
| | Eno2 |
| | Eno4 |
| | Enpp2 |
| | Enpp6 |
| | Entpd3 |
| | Epb41l1 |
| | Epha10 |
| | Epha6 |

| | |
|---|---|
| | Epha7 |
| | Epha8 |
| | Ephb6 |
| | Ephx2 |
| | Ephx4 |
| | Epor |
| | Epyc |
| | Erich3 |
| | Ermn |
| | Esrrg |
| | Etl4 |
| | Etnppl |
| | Eva1a |
| | Eva1c |
| | Evpl |
| | Exph5 |
| | Extl1 |
| | Eya1 |
| | F12 |
| | Fa2h |
| | Fabp3 |
| | Fads6 |
| | Faim2 |
| | Fam107a |
| | Fam110b |
| | Fam131a |
| | Fam131c |
| | Fam135b |
| | Fam155a |

| | |
|---|---|
| | Fam163a |
| | Fam163b |
| | Fam169a |
| | Fam186b |
| | Fam189a1 |
| | Fam196a |
| | Fam19a1 |
| | Fam19a2 |
| | Fam205c |
| | Fam213a |
| | Fam213b |
| | Fam241b |
| | Fam26e |
| | Fam43b |
| | Fam81a |
| | Fam84a |
| | Fank1 |
| | Fbxl16 |
| | Fbxl2 |
| | Fbxl21 |
| | Fbxo16 |
| | Fbxo2 |
| | Fbxo41 |
| | Fbxw15 |
| | Fgf1 |
| | Fgf11 |
| | Fgf12 |
| | Fgf14 |
| | Fgf22 |

| | |
|---|---|
| | Fgf3 |
| | Fgf7 |
| | Fgf9 |
| | Fhad1 |
| | Fibcd1 |
| | Flrt1 |
| | Fmnl1 |
| | Fmo2 |
| | Fn3k |
| | Fndc5 |
| | Folh1 |
| | Fosb |
| | Frmpd1 |
| | Frmpd4 |
| | Frrs1l |
| | Fxyd7 |
| | Fzd2 |
| | Gabarapl1 |
| | Gabra1 |
| | Gabra2 |
| | Gabra3 |
| | Gabra4 |
| | Gabra5 |
| | Gabrb1 |
| | Gabrb2 |
| | Gabrd |
| | Gabre |
| | Gabrg1 |
| | Gabrg2 |
| | Gabrg3 |

| | |
|---|---|
| | Gad2 |
| | Gadl1 |
| | Gal3st1 |
| | Galnt13 |
| | Galnt17 |
| | Galnt6 |
| | Galnt9 |
| | Galntl6 |
| | Galt |
| | Gbx1 |
| | Gda |
| | Gdf10 |
| | Gdnf |
| | Gfod1 |
| | Gfra2 |
| | Gfra4 |
| | Gipc2 |
| | Gja1 |
| | Gjb2 |
| | Gjb6 |
| | Gjc2 |
| | Gjc3 |
| | Gli3 |
| | Glp2r |
| | Glra3 |
| | Glrb |
| | Gls2 |
| | Glt8d2 |
| | Glyctk |
| | Gm10010 |

| | |
|---|---|
| | Gm10118 |
| | Gm10419 |
| | Gm10635 |
| | Gm10643 |
| | Gm10706 |
| | Gm10710 |
| | Gm10754 |
| | Gm11549 |
| | Gm11627 |
| | Gm11767 |
| | Gm12349 |
| | Gm12371 |
| | Gm12530 |
| | Gm12576 |
| | Gm12709 |
| | Gm13031 |
| | Gm13111 |
| | Gm13530 |
| | Gm13713 |
| | Gm14291 |
| | Gm15337 |
| | Gm15477 |
| | Gm15624 |
| | Gm15631 |
| | Gm15721 |
| | Gm15728 |

| | |
|---|---|
| | Gm16287 |
| | Gm16299 |
| | Gm16339 |
| | Gm16485 |
| | Gm17276 |
| | Gm17322 |
| | Gm17509 |
| | Gm19410 |
| | Gm20063 |
| | Gm20383 |
| | Gm2155 |
| | Gm2464 |
| | Gm26580 |
| | Gm26588 |
| | Gm26645 |
| | Gm26673 |
| | Gm26721 |
| | Gm26747 |
| | Gm26781 |
| | Gm26805 |
| | Gm26894 |
| | Gm27032 |
| | Gm2824 |
| | Gm28578 |
| | Gm28905 |
| | Gm28928 |

| | |
|---|---|
| | Gm29100 |
| | Gm29593 |
| | Gm29595 |
| | Gm30648 |
| | Gm31305 |
| | Gm31518 |
| | Gm31614 |
| | Gm32200 |
| | Gm32926 |
| | Gm33651 |
| | Gm35161 |
| | Gm35394 |
| | Gm35608 |
| | Gm36251 |
| | Gm36737 |
| | Gm36757 |
| | Gm3693 |
| | Gm37459 |
| | Gm38413 |
| | Gm38562 |
| | Gm39043 |
| | Gm39822 |
| | Gm40493 |
| | Gm40518 |
| | Gm4211 |
| | Gm42372 |

| | |
|---|---|
| | Gm42517 |
| | Gm42518 |
| | Gm42756 |
| | Gm42902 |
| | Gm43674 |
| | Gm44210 |
| | Gm44644 |
| | Gm44696 |
| | Gm45159 |
| | Gm45353 |
| | Gm45441 |
| | Gm45447 |
| | Gm45470 |
| | Gm45495 |
| | Gm45533 |
| | Gm45606 |
| | Gm45623 |
| | Gm45790 |
| | Gm45869 |
| | Gm5148 |
| | Gm5784 |
| | Gm7361 |
| | Gm765 |
| | Gm7854 |
| | Gm8281 |
| | Gm9866 |
| | Gm9946 |

| | |
|---|---|
| | Gm996 |
| | Gm9962 |
| | Gnal |
| | Gnaz |
| | Gng13 |
| | Gng3 |
| | Gng7 |
| | Golga7b |
| | Gp1bb |
| | Gpc3 |
| | Gpc4 |
| | Gpc5 |
| | Gpr12 |
| | Gpr139 |
| | Gpr149 |
| | Gpr150 |
| | Gpr151 |
| | Gpr155 |
| | Gpr158 |
| | Gpr176 |
| | Gpr22 |
| | Gpr26 |
| | Gpr27 |
| | Gpr3 |
| | Gpr37 |
| | Gpr6 |
| | Gpr61 |
| | Gpr83 |
| | Gpr88 |
| | Gprin3 |

| | |
|---|---|
| | Gpx6 |
| | Gpx8 |
| | Grb10 |
| | Grb7 |
| | Grem2 |
| | Gria3 |
| | Grid1 |
| | Grik3 |
| | Grin1 |
| | Grin2a |
| | Grin2b |
| | Grin2c |
| | Grip2 |
| | Grm1 |
| | Grm2 |
| | Grm3 |
| | Grm4 |
| | Grm5 |
| | Grm7 |
| | Grm8 |
| | Grp |
| | Grpr |
| | Gsg1l |
| | Gsn |
| | Gucy2g |
| | Habp4 |
| | Hapln1 |
| | Hcn1 |
| | Hcrtr1 |
| | Hcrtr2 |

| | |
|---|---|
| | Hdac11 |
| | Hecw1 |
| | Hecw2 |
| | Henmt1 |
| | Heph |
| | Hgf |
| | Hhatl |
| | Hhip |
| | Hhipl1 |
| | Hipk4 |
| | Hivep2 |
| | Hmgcll1 |
| | Hnf1b |
| | Hnmt |
| | Homer1 |
| | Hook1 |
| | Hpca |
| | Hpcal4 |
| | Hrasls |
| | Hrh1 |
| | Hrh2 |
| | Hrh3 |
| | Hs3st2 |
| | Hs3st4 |
| | Hs6st2 |
| | Hs6st3 |
| | Hspa12a |
| | Htr1a |
| | Htr1b |
| | Htr1d |

| | |
|---|---|
| | Htr1f |
| | Htr2a |
| | Htr2c |
| | Htr4 |
| | Htr5a |
| | Ica1l |
| | Icam5 |
| | Ido1 |
| | Igfbp6 |
| | Igfn1 |
| | Igsf9b |
| | Il12a |
| | Il1rap |
| | Il1rapl1 |
| | Il1rapl2 |
| | Il33 |
| | Il34 |
| | Impg1 |
| | Inf2 |
| | Inha |
| | Inhba |
| | Inmt |
| | Inpp5j |
| | Insc |
| | Ipcef1 |
| | Iqsec2 |
| | Iqsec3 |
| | Islr2 |
| | Itga11 |
| | Itih2 |

| | |
|---|---|
| | Itpka |
| | Itpr1 |
| | Jade2 |
| | Jakmip1 |
| | Jakmip3 |
| | Jph3 |
| | Jph4 |
| | Jsrp1 |
| | Kalrn |
| | Kazn |
| | Kcna1 |
| | Kcna4 |
| | Kcnab1 |
| | Kcnab2 |
| | Kcnb1 |
| | Kcnc2 |
| | Kcnc4 |
| | Kcnd2 |
| | Kcnf1 |
| | Kcng1 |
| | Kcng3 |
| | Kcnh1 |
| | Kcnh3 |
| | Kcnh5 |
| | Kcnip2 |
| | Kcnip4 |
| | Kcnj11 |
| | Kcnj12 |
| | Kcnj14 |
| | Kcnj3 |

| | |
|---|---|
| | Kcnj4 |
| | Kcnj6 |
| | Kcnj9 |
| | Kcnk1 |
| | Kcnk12 |
| | Kcnk3 |
| | Kcnk4 |
| | Kcnk9 |
| | Kcnma1 |
| | Kcnn3 |
| | Kcnq2 |
| | Kcnq3 |
| | Kcnq5 |
| | Kcns2 |
| | Kcnt1 |
| | Kcnv1 |
| | Kctd16 |
| | Kctd8 |
| | Kif17 |
| | Kif27 |
| | Kif5a |
| | Kifc2 |
| | Kirrel2 |
| | Kirrel3 |
| | Kiss1r |
| | Klhdc7a |
| | Klhdc7b |
| | Klhdc9 |
| | Klhl1 |
| | Klhl3 |

| | |
|---|---|
| | Klhl33 |
| | Klk9 |
| | Kndc1 |
| | Kremen2 |
| | Krt12 |
| | Krt20 |
| | Krt222 |
| | Krt77 |
| | Krt9 |
| | Ksr2 |
| | L1cam |
| | L3mbtl1 |
| | Lamc2 |
| | Lamp5 |
| | Larp6 |
| | Lctl |
| | Ldb2 |
| | Ldb3 |
| | Ldhb |
| | Ldoc1 |
| | Lgi1 |
| | Lgi2 |
| | Lgi3 |
| | Lgi4 |
| | Lhcgr |
| | Lhx6 |
| | Lhx8 |
| | Lin28b |
| | Lin7a |
| | Lin7b |

| | |
|---|---|
| | Lingo2 |
| | Lingo3 |
| | Lipg |
| | Lix1 |
| | Lmo7 |
| | Lor |
| | Lpcat4 |
| | Lrfn2 |
| | Lrfn5 |
| | Lrp1b |
| | Lrp8os2 |
| | Lrrc10b |
| | Lrrc38 |
| | Lrrc3b |
| | Lrrc55 |
| | Lrrc6 |
| | Lrrc7 |
| | Lrrc73 |
| | Lrriq1 |
| | Lrrk2 |
| | Lrrn2 |
| | Lrrtm1 |
| | Lrrtm3 |
| | Lrrtm4 |
| | Lrtm2 |
| | Lsamp |
| | Ltk |
| | Luzp2 |
| | Ly6g6e |
| | Lynx1 |

| | |
|---|---|
| | Lypd1 |
| | Lypd6b |
| | Lzts3 |
| | Mag |
| | Mak |
| | Mal |
| | Mal2 |
| | Map1a |
| | Map3k19 |
| | Map3k21 |
| | Map3k5 |
| | Map6d1 |
| | Map7 |
| | Mapk10 |
| | Mapre3 |
| | March4 |
| | Mas1 |
| | Matk |
| | Mbp |
| | Mc4r |
| | Mcf2 |
| | Mchr1 |
| | Mcidas |
| | Mctp1 |
| | Me3 |
| | Medag |
| | Mef2c |
| | Meg3 |
| | Mei1 |
| | Meltf |

| | |
|---|---|
| | Mettl11b |
| | Mfap3l |
| | Mfsd13a |
| | Mgat4c |
| | Mgll |
| | Mgst3 |
| | Mical2 |
| | Mid2 |
| | Mindy4b-ps |
| | Mirg |
| | Mkl2 |
| | Mlip |
| | Mmd |
| | Mme |
| | Mmel1 |
| | Mmp17 |
| | Mmp9 |
| | Mobp |
| | Mog |
| | Morc2b |
| | Mpp2 |
| | Mpped1 |
| | Mpv17l |
| | Mrap2 |
| | Mroh5 |
| | Msln |
| | Mstn |
| | mt-Nd3 |
| | Mt3 |
| | Mtmr7 |

| | |
|---|---|
| | Mtus2 |
| | Muc3a |
| | Musk |
| | Myadml2 |
| | Mybpc1 |
| | Myh1 |
| | Myh15 |
| | Myh2 |
| | Myh7 |
| | Myh7b |
| | Myh8 |
| | Mymk |
| | Myo16 |
| | Myo5b |
| | Myo5c |
| | Myoc |
| | Mypn |
| | Myrf |
| | Myt1l |
| | Nacc2 |
| | Nalcn |
| | Nap1l2 |
| | Nap1l3 |
| | Napb |
| | Nat1 |
| | Nat8 |
| | Nat8f4 |
| | Nat8f5 |
| | Nat8l |
| | Nav3 |

| | |
|---|---|
| | Ncam2 |
| | Ncdn |
| | Ncs1 |
| | Ndrg4 |
| | Ndst4 |
| | Necab1 |
| | Necab2 |
| | Necab3 |
| | Nefh |
| | Nefl |
| | Nefm |
| | Negr1 |
| | Nek10 |
| | Nell1 |
| | Neu2 |
| | Neurl1a |
| | Neurod2 |
| | Nexn |
| | Nfasc |
| | Ngef |
| | Ngfr |
| | Nhsl2 |
| | Nipal2 |
| | Nipal3 |
| | Nipal4 |
| | Nkain2 |
| | Nkx2-1 |
| | Nkx2-2os |
| | Nkx3-1 |
| | Nkx6-2 |

| | |
|---|---|
| | Nlrp10 |
| | Nlrp6 |
| | Nme5 |
| | Nos1 |
| | Nos1ap |
| | Nov |
| | Npas2 |
| | Npas4 |
| | Nphs1 |
| | Npr3 |
| | Npsr1 |
| | Nptx1 |
| | Nptxr |
| | Npy |
| | Npy1r |
| | Npy5r |
| | Nqo1 |
| | Nrg2 |
| | Nrg3 |
| | Nrgn |
| | Nrn1 |
| | Nrsn1 |
| | Nrsn2 |
| | Nsf |
| | Nsun7 |
| | Nt5c1a |
| | Ntm |
| | Ntn5 |
| | Ntng1 |
| | Ntrk1 |

| | |
|---|---|
| | Ntsr1 |
| | Nudt11 |
| | Nwd2 |
| | Nxf7 |
| | Nxph2 |
| | Nxph3 |
| | Nyap2 |
| | Oaf |
| | Obscn |
| | Olfm1 |
| | Olfm3 |
| | Olfml1 |
| | Olfr1393 |
| | Olfr316 |
| | Opalin |
| | Opcml |
| | Oprd1 |
| | Oprl1 |
| | Oprm1 |
| | Orai2 |
| | Osbp2 |
| | Osbpl1a |
| | Oscar |
| | Osr1 |
| | Otof |
| | Otud7a |
| | Ovol2 |
| | P2rx6 |
| | P2ry12 |
| | Pacrg |

| | |
|---|---|
| | Pacsin1 |
| | Pak6 |
| | Pak7 |
| | Palm2 |
| | Panct2 |
| | Panx2 |
| | Papln |
| | Paqr9 |
| | Pcdh10 |
| | Pcdh11x |
| | Pcdh7 |
| | Pcdh9 |
| | Pcdha3 |
| | Pcdhb6 |
| | Pcdhga11 |
| | Pcdhga2 |
| | Pcdhga3 |
| | Pcdhga4 |
| | Pcdhga5 |
| | Pcdhga7 |
| | Pcdhga8 |
| | Pcdhga9 |
| | Pcdhgb2 |
| | Pcdhgc5 |
| | Pclo |
| | Pcnx2 |
| | Pcp4 |
| | Pcp4l1 |
| | Pcsk1n |
| | Pcsk2 |

| | |
|---|---|
| | Pcsk6 |
| | Pde10a |
| | Pde1a |
| | Pde2a |
| | Pde4a |
| | Pde4b |
| | Pde7b |
| | Pde8b |
| | Pdlim2 |
| | Pdxk |
| | Pdyn |
| | Peli3 |
| | Penk |
| | Perp |
| | Pex5l |
| | Pgam2 |
| | Pgm2l1 |
| | Pgpep1l |
| | Pgr |
| | Phactr1 |
| | Phf24 |
| | Phkg1 |
| | Phlda3 |
| | Phyhip |
| | Pianp |
| | Pitpnm1 |
| | Pitpnm3 |
| | Pkdrej |
| | Pla2g4e |
| | Pla2g5 |

| | |
|---|---|
| | Plag1 |
| | Plcb1 |
| | Plcxd1 |
| | Plcxd3 |
| | Plk2 |
| | Plk5 |
| | Plp1 |
| | Plppr4 |
| | Plppr5 |
| | Pls1 |
| | Plvap |
| | Plxdc1 |
| | Plxna4 |
| | Pm20d1 |
| | Pnck |
| | Pnmal2 |
| | Pnmt |
| | Pnp2 |
| | Pnpla1 |
| | Pnpo |
| | Pou3f1 |
| | Ppfia2 |
| | Ppil6 |
| | Ppm1h |
| | Ppp1r13b |
| | Ppp1r16b |
| | Ppp1r1b |
| | Ppp1r3g |
| | Ppp2r2b |

| | |
|---|---|
| | Ppp2r2c |
| | Ppp3ca |
| | Prcd |
| | Prepl |
| | Prex2 |
| | Prg4 |
| | Prickle1 |
| | Prima1 |
| | Prkar1b |
| | Prkcb |
| | Prkce |
| | Prkcg |
| | Prkcz |
| | Prlhr |
| | Prodh |
| | Prr7 |
| | Prrt1 |
| | Prrt3 |
| | Prrt4 |
| | Prss12 |
| | Prss22 |
| | Prss35 |
| | Prss50 |
| | Prune2 |
| | Psd |
| | Psd3 |
| | Psg16 |
| | Ptchd1 |
| | Ptchd4 |
| | Pter |

| | |
|---|---|
| | Ptgds |
| | Ptger3 |
| | Pthlh |
| | Ptk2b |
| | Ptpn5 |
| | Ptprh |
| | Ptprn |
| | Ptprr |
| | Ptprt |
| | Ptpru |
| | Qrfpr |
| | Rab15 |
| | Rab26 |
| | Rab27b |
| | Rab3a |
| | Rab3b |
| | Rab40b |
| | Rab42 |
| | Rab4a |
| | Rab9b |
| | Rabgap1l |
| | Rad51ap2 |
| | Radil |
| | Rap1gap |
| | Rap1gap2 |
| | Rapgef4 |
| | Rapgef5 |
| | Rapgefl1 |
| | Rarb |

| | |
|---|---|
| | Rasal1 |
| | Rasd2 |
| | Rasgef1a |
| | Rasgef1c |
| | Rasgrf1 |
| | Rasgrf2 |
| | Rasgrp1 |
| | Rasgrp2 |
| | Rasl10a |
| | Rasl10b |
| | Rbfox1 |
| | Rbm11 |
| | Rbp1 |
| | Rbp4 |
| | Rcan2 |
| | Rec8 |
| | Rell2 |
| | Reln |
| | Reps2 |
| | Resp18 |
| | Rgs11 |
| | Rgs14 |
| | Rgs17 |
| | Rgs4 |
| | Rgs6 |
| | Rgs7 |
| | Rgs7bp |
| | Rgs8 |
| | Rgs9 |
| | Rgsl1 |

| | |
|---|---|
| | Rhof |
| | Rhov |
| | Rimbp2 |
| | Rims1 |
| | Rims4 |
| | Rin1 |
| | Rit2 |
| | Rnf112 |
| | Rnf208 |
| | Robo3 |
| | Rpe65 |
| | Rph3a |
| | Rph3al |
| | Rprml |
| | Rps6kl1 |
| | Rspo1 |
| | Rspo2 |
| | Rspo3 |
| | Rspo4 |
| | Rtl1 |
| | Rtl6 |
| | Rtn4r |
| | Rtn4rl1 |
| | Rtp1 |
| | Runx1t1 |
| | Rusc1 |
| | Rxfp1 |
| | Rxrg |
| | Ryr2 |
| | Ryr3 |

| | |
|---|---|
| | S100a3 |
| | Samd12 |
| | Satb2 |
| | Sbk3 |
| | Scd3 |
| | Scg2 |
| | Scn1a |
| | Scn1b |
| | Scn2a |
| | Scn2b |
| | Scn3a |
| | Scn4b |
| | Scn9a |
| | Scnn1a |
| | Scrg1 |
| | Scube1 |
| | Scube3 |
| | Sdr39u1 |
| | Sec14l3 |
| | Sec14l5 |
| | Sema4a |
| | Sema4f |
| | Sema6b |
| | Sept4 |
| | Sept5 |
| | Serinc2 |
| | Serp2 |
| | Serpina3n |
| | Serpina9 |

| | |
|---|---|
| | Serpinb1b |
| | Serpind1 |
| | Serpini1 |
| | Sez6l2 |
| | Sfrp5 |
| | Sftpc |
| | Sgcz |
| | Sgk2 |
| | Sgpp2 |
| | Sgsm2 |
| | Sh2d5 |
| | Sh3gl2 |
| | Sh3rf2 |
| | Shank1 |
| | Shank3 |
| | Shh |
| | Shisa7 |
| | Shisa9 |
| | Sidt1 |
| | Siglech |
| | Slc12a5 |
| | Slc17a7 |
| | Slc18a3 |
| | Slc1a1 |
| | Slc1a2 |
| | Slc1a6 |
| | Slc22a17 |
| | Slc22a18 |
| | Slc22a3 |

| | |
|---|---|
| | Slc22a6 |
| | Slc24a2 |
| | Slc24a4 |
| | Slc26a3 |
| | Slc27a2 |
| | Slc2a10 |
| | Slc2a13 |
| | Slc2a5 |
| | Slc30a3 |
| | Slc32a1 |
| | Slc35d3 |
| | Slc35f3 |
| | Slc35f4 |
| | Slc39a12 |
| | Slc45a1 |
| | Slc4a10 |
| | Slc4a4 |
| | Slc5a11 |
| | Slc5a5 |
| | Slc6a13 |
| | Slc6a17 |
| | Slc6a20a |
| | Slc6a7 |
| | Slc7a10 |
| | Slc7a11 |
| | Slc7a4 |
| | Slc8a2 |
| | Slc8a3 |
| | Slc9b2 |
| | Slco3a1 |

| | |
|---|---|
| | Slco4c1 |
| | Slit3 |
| | Slitrk1 |
| | Slitrk3 |
| | Slitrk4 |
| | Slitrk5 |
| | Smim1 |
| | Smim10l2a |
| | Smim13 |
| | Snap25 |
| | Snap91 |
| | Snca |
| | Sncb |
| | Snhg11 |
| | Snph |
| | Snrpn |
| | Sntg1 |
| | Sorcs1 |
| | Sowaha |
| | Sowahb |
| | Spag6l |
| | Spata21 |
| | Spata2l |
| | Spata32 |
| | Speg |
| | Sphkap |
| | Spock1 |
| | Spock3 |
| | Sprn |
| | Sptb |

| | |
|---|---|
| | Sptbn1 |
| | Sptbn2 |
| | Sptbn4 |
| | Sptssb |
| | Sst |
| | Sstr1 |
| | Sstr3 |
| | Stac2 |
| | Stard10 |
| | Stk26 |
| | Stk32c |
| | Strip2 |
| | Stum |
| | Stx1a |
| | Stx1b |
| | Stxbp1 |
| | Sult2b1 |
| | Sult4a1 |
| | Susd4 |
| | Sv2a |
| | Sv2b |
| | Svep1 |
| | Svop |
| | Syn3 |
| | Syndig1 |
| | Syndig1l |
| | Syne1 |
| | Syngr1 |
| | Syngr3 |
| | Synj2 |

| | |
|---|---|
| | Synpo |
| | Synpr |
| | Syp |
| | Syt1 |
| | Syt10 |
| | Syt12 |
| | Syt13 |
| | Syt16 |
| | Syt17 |
| | Syt2 |
| | Syt3 |
| | Syt5 |
| | Syt6 |
| | Syt7 |
| | Sytl2 |
| | Sytl5 |
| | Tac1 |
| | Tacr1 |
| | Tacr3 |
| | Tanc2 |
| | Tbr1 |
| | Tceal5 |
| | Tceal6 |
| | Tchh |
| | Tdo2 |
| | Tdrd1 |
| | Tdrd9 |
| | Tekt5 |
| | Tenm1 |
| | Tenm2 |

| | |
|---|---|
| | Tenm3 |
| | Tenm4 |
| | Terb1 |
| | Tesc |
| | Tfcp2l1 |
| | Tgfa |
| | Th |
| | Thbs4 |
| | Them6 |
| | Thpo |
| | Thrb |
| | Thsd7b |
| | Thy1 |
| | Tln2 |
| | Tmc3 |
| | Tmco5 |
| | Tmem100 |
| | Tmem116 |
| | Tmem125 |
| | Tmem130 |
| | Tmem132d |
| | Tmem141 |
| | Tmem144 |
| | Tmem151a |
| | Tmem178b |
| | Tmem179 |
| | Tmem191c |
| | Tmem200b |

| | |
|---|---|
| | Tmem215 |
| | Tmem229a |
| | Tmem240 |
| | Tmem255a |
| | Tmem266 |
| | Tmem28 |
| | Tmem56 |
| | Tmem59l |
| | Tmem63c |
| | Tmem88b |
| | Tmem91 |
| | Tmod1 |
| | Tmtc1 |
| | Tnnc1 |
| | Tnni1 |
| | Tnnt2 |
| | Tox2 |
| | Tpd52l1 |
| | Tpi1 |
| | Tppp |
| | Trank1 |
| | Trf |
| | Trh |
| | Trhde |
| | Trhr |
| | Trhr2 |
| | Trim9 |
| | Triqk |
| | Trnp1 |

| | |
|---|---|
| | Trpc1 |
| | Trpc3 |
| | Trpc5 |
| | Trpc7 |
| | Trpv3 |
| | Trpv6 |
| | Tshb |
| | Tshz2 |
| | Tspan2 |
| | Tspoap1 |
| | Tspyl3 |
| | Ttc34 |
| | Ttll11 |
| | Ttll7 |
| | Tuba4a |
| | Tuba8 |
| | Tubb4a |
| | Tunar |
| | Txlnb |
| | Ucp3 |
| | Ugt8a |
| | Unc13c |
| | Unc5a |
| | Unc5b |
| | Unc80 |
| | Upk1b |
| | Vamp2 |
| | Vat1l |
| | Vegfd |
| | Vgf |

| | |
|---|---|
| | Vgll2 |
| | Vip |
| | Vipr1 |
| | Vsig2 |
| | Vsnl1 |
| | Vstm2a |
| | Vstm5 |
| | Vtcn1 |
| | Vwa7 |
| | Vwc2 |
| | Vwc2l |
| | Wdr17 |
| | Wdr66 |
| | Wfs1 |
| | Wipf3 |
| | Wnt1 |
| | Wnt10a |
| | Wnt2 |
| | Wnt4 |
| | Wnt9a |
| | Wscd2 |
| | Xk |
| | Xkr4 |
| | Xrra1 |
| | Ydjc |
| | Zar1l |
| | Zbbx |
| | Zbtb8b |
| | Zcchc12 |
| | Zcchc18 |

| | |
|---|---|
| | Zdbf2 |
| | Zdhhc22 |
| | Zfp365 |
| | Zfp385b |
| | Zfp467 |
| | Zfp652os |
| | Zfp804a |
| | Zfp831 |
| | Zfp92 |
| | Zfp941 |
| | Zfpm1 |
| | Zfyve28 |
| | Zkscan16 |
| | Zpbp |

Table S8: Spatial tumor subclone distribution values. Fisher’s exact test odds ratios and p-values are reported for the enrichment of TiME spots in each subclone.

| Tissue | Subclone | TiME in Subclone | Neuro in Subclone | TiME in Other Subclones | Neuro in Other Subclones | Odds Ratio | P-value |
|---|---|---|---|---|---|---|---|
| B | 0.00 | 296.00 | 115.00 | 537.00 | 247.00 | 1.18 | 0.23 |
| B | 1.00 | 242.00 | 132.00 | 591.00 | 230.00 | 0.71 | 0.01 |
| B | 3.00 | 128.00 | 70.00 | 705.00 | 292.00 | 0.76 | 0.09 |
| B | 2.00 | 167.00 | 45.00 | 666.00 | 317.00 | 1.77 | 0.00 |
| G | 0.00 | 93.00 | 90.00 | 609.00 | 255.00 | 0.43 | 0.00 |
| G | 1.00 | 138.00 | 69.00 | 564.00 | 276.00 | 0.98 | 0.93 |
| G | 3.00 | 138.00 | 55.00 | 564.00 | 290.00 | 1.29 | 0.15 |
| G | 2.00 | 173.00 | 67.00 | 529.00 | 278.00 | 1.36 | 0.06 |
| G | 4.00 | 160.00 | 64.00 | 542.00 | 281.00 | 1.30 | 0.13 |

Table S9: TCGA patient sample annotations

| TCGA_ID | Pan.Glioma.RNA.Expression.Cluster | Pan.Glioma.DNA.Methylation.Cluster | Supervised.DNA.Methylation.Cluster | IDH1 Mutant | IDH2 Mutant | TiME |
|---|---|---|---|---|---|---|
| TCGA-P5-A72Z-01A-11R-A32Q-07 | LGr1 | LGm3 | Codel | R132H | WT | low |
| TCGA-TQ-A7RM-01A-11R-A33Z-07 | LGr3 | LGm1 | G-CIMP-high | R132H | WT | low |
| TCGA-F6-A8O3-01A-11R-A36H-07 | LGr1 | LGm3 | Codel | R132H | WT | low |
| TCGA-FG-A6IZ-01A-11R-A31N-07 | LGr1 | LGm3 | Codel | R132H | WT | low |
| TCGA-HT-7684-01A-11R-2256-07 | LGr3 | LGm2 | G-CIMP-high | R132H | WT | low |
| TCGA-DU-6393-01A-11R-1708-07 | LGr1 | LGm3 | Codel | R132H | WT | low |

| | | | | | | |
|---|---|---|---|---|---|---|
| TCGA-R8-A73M-01A-11R-A32Q-07 | LGr1 | LGm3 | Codel | R132H | WT | low |
| TCGA-HW-7491-01A-11R-2027-07 | LGr1 | LGm3 | Codel | WT | R172K | low |
| TCGA-P5-A77W-01A-11R-A32Q-07 | LGr1 | LGm3 | Codel | R132H | WT | low |
| TCGA-DU-6410-01A-11R-1896-07 | LGr1 | LGm3 | Codel | R132H | WT | low |
| TCGA-DU-7018-01A-11R-2027-07 | LGr1 | LGm3 | Codel | R132H | WT | low |
| TCGA-CS-5394-01A-01R-1470-07 | LGr1 | LGm3 | Codel | R132H | WT | low |
| TCGA-RY-A840-01A-11R-A36H-07 | LGr1 | LGm3 | Codel | R132H | WT | low |
| TCGA-P5-A5ET-01A-11R-A27Q-07 | LGr1 | LGm2 | Codel | R132H | WT | low |
| TCGA-S9-A6WI-01A-21R-A33Z-07 | LGr2 | LGm1 | G-CIMP-high | R132C | WT | low |
| TCGA-DU-8164-01A-11R-2256-07 | LGr2 | LGm3 | Codel | R132H | WT | low |
| TCGA-E1-5304-01A-01R-1470-07 | LGr3 | LGm1 | G-CIMP-low | R132H | WT | low |
| TCGA-S9-A7QW-01A-11R-A34F-07 | LGr3 | LGm2 | G-CIMP-high | R132H | WT | low |
| TCGA-HT-7603-01A-21R-2090-07 | LGr2 | LGm2 | G-CIMP-high | R132H | WT | low |
| TCGA-S9-A7IQ-01A-21R-A34F-07 | LGr2 | LGm2 | Codel | R132H | WT | low |
| TCGA-FG-8185-01A-11R-2256-07 | LGr3 | LGm2 | G-CIMP-high | R132C | WT | low |
| TCGA-WY-A859-01A-12R-A36H-07 | LGr2 | LGm2 | G-CIMP-high | R132S | WT | low |
| TCGA-TM-A84G-01A-11R-A36H-07 | LGr1 | LGm3 | Codel | R132H | WT | low |
| TCGA-E1-5318-01A-01R-1470-07 | LGr1 | LGm3 | Codel | WT | R172M | low |

| | | | | | | |
|---|---|---|---|---|---|---|
| TCGA-E1-A7YS-01A-11R-A34F-07 | LGr1 | LGm3 | Codel | R132H | WT | low |
| TCGA-CS-4938-01B-11R-1896-07 | LGr3 | LGm2 | G-CIMP-high | R132H | WT | low |
| TCGA-R8-A6ML-01A-11R-A32Q-07 | LGr1 | LGm3 | Codel | R132H | WT | low |
| TCGA-DU-A7TC-01A-21R-A34R-07 | LGr2 | LGm2 | G-CIMP-high | R132H | WT | low |
| TCGA-F6-A8O4-01A-11R-A36H-07 | LGr3 | LGm2 | G-CIMP-high | R132H | WT | low |
| TCGA-TM-A84M-01A-11R-A36H-07 | LGr1 | LGm3 | Codel | R132H | WT | low |
| TCGA-DH-5144-01A-01R-1470-07 | LGr1 | LGm3 | Codel | R132H | WT | low |
| TCGA-E1-5311-01A-01R-1470-07 | LGr2 | LGm3 | Codel | R132H | WT | low |
| TCGA-HT-7606-01A-11R-2090-07 | LGr1 | LGm2 | G-CIMP-high | R132H | WT | low |
| TCGA-EZ-7264-01A-11R-2027-07 | LGr1 | LGm3 | Codel | R132H | WT | low |
| TCGA-DU-7009-01A-11R-2027-07 | LGr2 | LGm3 | Codel | R132H | WT | low |
| TCGA-P5-A72W-01A-11R-A32Q-07 | LGr3 | LGm2 | G-CIMP-high | R132H | WT | low |
| TCGA-S9-A7QX-01A-11R-A34F-07 | LGr3 | LGm2 | G-CIMP-high | R132H | WT | low |
| TCGA-HT-7695-01A-11R-2256-07 | LGr2 | LGm2 | Codel | R132H | WT | low |
| TCGA-RY-A83X-01A-11R-A36H-07 | LGr1 | LGm3 | Codel | R132H | WT | low |
| TCGA-P5-A733-01A-11R-A32Q-07 | LGr3 | LGm2 | G-CIMP-high | R132H | WT | low |
| TCGA-CS-4944-01A-01R-1470-07 | LGr3 | LGm2 | G-CIMP-high | R132H | WT | low |
| TCGA-FG-A70Y-01A-12R-A34R-07 | LGr3 | LGm2 | G-CIMP-high | R132H | WT | low |

| | | | | | | |
|---|---|---|---|---|---|---|
| TCGA-DB-A4XG-01A-11R-A27Q-07 | LGr1 | LGm3 | Codel | WT | R172K | low |
| TCGA-QH-A65V-01A-11R-A29R-07 | LGr1 | LGm2 | Codel | R132H | WT | low |
| TCGA-S9-A6UB-01A-21R-A33Z-07 | LGr1 | LGm3 | Codel | R132H | WT | low |
| TCGA-CS-6670-01A-11R-1896-07 | LGr2 | LGm3 | Codel | R132H | WT | low |
| TCGA-E1-5303-01A-01R-1470-07 | LGr3 | LGm2 | G-CIMP-high | R132H | WT | low |
| TCGA-IK-7675-01A-11R-2090-07 | LGr3 | LGm1 | G-CIMP-high | R132H | WT | low |
| TCGA-HT-7688-01A-11R-2256-07 | LGr2 | LGm2 | G-CIMP-high | R132H | WT | low |
| TCGA-QH-A6CZ-01A-11R-A32Q-07 | LGr2 | LGm3 | Codel | R132H | WT | low |
| TCGA-DB-A64W-01A-11R-A29R-07 | LGr1 | LGm3 | Codel | R132H | WT | low |
| TCGA-HT-A5RB-01A-11R-A28M-07 | LGr3 | LGm2 | G-CIMP-high | R132H | WT | low |
| TCGA-VM-A8CB-01A-11R-A36H-07 | LGr1 | LGm2 | Codel | R132H | WT | low |
| TCGA-DU-5874-01A-11R-1708-07 | LGr1 | LGm3 | Codel | R132H | WT | low |
| TCGA-S9-A6TY-01A-12R-A32Q-07 | LGr2 | LGm3 | Codel | WT | R172K | low |
| TCGA-E1-A7YU-01A-11R-A34R-07 | LGr3 | LGm2 | G-CIMP-high | R132H | WT | low |
| TCGA-TQ-A7RQ-01A-11R-A33Z-07 | LGr1 | LGm3 | Codel | R132H | WT | low |
| TCGA-FG-8189-01B-11R-A28M-07 | LGr2 | LGm6 | G-CIMP-high | | | low |
| TCGA-VW-A7QS-01A-12R-A33Z-07 | LGr1 | LGm3 | Codel | R132H | WT | low |
| TCGA-DU-6407-01A-13R-1708-07 | LGr3 | LGm2 | G-CIMP-high | R132H | WT | low |

| | | | | | | |
|---|---|---|---|---|---|---|
| TCGA-S9-A6WD-01A-12R-A33Z-07 | LGr1 | LGm3 | Codel | R132H | WT | low |
| TCGA-P5-A730-01A-11R-A32Q-07 | LGr1 | LGm3 | Codel | WT | R172K | low |
| TCGA-FG-A711-01A-21R-A33Z-07 | LGr3 | LGm2 | G-CIMP-high | R132H | WT | low |
| TCGA-P5-A5F0-01A-11R-A28M-07 | LGr2 | LGm3 | Codel | R132H | WT | low |
| TCGA-FG-A713-01A-11R-A32Q-07 | LGr2 | LGm3 | Codel | R132H | WT | low |
| TCGA-HW-7486-01A-11R-2027-07 | LGr3 | LGm2 | Codel | R132H | WT | low |
| TCGA-DU-7302-01A-11R-2090-07 | LGr2 | LGm3 | Codel | R132H | WT | low |
| TCGA-DB-5280-01A-01R-1470-07 | LGr3 | LGm2 | G-CIMP-high | R132H | WT | low |
| TCGA-DU-7294-01A-11R-2027-07 | LGr1 | LGm3 | Codel | R132H | WT | low |
| TCGA-DB-5278-01A-01R-1470-07 | LGr2 | LGm2 | Codel | R132H | WT | low |
| TCGA-DU-A6S3-01A-12R-A32Q-07 | LGr2 | LGm3 | Codel | R132H | WT | low |
| TCGA-E1-A7YY-01A-11R-A34R-07 | LGr2 | LGm1 | G-CIMP-high | R132H | WT | low |
| TCGA-TQ-A7RN-01A-11R-A33Z-07 | LGr1 | LGm2 | Codel | R132H | WT | low |
| TCGA-TM-A7CF-01A-11R-A32Q-07 | LGr2 | LGm2 | G-CIMP-high | R132H | WT | low |
| TCGA-QH-A6X4-01A-51R-A32Q-07 | LGr1 | LGm3 | Codel | R132H | WT | low |
| TCGA-E1-5307-01A-01R-1896-07 | LGr3 | LGm3 | G-CIMP-high | R132H | WT | low |
| TCGA-HT-7881-01A-11R-2403-07 | LGr2 | LGm2 | Codel | R132H | WT | low |
| TCGA-HT-7605-01A-11R-2090-07 | LGr2 | LGm2 | Codel | R132H | WT | low |

| | | | | | | |
|---|---|---|---|---|---|---|
| TCGA-E1-A7Z4-01A-11R-A34R-07 | LGr3 | LGm2 | G-CIMP-high | R132H | WT | low |
| TCGA-W9-A837-01A-11R-A36H-07 | LGr2 | LGm3 | Codel | R132H | WT | low |
| TCGA-CS-4943-01A-01R-1470-07 | LGr3 | LGm2 | G-CIMP-high | R132H | WT | low |
| TCGA-S9-A7J2-01A-11R-A34F-07 | LGr1 | LGm2 | Codel | R132H | WT | low |
| TCGA-HT-7604-01A-11R-2090-07 | LGr3 | LGm2 | G-CIMP-high | R132S | WT | low |
| TCGA-QH-A6XA-01A-12R-A32Q-07 | LGr3 | LGm2 | G-CIMP-high | R132H | WT | low |
| TCGA-WH-A86K-01A-11R-A36H-07 | LGr3 | LGm2 | G-CIMP-high | R132H | WT | low |
| TCGA-FG-7641-01B-11R-2256-07 | LGr2 | LGm3 | Codel | R132H | WT | low |
| TCGA-P5-A5EW-01A-11R-A27Q-07 | LGr3 | LGm2 | G-CIMP-high | R132H | WT | low |
| TCGA-TQ-A8XE-01A-11R-A36H-07 | LGr3 | LGm2 | G-CIMP-high | R132H | WT | low |
| TCGA-DU-A6S8-01A-12R-A32Q-07 | LGr1 | LGm3 | Codel | R132H | WT | low |
| TCGA-HT-7602-01A-21R-2090-07 | LGr3 | LGm2 | G-CIMP-high | R132H | WT | low |
| TCGA-HT-7689-01A-11R-2256-07 | LGr3 | LGm1 | G-CIMP-high | R132H | WT | low |
| TCGA-QH-A6X5-01A-12R-A32Q-07 | LGr1 | LGm3 | Codel | R132H | WT | low |
| TCGA-HT-7694-01A-11R-2256-07 | LGr2 | LGm3 | Codel | R132H | WT | low |
| TCGA-DB-A64X-01A-11R-A29R-07 | LGr3 | LGm2 | G-CIMP-high | R132H | WT | low |
| TCGA-TQ-A7RV-01A-21R-A34F-07 | LGr3 | LGm2 | G-CIMP-high | R132H | WT | low |
| TCGA-HW-7495-01A-11R-2027-07 | LGr2 | LGm2 | Codel | R132H | WT | low |

| | | | | | | |
|---|---|---|---|---|---|---|
| TCGA-P5-A5F2-01A-11R-A28M-07 | LGr4 | LGm2 | G-CIMP-high | R132H | WT | low |
| TCGA-DH-A66F-01A-11R-A29R-07 | LGr1 | LGm3 | Codel | R132H | WT | low |
| TCGA-HT-7467-01A-11R-2027-07 | LGr2 | LGm2 | Codel | R132H | WT | low |
| TCGA-HT-A74L-01A-11R-A32Q-07 | LGr1 | LGm2 | Codel | R132H | WT | low |
| TCGA-DU-A6S6-01A-21R-A32Q-07 | LGr2 | LGm2 | Codel | R132H | WT | low |
| TCGA-DH-A7UR-01A-11R-A33Z-07 | LGr1 | LGm3 | Codel | WT | R172G | low |
| TCGA-DB-A64U-01A-11R-A29R-07 | LGr1 | LGm2 | Codel | R132H | WT | low |
| TCGA-HT-7875-01A-11R-2403-07 | LGr2 | LGm3 | Codel | R132H | WT | low |
| TCGA-HT-7692-01A-12R-2256-07 | LGr1 | LGm2 | Codel | R132H | WT | low |
| TCGA-S9-A7R1-01A-12R-A34R-07 | LGr2 | LGm3 | Codel | R132H | WT | low |
| TCGA-HT-7475-01A-11R-2027-07 | LGr3 | LGm2 | G-CIMP-high | R132H | WT | low |
| TCGA-HT-7608-01A-11R-2090-07 | LGr3 | LGm3 | Codel | R132H | WT | low |
| TCGA-HT-7880-01A-11R-2403-07 | LGr2 | LGm1 | G-CIMP-high | R132H | WT | low |
| TCGA-QH-A65R-01A-21R-A31N-07 | LGr1 | LGm3 | Codel | R132H | WT | low |
| TCGA-DB-A75M-01A-11R-A32Q-07 | LGr3 | LGm2 | G-CIMP-high | R132C | WT | low |
| TCGA-DB-A64Q-01A-11R-A29R-07 | LGr1 | LGm3 | Codel | R132H | WT | low |
| TCGA-DB-5279-01A-03R-2347-07 | LGr3 | LGm3 | Codel | R132H | WT | low |
| TCGA-DU-7008-01A-11R-2027-07 | LGr3 | LGm2 | G-CIMP-high | R132H | WT | low |

| | | | | | | |
|---|---|---|---|---|---|---|
| TCGA-FG-A6J1-01A-11R-A31N-07 | LGr1 | LGm3 | Codel | R132H | WT | low |
| TCGA-HT-7610-01A-21R-2090-07 | LGr2 | LGm2 | G-CIMP-high | R132H | WT | low |
| TCGA-QH-A65X-01A-11R-A32Q-07 | LGr1 | LGm3 | Codel | WT | R172K | low |
| TCGA-S9-A6U8-01A-21R-A33Z-07 | LGr3 | LGm2 | G-CIMP-high | R132C | WT | low |
| TCGA-DU-7299-01A-21R-2027-07 | LGr3 | LGm2 | G-CIMP-high | R132H | WT | low |
| TCGA-HT-7884-01B-11R-2403-07 | LGr3 | LGm2 | G-CIMP-high | R132H | WT | low |
| TCGA-QH-A6CU-01A-11R-A31N-07 | LGr1 | LGm2 | Codel | R132H | WT | low |
| TCGA-HT-A616-01A-11R-A29R-07 | LGr2 | LGm2 | G-CIMP-high | R132H | WT | low |
| TCGA-HW-7487-01A-11R-2027-07 | LGr2 | LGm3 | Codel | R132H | WT | low |
| TCGA-HT-7474-01A-11R-2027-07 | LGr2 | LGm2 | G-CIMP-high | R132H | WT | low |
| TCGA-DU-6401-01A-11R-1708-07 | LGr3 | LGm2 | G-CIMP-high | R132S | WT | low |
| TCGA-HT-7480-01A-11R-2090-07 | LGr2 | LGm3 | Codel | R132H | WT | low |
| TCGA-DH-5141-01A-01R-1470-07 | LGr1 | LGm3 | Codel | WT | R172K | low |
| TCGA-DU-6399-01A-12R-1708-07 | LGr3 | LGm2 | G-CIMP-high | WT | WT | low |
| TCGA-HT-7611-01A-11R-2403-07 | LGr3 | LGm2 | G-CIMP-high | R132G | WT | low |
| TCGA-P5-A77X-01A-11R-A32Q-07 | LGr2 | LGm3 | Codel | R132H | WT | low |
| TCGA-E1-5319-01A-01R-1896-07 | LGr1 | LGm3 | Codel | R132H | WT | low |
| TCGA-TM-A7C5-01A-11R-A32Q-07 | LGr1 | LGm3 | Codel | R132H | WT | low |

| | | | | | | |
|---|---|---|---|---|---|---|
| TCGA-E1-A7YH-01A-11R-A34F-07 | LGr3 | LGm2 | G-CIMP-high | R132H | WT | low |
| TCGA-DU-5870-01A-11R-1708-07 | LGr1 | LGm3 | Codel | R132H | WT | low |
| TCGA-HT-7874-01A-11R-2403-07 | LGr2 | LGm2 | Codel | R132H | WT | low |
| TCGA-HW-A5KL-01A-11R-A27Q-07 | LGr3 | LGm2 | G-CIMP-high | R132H | WT | low |
| TCGA-TM-A84R-01A-21R-A36H-07 | LGr2 | LGm2 | Codel | WT | R172M | low |
| TCGA-HT-7856-01A-11R-2403-07 | LGr2 | LGm2 | Codel | WT | R172W | low |
| TCGA-FG-A87N-01A-11R-A36H-07 | LGr1 | LGm1 | G-CIMP-low | R132H | WT | low |
| TCGA-DH-A7UU-01A-12R-A34F-07 | LGr3 | LGm2 | G-CIMP-high | R132H | WT | low |
| TCGA-DB-A4XH-01A-11R-A27Q-07 | LGr2 | LGm3 | Codel | R132H | WT | low |
| TCGA-HT-7855-01A-11R-2403-07 | LGr3 | LGm2 | G-CIMP-high | R132C | WT | low |
| TCGA-QH-A6CY-01A-11R-A32Q-07 | LGr2 | LGm3 | Codel | R132H | WT | low |
| TCGA-CS-6668-01A-11R-1896-07 | LGr1 | LGm3 | Codel | R132H | WT | low |
| TCGA-DU-6394-01A-11R-1708-07 | LGr1 | LGm3 | Codel | R132H | WT | low |
| TCGA-P5-A735-01A-11R-A32Q-07 | LGr3 | LGm2 | G-CIMP-high | R132H | WT | low |
| TCGA-DH-A7US-01A-11R-A33Z-07 | LGr1 | LGm2 | Codel | R132H | WT | low |
| TCGA-P5-A781-01A-11R-A32Q-07 | LGr1 | LGm3 | Codel | R132H | WT | low |
| TCGA-RY-A845-01A-11R-A36H-07 | LGr3 | LGm2 | G-CIMP-high | R132H | WT | low |
| TCGA-CS-5393-01A-01R-1470-07 | LGr3 | LGm2 | G-CIMP-high | R132H | WT | low |

| | | | | | | |
|---|---|---|---|---|---|---|
| TCGA-HT-A619-01A-11R-A29R-07 | LGr1 | LGm3 | Codel | R132H | WT | low |
| TCGA-CS-6667-01A-12R-2027-07 | LGr3 | LGm2 | G-CIMP-high | R132H | WT | low |
| TCGA-P5-A5F4-01A-11R-A28M-07 | LGr2 | LGm2 | G-CIMP-high | R132C | WT | low |
| TCGA-TM-A84H-01A-11R-A36H-07 | LGr3 | LGm2 | G-CIMP-high | R132H | WT | low |
| TCGA-WY-A85E-01A-11R-A36H-07 | LGr3 | LGm2 | G-CIMP-high | R132H | WT | low |
| TCGA-S9-A6WE-01A-12R-A33Z-07 | LGr1 | LGm2 | Codel | R132H | WT | low |
| TCGA-DH-5143-01A-01R-1470-07 | LGr3 | LGm2 | G-CIMP-high | R132H | WT | low |
| TCGA-FG-6689-01A-11R-1896-07 | LGr3 | LGm2 | G-CIMP-high | R132H | WT | low |
| TCGA-TM-A84T-01A-11R-A36H-07 | LGr3 | LGm2 | G-CIMP-high | R132H | WT | low |
| TCGA-DU-7309-01A-11R-2090-07 | LGr2 | LGm2 | G-CIMP-high | WT | R172S | low |
| TCGA-RY-A843-01A-11R-A36H-07 | LGr3 | LGm2 | G-CIMP-high | R132H | WT | low |
| TCGA-FG-7638-01B-12R-2090-07 | LGr2 | LGm3 | Codel | R132H | WT | low |
| TCGA-TM-A7CA-01A-21R-A33Z-07 | LGr3 | LGm2 | G-CIMP-high | R132H | WT | low |
| TCGA-HW-7489-01A-11R-2027-07 | LGr2 | LGm2 | G-CIMP-high | R132H | WT | low |
| TCGA-DU-A76O-01A-11R-A32Q-07 | LGr3 | LGm2 | G-CIMP-high | R132H | WT | low |
| TCGA-DU-5871-01A-12R-1708-07 | LGr3 | LGm2 | G-CIMP-high | R132G | WT | low |
| TCGA-TQ-A7RK-01A-11R-A33Z-07 | LGr3 | LGm2 | G-CIMP-high | R132G | WT | low |
| TCGA-QH-A870-01A-11R-A36H-07 | LGr3 | LGm2 | G-CIMP-high | R132H | WT | low |

| | | | | | | |
|---|---|---|---|---|---|---|
| TCGA-R8-A6MK-01A-11R-A32Q-07 | LGr3 | LGm2 | Codel | R132H | WT | low |
| TCGA-HT-A74K-01A-11R-A32Q-07 | LGr1 | LGm3 | Codel | R132H | WT | low |
| TCGA-WY-A85D-01A-11R-A36H-07 | LGr3 | LGm2 | G-CIMP-high | R132H | WT | low |
| TCGA-QH-A65Z-01A-11R-A29R-07 | LGr1 | LGm3 | Codel | R132H | WT | low |
| TCGA-RY-A83Z-01A-11R-A36H-07 | LGr3 | LGm1 | G-CIMP-low | R132H | WT | low |
| TCGA-DU-8168-01A-11R-2256-07 | LGr1 | LGm3 | Codel | R132H | WT | low |
| TCGA-HT-7481-01A-11R-2027-07 | LGr2 | LGm2 | Codel | R132H | WT | low |
| TCGA-S9-A6TX-01A-21R-A32Q-07 | LGr1 | LGm3 | Codel | R132H | WT | low |
| TCGA-VM-A8CE-01A-11R-A36H-07 | LGr1 | LGm2 | Codel | R132H | WT | low |
| TCGA-FG-8188-01A-11R-2256-07 | LGr3 | LGm2 | G-CIMP-high | R132H | WT | low |
| TCGA-DU-6395-01A-13R-1708-07 | LGr3 | LGm2 | G-CIMP-high | R132H | WT | low |
| TCGA-HT-7470-01A-12R-2090-07 | LGr2 | LGm2 | G-CIMP-high | R132S | WT | low |
| TCGA-HT-7609-01A-11R-2090-07 | LGr3 | LGm2 | G-CIMP-high | R132H | WT | low |
| TCGA-FG-A60L-01A-12R-A31N-07 | LGr3 | LGm2 | G-CIMP-high | R132H | WT | low |
| TCGA-S9-A6WH-01A-12R-A33Z-07 | LGr1 | LGm3 | Codel | R132H | WT | low |
| TCGA-FG-5962-01B-11R-1896-07 | LGr2 | LGm3 | Codel | R132H | WT | low |
| TCGA-HT-8012-01A-11R-2403-07 | LGr1 | LGm3 | Codel | R132H | WT | low |
| TCGA-FG-7636-01A-11R-2090-07 | LGr3 | LGm2 | G-CIMP-high | R132H | WT | low |

| | | | | | | |
|---|---|---|---|---|---|---|
| TCGA-FG-8187-01A-11R-2256-07 | LGr3 | LGm2 | Codel | R132H | WT | low |
| TCGA-TQ-A7RF-01A-11R-A33Z-07 | LGr3 | LGm2 | G-CIMP-high | R132H | WT | low |
| TCGA-HT-7485-01A-11R-2027-07 | LGr3 | LGm2 | G-CIMP-high | R132H | WT | low |
| TCGA-E1-A7YI-01A-11R-A34F-07 | LGr1 | LGm1 | G-CIMP-low | R132H | WT | low |
| TCGA-TM-A84I-01A-11R-A36H-07 | LGr3 | LGm1 | G-CIMP-low | R132H | WT | low |
| TCGA-HW-8319-01A-11R-2404-07 | LGr3 | LGm1 | G-CIMP-high | R132H | WT | low |
| TCGA-QH-A6X8-01A-12R-A32Q-07 | LGr1 | LGm3 | Codel | R132H | WT | low |
| TCGA-DB-5273-01A-01R-1470-07 | LGr3 | LGm2 | G-CIMP-high | R132H | WT | low |
| TCGA-DB-A75O-01A-11R-A32Q-07 | LGr3 | LGm2 | G-CIMP-high | R132H | WT | low |
| TCGA-P5-A737-01A-11R-A32Q-07 | LGr1 | LGm3 | Codel | R132H | WT | low |
| TCGA-E1-A7YW-01A-11R-A34R-07 | LGr3 | LGm2 | G-CIMP-high | R132H | WT | low |
| TCGA-S9-A6U1-01A-21R-A33Z-07 | LGr3 | LGm2 | G-CIMP-high | R132C | WT | low |
| TCGA-E1-5305-01A-01R-1896-07 | LGr3 | LGm2 | G-CIMP-high | R132H | WT | low |
| TCGA-HW-A5KJ-01A-12R-A27Q-07 | LGr1 | LGm3 | Codel | R132H | WT | low |
| TCGA-VM-A8CA-01A-11R-A36H-07 | LGr3 | LGm2 | Codel | R132H | WT | low |
| TCGA-TM-A7C4-01A-11R-A32Q-07 | LGr2 | LGm2 | G-CIMP-high | R132H | WT | low |
| TCGA-DU-A5TW-01A-11R-A28M-07 | LGr3 | LGm2 | G-CIMP-high | R132H | WT | low |
| TCGA-E1-A7YO-01A-11R-A34F-07 | LGr2 | LGm3 | Codel | R132H | WT | low |

| | | | | | | |
|---|---|---|---|---|---|---|
| TCGA-FG-8182-01A-11R-2256-07 | LGr3 | LGm2 | G-CIMP-high | R132H | WT | low |
| TCGA-S9-A6WQ-01A-12R-A34F-07 | LGr3 | LGm2 | G-CIMP-high | R132H | WT | high |
| TCGA-FG-A4MT-01A-11R-A26U-07 | LGr3 | LGm2 | G-CIMP-high | R132H | WT | high |
| TCGA-DB-A64R-01A-11R-A29R-07 | LGr1 | LGm2 | Codel | R132H | WT | high |
| TCGA-S9-A7QZ-01A-12R-A34R-07 | LGr2 | LGm3 | Codel | R132H | WT | high |
| TCGA-QH-A86X-01A-11R-A36H-07 | LGr1 | LGm2 | Codel | R132H | WT | high |
| TCGA-HT-7873-01B-11R-2403-07 | LGr3 | LGm2 | G-CIMP-high | R132H | WT | high |
| TCGA-DB-A4X9-01A-11R-A26U-07 | LGr3 | LGm2 | G-CIMP-high | R132H | WT | high |
| TCGA-P5-A5F1-01A-11R-A28M-07 | LGr3 | LGm2 | G-CIMP-high | R132H | WT | high |
| TCGA-HT-7479-01A-11R-2027-07 | LGr3 | LGm2 | G-CIMP-high | R132C | WT | high |
| TCGA-E1-A7Z6-01A-11R-A34R-07 | LGr3 | LGm2 | G-CIMP-high | R132H | WT | high |
| TCGA-S9-A7IS-01A-11R-A34F-07 | LGr1 | LGm1 | G-CIMP-low | R132H | WT | high |
| TCGA-FG-6691-01A-11R-1896-07 | LGr3 | LGm2 | G-CIMP-high | R132S | WT | high |
| TCGA-S9-A6U6-01A-12R-A33Z-07 | LGr3 | LGm2 | G-CIMP-high | R132H | WT | high |
| TCGA-DB-A4XD-01A-11R-A27Q-07 | LGr3 | LGm2 | G-CIMP-high | R132C | WT | high |
| TCGA-CS-5396-01A-02R-1470-07 | LGr1 | LGm3 | Codel | R132H | WT | high |
| TCGA-DU-7298-01A-11R-2027-07 | LGr3 | LGm2 | G-CIMP-high | R132H | WT | high |
| TCGA-P5-A72X-01A-11R-A32Q-07 | LGr3 | LGm2 | G-CIMP-high | R132H | WT | high |

| | | | | | | |
|---|---|---|---|---|---|---|
| TCGA-FG-7637-01A-11R-2090-07 | LGr1 | LGm3 | Codel | | | high |
| TCGA-E1-5322-01A-01R-1470-07 | LGr3 | LGm2 | G-CIMP-high | R132H | WT | high |
| TCGA-DB-A4XE-01A-11R-A27Q-07 | LGr3 | LGm2 | G-CIMP-high | R132H | WT | high |
| TCGA-QH-A65S-01A-11R-A29R-07 | LGr3 | LGm1 | G-CIMP-high | R132H | WT | high |
| TCGA-FG-6690-01A-11R-1896-07 | LGr3 | LGm2 | G-CIMP-high | R132H | WT | high |
| TCGA-DB-5274-01A-01R-1470-07 | LGr1 | LGm3 | Codel | R132H | WT | high |
| TCGA-S9-A7QY-01A-11R-A34F-07 | LGr1 | LGm3 | Codel | WT | R172K | high |
| TCGA-S9-A6WO-01A-21R-A34F-07 | LGr3 | LGm2 | G-CIMP-high | R132H | WT | high |
| TCGA-HT-7620-01A-11R-2256-07 | LGr3 | LGm2 | Codel | R132H | WT | high |
| TCGA-HT-7468-01A-11R-2027-07 | LGr1 | LGm3 | Codel | R132H | WT | high |
| TCGA-FG-A4MY-01A-11R-A26U-07 | LGr3 | LGm2 | G-CIMP-high | R132H | WT | high |
| TCGA-TM-A84S-01A-11R-A36H-07 | LGr1 | LGm2 | Codel | R132H | WT | high |
| TCGA-DU-7306-01A-11R-2090-07 | LGr3 | LGm2 | G-CIMP-high | R132H | WT | high |
| TCGA-QH-A6X9-01A-12R-A32Q-07 | LGr3 | LGm2 | G-CIMP-high | R132H | WT | high |
| TCGA-WY-A85A-01A-21R-A36H-07 | LGr3 | LGm2 | G-CIMP-high | R132H | WT | high |
| TCGA-RY-A83Y-01A-11R-A36H-07 | LGr1 | LGm3 | Codel | R132H | WT | high |
| TCGA-DU-6408-01A-11R-1708-07 | LGr3 | LGm1 | G-CIMP-high | R132H | WT | high |
| TCGA-DU-6400-01A-12R-1708-07 | LGr1 | LGm3 | Codel | R132H | WT | high |

| | | | | | | |
|---|---|---|---|---|---|---|
| TCGA-DH-A7UV-01A-12R-A34F-07 | LGr3 | LGm2 | G-CIMP-high | R132G | WT | high |
| TCGA-S9-A7R8-01A-11R-A34R-07 | LGr3 | LGm2 | G-CIMP-high | R132H | WT | high |
| TCGA-WY-A85C-01A-11R-A36H-07 | LGr3 | LGm2 | G-CIMP-high | R132G | WT | high |
| TCGA-HT-A614-01A-11R-A29R-07 | LGr3 | LGm1 | G-CIMP-high | R132H | WT | high |
| TCGA-DU-A7T6-01A-11R-A33Z-07 | LGr1 | LGm3 | Codel | R132H | WT | high |
| TCGA-HT-7676-01A-11R-2403-07 | LGr3 | LGm2 | G-CIMP-high | R132H | WT | high |
| TCGA-DH-A7UT-01A-12R-A34F-07 | LGr3 | LGm1 | G-CIMP-high | R132H | WT | high |
| TCGA-VV-A829-01A-21R-A36H-07 | LGr1 | LGm3 | Codel | R132H | WT | high |
| TCGA-HT-7677-01A-11R-2256-07 | LGr1 | LGm3 | Codel | R132H | WT | high |
| TCGA-R8-A6MO-01A-11R-A33Z-07 | LGr1 | LGm3 | Codel | R132H | WT | high |
| TCGA-P5-A5EV-01A-11R-A27Q-07 | LGr3 | LGm2 | G-CIMP-high | R132H | WT | high |
| TCGA-DU-A6S7-01A-21R-A32Q-07 | LGr3 | LGm2 | G-CIMP-high | R132S | WT | high |
| TCGA-DB-5275-01A-01R-1470-07 | LGr3 | LGm2 | G-CIMP-high | R132H | WT | high |
| TCGA-S9-A6TU-01A-12R-A32Q-07 | LGr3 | LGm2 | G-CIMP-high | R132H | WT | high |
| TCGA-TQ-A7RJ-01A-11R-A33Z-07 | LGr3 | LGm2 | G-CIMP-high | R132G | WT | high |
| TCGA-HT-8113-01A-11R-2404-07 | LGr2 | LGm2 | Codel | WT | R172K | high |
| TCGA-VM-A8C8-01A-11R-A36H-07 | LGr3 | LGm2 | G-CIMP-high | R132H | WT | high |
| TCGA-S9-A7J0-01A-11R-A34F-07 | LGr1 | LGm2 | G-CIMP-high | R132S | WT | high |

| | | | | | | |
|---|---|---|---|---|---|---|
| TCGA-KT-A74X-01A-11R-A32Q-07 | LGr1 | LGm2 | Codel | R132H | WT | high |
| TCGA-HT-A5R9-01A-11R-A28M-07 | LGr1 | LGm3 | Codel | WT | R172G | high |
| TCGA-S9-A6U2-01A-21R-A33Z-07 | LGr1 | LGm3 | Codel | R132H | WT | high |
| TCGA-S9-A7J3-01A-21R-A34R-07 | LGr1 | LGm3 | Codel | R132H | WT | high |
| TCGA-DB-A75L-01A-11R-A32Q-07 | LGr3 | LGm2 | G-CIMP-high | R132H | WT | high |
| TCGA-DB-5270-01A-02R-1470-07 | LGr2 | LGm2 | G-CIMP-high | R132H | WT | high |
| TCGA-HT-8010-01A-11R-2403-07 | LGr2 | LGm2 | Codel | R132H | WT | high |
| TCGA-HT-7483-01A-11R-2027-07 | LGr3 | LGm2 | G-CIMP-high | R132G | WT | high |
| TCGA-S9-A7J1-01A-21R-A34R-07 | LGr1 | LGm3 | Codel | R132H | WT | high |
| TCGA-S9-A6WL-01A-21R-A33Z-07 | LGr2 | LGm3 | Codel | R132H | WT | high |
| TCGA-TQ-A7RI-01A-11R-A33Z-07 | LGr1 | LGm2 | Codel | R132H | WT | high |
| TCGA-RY-A847-01A-11R-A36H-07 | LGr2 | LGm2 | Codel | R132H | WT | high |
| TCGA-HT-8013-01A-11R-2403-07 | LGr3 | LGm2 | G-CIMP-high | R132H | WT | high |
| TCGA-HT-7877-01A-11R-2403-07 | LGr2 | LGm2 | Codel | R132H | WT | high |
| TCGA-DU-A76R-01A-11R-A32Q-07 | LGr3 | LGm3 | Codel | R132H | WT | high |
| TCGA-DU-7019-01A-11R-2027-07 | LGr3 | LGm2 | G-CIMP-high | R132H | WT | high |
| TCGA-S9-A7R3-01A-11R-A34R-07 | LGr3 | LGm2 | G-CIMP-high | R132H | WT | high |
| TCGA-HW-7490-01A-11R-2027-07 | LGr3 | LGm2 | G-CIMP-high | R132H | WT | high |

| | | | | | | |
|---|---|---|---|---|---|---|
| TCGA-HW-8320-01A-11R-2404-07 | LGr3 | LGm2 | G-CIMP-high | R132H | WT | high |
| TCGA-S9-A6U9-01A-11R-A32Q-07 | LGr3 | LGm2 | G-CIMP-high | R132C | WT | high |
| TCGA-TQ-A7RR-01A-21R-A34F-07 | LGr3 | LGm1 | G-CIMP-high | R132H | WT | high |
| TCGA-HT-7902-01A-12R-2403-07 | LGr3 | LGm1 | G-CIMP-high | R132H | WT | high |
| TCGA-E1-5302-01A-01R-1470-07 | LGr3 | LGm2 | G-CIMP-high | R132H | WT | high |
| TCGA-HT-7482-01A-11R-2027-07 | LGr3 | LGm2 | G-CIMP-high | R132G | WT | high |
| TCGA-FG-A60K-01A-11R-A29R-07 | LGr1 | LGm2 | Codel | R132H | WT | high |
| TCGA-VM-A8CF-01A-11R-A36H-07 | LGr3 | LGm2 | G-CIMP-high | R132H | WT | high |
| TCGA-DB-5281-01A-01R-1470-07 | LGr3 | LGm2 | G-CIMP-high | R132H | WT | high |
| TCGA-S9-A6TS-01A-12R-A33Z-07 | LGr3 | LGm2 | G-CIMP-high | R132H | WT | high |
| TCGA-QH-A6X3-01A-21R-A32Q-07 | LGr3 | LGm2 | G-CIMP-high | R132H | WT | high |
| TCGA-P5-A780-01A-12R-A32Q-07 | LGr3 | LGm2 | G-CIMP-high | R132H | WT | high |
| TCGA-DB-A75K-01A-11R-A32Q-07 | LGr1 | LGm3 | Codel | R132H | WT | high |
| TCGA-CS-6666-01A-11R-1896-07 | LGr3 | LGm2 | G-CIMP-high | R132C | WT | high |
| TCGA-DU-5855-01A-11R-1708-07 | LGr3 | LGm2 | G-CIMP-high | R132H | WT | high |
| TCGA-TQ-A7RG-01A-11R-A33Z-07 | LGr1 | LGm2 | Codel | R132H | WT | high |
| TCGA-DB-5277-01A-01R-1470-07 | LGr3 | LGm1 | G-CIMP-high | R132H | WT | high |
| TCGA-DU-7010-01A-11R-2027-07 | LGr3 | LGm1 | G-CIMP-low | R132H | WT | high |

| | | | | | | |
|---|---|---|---|---|---|---|
| TCGA-FG-8191-01A-11R-2256-07 | LGr3 | LGm2 | G-CIMP-high | R132H | WT | high |
| TCGA-CS-4942-01A-01R-1470-07 | LGr3 | LGm2 | G-CIMP-high | R132H | WT | high |
| TCGA-DB-A4XF-01A-11R-A27Q-07 | LGr3 | LGm2 | G-CIMP-high | R132C | WT | high |
| TCGA-HT-A5R7-01A-11R-A28M-07 | LGr2 | LGm1 | G-CIMP-high | R132H | WT | high |
| TCGA-DB-A4XB-01A-11R-A26U-07 | LGr3 | LGm1 | G-CIMP-high | R132H | WT | high |
| TCGA-HT-A74J-01A-12R-A32Q-07 | LGr3 | LGm2 | G-CIMP-high | R132H | WT | high |
| TCGA-DH-A66D-01A-11R-A31N-07 | LGr3 | LGm2 | G-CIMP-high | R132H | WT | high |
| TCGA-DU-7304-01A-12R-2090-07 | LGr3 | LGm2 | G-CIMP-high | R132G | WT | high |
| TCGA-QH-A6CW-01A-11R-A32Q-07 | LGr3 | LGm2 | G-CIMP-high | R132H | WT | high |
| TCGA-TQ-A7RO-01A-11R-A33Z-07 | LGr1 | LGm3 | Codel | WT | R172K | high |
| TCGA-VV-A86M-01A-11R-A36H-07 | LGr3 | LGm2 | G-CIMP-high | R132H | WT | high |
| TCGA-CS-6290-01A-11R-1708-07 | LGr3 | LGm2 | G-CIMP-high | R132H | WT | high |
| TCGA-DU-5849-01A-11R-1708-07 | LGr2 | LGm3 | Codel | WT | R172K | high |
| TCGA-HT-8109-01A-11R-2404-07 | LGr2 | LGm3 | Codel | R132H | WT | high |
| TCGA-HT-A5R5-01A-11R-A28M-07 | LGr4 | LGm2 | G-CIMP-high | R132H | WT | high |
| TCGA-IK-8125-01A-11R-2256-07 | LGr2 | LGm3 | Codel | R132H | WT | high |
| TCGA-FG-A60J-01A-11R-A28M-07 | LGr3 | LGm2 | G-CIMP-high | R132H | WT | high |
| TCGA-P5-A731-01A-11R-A32Q-07 | LGr3 | LGm2 | G-CIMP-high | R132H | WT | high |

| | | | | | | |
|---|---|---|---|---|---|---|
| TCGA-DB-A64P-01A-11R-A29R-07 | LGr1 | LGm3 | Codel | R132H | WT | high |
| TCGA-DU-A5TS-01A-11R-A28M-07 | LGr3 | LGm2 | G-CIMP-high | R132H | WT | high |
| TCGA-DU-8167-01A-11R-2256-07 | LGr3 | LGm2 | G-CIMP-high | R132H | WT | high |
| TCGA-HT-7879-01A-11R-2403-07 | LGr3 | LGm2 | G-CIMP-high | R132H | WT | high |
| TCGA-DH-A669-01A-12R-A31N-07 | LGr1 | LGm3 | Codel | R132H | WT | high |
| TCGA-HT-7477-01B-11R-A28M-07 | LGr3 | LGm1 | G-CIMP-high | R132H | WT | high |
| TCGA-WY-A858-01A-11R-A36H-07 | LGr3 | LGm2 | G-CIMP-high | R132H | WT | high |
| TCGA-HT-7607-01A-11R-2090-07 | LGr2 | LGm3 | Codel | R132H | WT | high |
| TCGA-HT-A4DV-01A-11R-A26U-07 | LGr1 | LGm2 | Codel | R132H | WT | high |
| TCGA-HT-7686-01A-11R-2256-07 | LGr3 | LGm1 | G-CIMP-high | R132H | WT | high |
| TCGA-S9-A7IY-01A-11R-A34F-07 | LGr3 | LGm2 | Codel | R132H | WT | high |
| TCGA-S9-A7IZ-01A-11R-A34F-07 | LGr3 | LGm2 | G-CIMP-high | R132H | WT | high |
| TCGA-TM-A84Q-01A-11R-A36H-07 | LGr3 | LGm2 | G-CIMP-high | R132H | WT | high |
| TCGA-FG-A6J3-01A-11R-A31N-07 | LGr3 | LGm1 | G-CIMP-low | R132H | WT | high |
| TCGA-HT-A74O-01A-11R-A32Q-07 | LGr3 | LGm2 | G-CIMP-high | R132G | WT | high |
| TCGA-HT-7476-01A-11R-2027-07 | LGr3 | LGm2 | G-CIMP-high | WT | R172K | high |
| TCGA-E1-A7Z3-01A-11R-A34R-07 | LGr2 | LGm2 | G-CIMP-high | R132H | WT | high |
| TCGA-DU-A6S2-01A-21R-A32Q-07 | LGr2 | LGm2 | Codel | R132H | WT | high |

| | | | | | | |
|---|---|---|---|---|---|---|
| TCGA-DU-6397-01A-11R-1708-07 | LGr1 | LGm3 | Codel | R132H | WT | high |
| TCGA-DU-7301-01A-11R-2090-07 | LGr3 | LGm2 | G-CIMP-high | R132H | WT | high |
| TCGA-TM-A84O-01A-11R-A36H-07 | LGr1 | LGm3 | Codel | R132H | WT | high |
| TCGA-DU-8166-01A-11R-2256-07 | LGr3 | LGm2 | G-CIMP-high | R132H | WT | high |
| TCGA-S9-A6WP-01A-12R-A34F-07 | LGr1 | LGm3 | Codel | R132H | WT | high |
| TCGA-E1-A7YV-01A-11R-A34R-07 | LGr1 | LGm1 | G-CIMP-low | R132H | WT | high |
| TCGA-DU-A7TG-01A-21R-A34R-07 | LGr2 | LGm1 | G-CIMP-high | WT | WT | high |
| TCGA-FG-5965-01B-11R-1896-07 | LGr3 | LGm2 | G-CIMP-high | R132H | WT | high |
| TCGA-HW-8322-01A-11R-2404-07 | LGr1 | LGm2 | Codel | R132H | WT | high |
| TCGA-DB-A4XA-01A-11R-A26U-07 | LGr1 | LGm2 | Codel | R132H | WT | high |
| TCGA-DH-A66B-01A-11R-A29R-07 | LGr3 | LGm2 | G-CIMP-high | R132H | WT | high |
| TCGA-P5-A736-01A-11R-A32Q-07 | LGr3 | LGm2 | G-CIMP-high | R132H | WT | high |
| TCGA-FG-A4MX-01A-11R-A26U-07 | LGr3 | LGm2 | G-CIMP-high | R132H | WT | high |
| TCGA-DU-7300-01A-21R-2090-07 | LGr2 | LGm3 | Codel | R132H | WT | high |
| TCGA-TM-A84L-01A-11R-A36H-07 | LGr3 | LGm2 | G-CIMP-high | R132H | WT | high |
| TCGA-S9-A7R4-01A-12R-A34R-07 | LGr3 | LGm2 | G-CIMP-high | R132H | WT | high |
| TCGA-WY-A85B-01A-11R-A36H-07 | LGr3 | LGm2 | G-CIMP-high | R132G | WT | high |
| TCGA-HT-7693-01A-11R-2256-07 | LGr3 | LGm2 | G-CIMP-high | R132C | WT | high |

| | | | | | | |
|---|---|---|---|---|---|---|
| TCGA-S9-A6TW-01A-12R-A32Q-07 | LGr1 | LGm3 | Codel | R132H | WT | high |
| TCGA-VM-A8CH-01A-12R-A36H-07 | LGr3 | LGm2 | G-CIMP-high | R132C | WT | high |
| TCGA-FG-5964-01A-11R-1708-07 | LGr3 | LGm3 | Codel | R132H | WT | high |
| TCGA-E1-A7YE-01A-11R-A34F-07 | LGr3 | LGm1 | G-CIMP-low | R132H | WT | high |
| TCGA-HW-8321-01A-11R-2404-07 | LGr3 | LGm2 | G-CIMP-high | R132H | WT | high |
| TCGA-HT-8111-01A-11R-2404-07 | LGr3 | LGm1 | G-CIMP-high | R132H | WT | high |
| TCGA-DU-A5TU-01A-11R-A28M-07 | LGr3 | LGm3 | G-CIMP-high | R132H | WT | high |
| TCGA-HT-8105-01A-11R-2404-07 | LGr2 | LGm3 | Codel | R132H | WT | high |
| TCGA-HT-7681-01A-11R-2403-07 | LGr2 | LGm2 | Codel | WT | R172K | high |
| TCGA-DU-A7T8-01A-21R-A34R-07 | LGr3 | LGm2 | G-CIMP-high | R132H | WT | high |
| TCGA-DU-7015-01A-11R-2027-07 | LGr3 | LGm2 | G-CIMP-high | R132H | WT | high |
| TCGA-S9-A6TZ-01A-21R-A32Q-07 | LGr3 | LGm2 | G-CIMP-high | R132H | WT | high |
| TCGA-FG-A710-01A-12R-A33Z-07 | LGr1 | LGm3 | Codel | R132H | WT | high |
| TCGA-TQ-A7RH-01A-12R-A34F-07 | LGr3 | LGm2 | G-CIMP-high | R132H | WT | high |
| TCGA-HT-7472-01A-11R-2027-07 | LGr3 | LGm2 | G-CIMP-high | R132H | WT | high |
| TCGA-DU-A5TP-01A-11R-A28M-07 | LGr3 | LGm1 | G-CIMP-high | R132H | WT | high |
| TCGA-HW-A5KM-01A-11R-A27Q-07 | LGr3 | LGm2 | G-CIMP-high | R132H | WT | high |
| TCGA-FN-7833-01A-11R-2090-07 | LGr3 | LGm2 | G-CIMP-high | R132H | WT | high |

| | | | | | | |
|---|---|---|---|---|---|---|
| TCGA-DB-A64V-01A-11R-A29R-07 | LGr3 | LGm3 | Codel | R132H | WT | high |
| TCGA-DH-5142-01A-01R-1470-07 | LGr3 | LGm1 | G-CIMP-high | R132H | WT | high |
| TCGA-HT-8108-01A-11R-2404-07 | LGr3 | LGm2 | G-CIMP-high | R132H | WT | high |
| TCGA-HT-A615-01A-11R-A29R-07 | LGr1 | LGm2 | Codel | R132H | WT | high |
| TCGA-DU-8163-01A-11R-2256-07 | LGr3 | LGm2 | G-CIMP-high | R132H | WT | high |
| TCGA-DB-A64S-01A-11R-A29R-07 | LGr3 | LGm2 | G-CIMP-high | R132C | WT | high |
| TCGA-DU-5872-01A-11R-1708-07 | LGr3 | LGm2 | G-CIMP-high | R132H | WT | high |
| TCGA-P5-A5EU-01A-11R-A27Q-07 | LGr3 | LGm1 | G-CIMP-low | R132H | WT | high |
| TCGA-P5-A5EZ-01A-11R-A27Q-07 | LGr3 | LGm2 | G-CIMP-high | R132C | WT | high |
| TCGA-S9-A7R7-01A-11R-A34R-07 | LGr3 | LGm1 | G-CIMP-high | R132H | WT | high |
| TCGA-DB-A4XC-01A-11R-A26U-07 | LGr3 | LGm2 | G-CIMP-high | R132H | WT | high |
| TCGA-FG-8186-01A-11R-2256-07 | LGr1 | LGm2 | Codel | R132H | WT | high |
| TCGA-S9-A6U5-01A-12R-A33Z-07 | LGr1 | LGm2 | Codel | R132H | WT | high |
| TCGA-HT-7687-01A-11R-2256-07 | LGr2 | LGm3 | Codel | R132H | WT | high |
| TCGA-DU-A7TA-01A-11R-A33Z-07 | LGr3 | LGm2 | G-CIMP-high | WT | R172M | high |
| TCGA-S9-A89Z-01A-11R-A36H-07 | LGr3 | LGm2 | G-CIMP-high | R132H | WT | high |
| TCGA-HT-8114-01A-11R-2404-07 | LGr3 | LGm2 | G-CIMP-high | R132H | WT | high |
| TCGA-E1-A7YK-01A-11R-A34F-07 | LGr3 | LGm1 | G-CIMP-high | R132H | WT | high |

| | | | | | | |
|---|---|---|---|---|---|---|
| TCGA-DU-7011-01A-11R-2027-07 | LGr3 | LGm2 | G-CIMP-high | R132H | WT | high |
| TCGA-HT-7690-01A-11R-2256-07 | LGr3 | LGm2 | G-CIMP-high | R132H | WT | high |
| TCGA-TQ-A7RW-01A-11R-A33Z-07 | LGr3 | LGm2 | G-CIMP-high | R132H | WT | high |
| TCGA-FG-7634-01A-11R-2090-07 | LGr1 | LGm2 | Codel | R132H | WT | high |
| TCGA-S9-A6TV-01A-12R-A34R-07 | LGr3 | LGm1 | G-CIMP-high | R132H | WT | high |
| TCGA-DH-A66G-01A-21R-A31N-07 | | LGm2 | G-CIMP-high | R132H | WT | high |
| TCGA-HT-7601-01A-11R-2090-07 | LGr3 | LGm1 | G-CIMP-high | R132H | WT | high |
| TCGA-HT-A61B-01A-11R-A29R-07 | LGr3 | LGm2 | G-CIMP-high | R132H | WT | high |
| TCGA-HT-7478-01A-11R-2027-07 | LGr3 | LGm2 | G-CIMP-high | R132H | WT | high |
| TCGA-HT-7471-01A-11R-2256-07 | LGr1 | LGm3 | Codel | R132H | WT | high |
| TCGA-HT-7858-01A-11R-2403-07 | LGr3 | LGm2 | G-CIMP-high | R132S | WT | high |
| TCGA-DB-A64L-01A-11R-A29R-07 | LGr2 | LGm3 | Codel | R132H | WT | high |
| TCGA-DU-A5TR-01A-11R-A28M-07 | LGr3 | LGm2 | G-CIMP-high | R132S | WT | high |
| TCGA-DU-7007-01A-11R-2027-07 | LGr3 | LGm2 | G-CIMP-high | R132H | WT | high |
| TCGA-DU-6396-01A-11R-1708-07 | LGr3 | LGm1 | G-CIMP-high | R132H | WT | high |
| TCGA-P5-A5EX-01A-12R-A28M-07 | LGr4 | LGm2 | Codel | R132H | WT | high |
| TCGA-DU-5853-01A-11R-1896-07 | LGr3 | LGm2 | G-CIMP-high | R132H | WT | high |
| TCGA-S9-A6WN-01A-12R-A33Z-07 | LGr4 | LGm3 | Codel | R132H | WT | high |

| | | | | | | |
|---|---|---|---|---|---|---|
| TCGA-P5-A72U-01A-31R-A32Q-07 | LGr4 | LGm4 | Classic-like | WT | WT | high |
| TCGA-HT-8018-01A-11R-2404-07 | LGr2 | LGm1 | G-CIMP-high | R132H | WT | high |
| TCGA-S9-A6WG-01A-11R-A33Z-07 | LGr3 | LGm2 | G-CIMP-high | R132H | WT | high |
| TCGA-TM-A84F-01A-11R-A36H-07 | LGr3 | LGm1 | G-CIMP-high | R132H | WT | high |
| TCGA-HT-7473-01A-11R-2027-07 | LGr3 | LGm2 | G-CIMP-high | R132H | WT | high |
| TCGA-HT-8563-01A-11R-2404-07 | LGr4 | LGm1 | G-CIMP-high | R132H | WT | high |
| TCGA-HT-7616-01A-11R-2256-07 | LGr1 | LGm3 | Codel | R132H | WT | high |

### Supplementary Figures

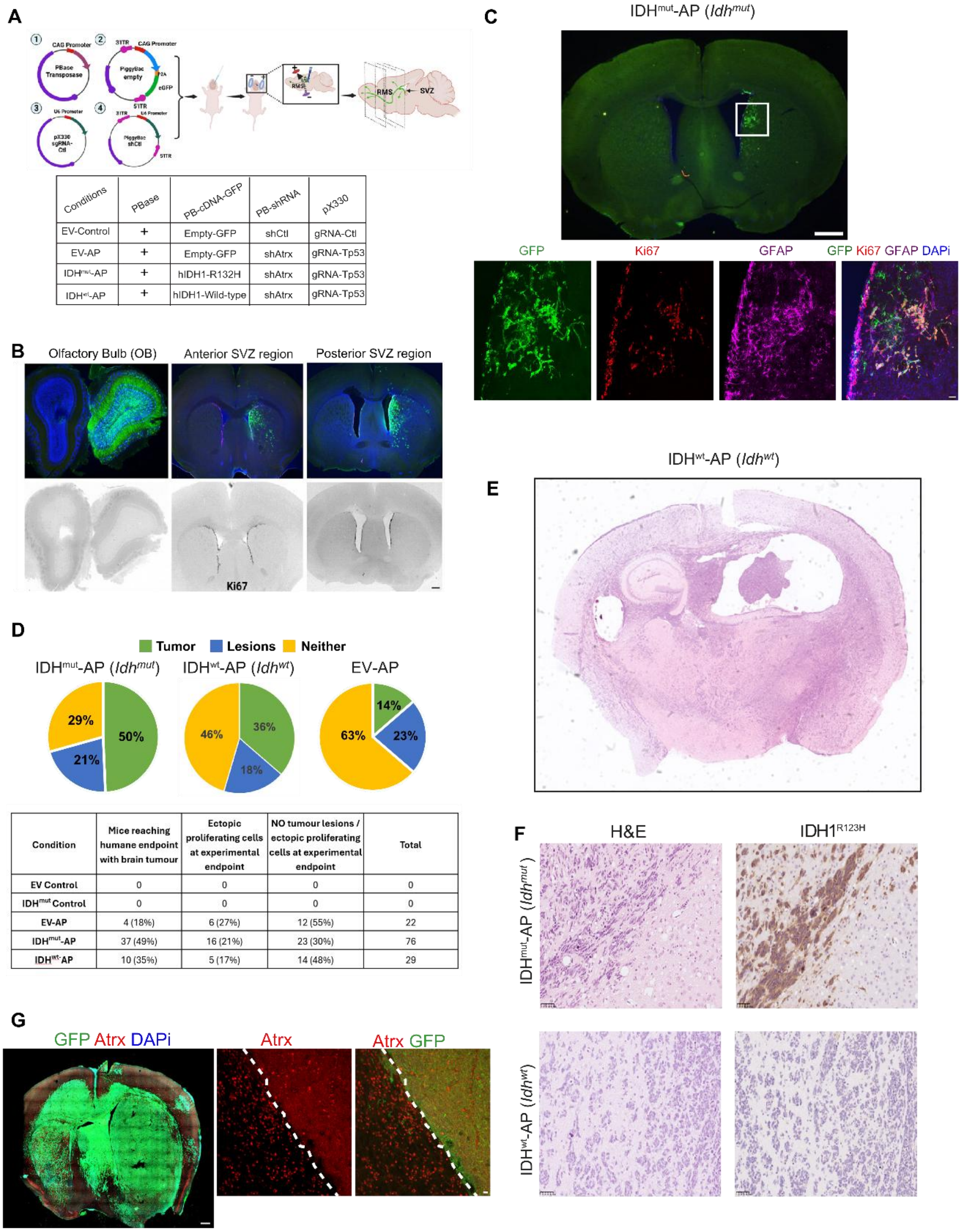

| Conditions | PBase | PB-cDNA-GFP | PB-shRNA | pX330 |
| --- | --- | --- | --- | --- |
| EV-Control | + | Empty-GFP | shCtl | gRNA-Ctl |
| EV-AP | + | Empty-GFP | shAtrx | gRNA-Tp53 |
| $IDH^{mut}$-AP | + | hIDH1-R132H | shAtrx | gRNA-Tp53 |
| $IDH^{wt}$-AP | + | hIDH1-Wild-type | shAtrx | gRNA-Tp53 |

| Condition | Mice reaching humane endpoint with brain tumour | Ectopic proliferating cells at experimental endpoint | NO tumour lesions / ectopic proliferating cells at experimental endpoint | Total |
| --- | --- | --- | --- | --- |
| **EV Control** | 0 | 0 | 0 | 0 |
| **$IDH^{mut}$ Control** | 0 | 0 | 0 | 0 |
| **EV-AP** | 4 (18%) | 6 (27%) | 12 (55%) | 22 |
| **$IDH^{mut}$-AP** | 37 (49%) | 16 (21%) | 23 (30%) | 76 |
| **$IDH^{wt-}$AP** | 10 (35%) | 5 (17%) | 14 (48%) | 29 |

**Figure S1. Concomitant expression of mutant IDH1 or wild-type IDH1 with loss of p53 and Atrx expression drives gliomagenesis. A.** Top, schematic of the process of targeting NPC/NSCs in postnatal pups, followed by the analysis of brain regions with coronal sectioning. Bottom, table of the different plasmid combination alongside annotations of the different conditions. **B.** Coronal sections of brain tissue (50μm) from EV-Control condition with 3 different regions from 1-month-old mouse brain. Top, IF staining displaying the pattern of growth of targeted GFP-positive cells along the RMS development axis. Bottom, B/W images displaying Ki67-positive cells limited to the SVZ along the ventricles (n=4 mice brains). **C.** Coronal sections of brain tissue (50µm) from $IDH^{mut}$-AP condition at 4-5 months post-PE with IF staining displaying GFP-positive cells. The white box outlines an ectopic proliferative lesion, which is displayed in the 20X IF images with the different markers. The image is representative of results from 5 mouse brains analyzed at similar time points. Scale 50µm. **D.** Summary of outcomes of all the mice in the Kaplan-Meier survival analysis in Figure 1C. Green indicates the mice that reached the humane endpoint. The remaining mice did not succumb to the brain tumors but reached the experimental endpoint of 550 days and were classified as having ectopic lesions (blue) or no evidence of brain tumors or ectopic lesions (yellow). **E.** H&E brain image of $IDH^{wt}$-AP from 12 months post-PE. The image is representative of results from 5 mouse brains analyzed at similar time points. **F.** IHC staining with $\text{IDH1}^{\text{R132H}}$-specific antibody (Dianova Cat# DIA-H09) on brain sections (10µm) from $IDH^{mut}$-AP and $IDH^{wt}$-AP. Images are representative of results from 5 mouse brains for each genotype analyzed at similar time points. **G.** Confocal tile scan image of 50µm coronal section from an $\text{IDH}^{\text{mut}}$-AP mouse at 9 months post PE, stained by IF for GFP and Atrx and with DAPI. The GFP staining indicates diffuse tumors. Scale 10mm. Right, 20X, a section from the same brain showing Atrx negativity in GFP+ cells. Images are representative of results from 6 mouse brains at similar time points.

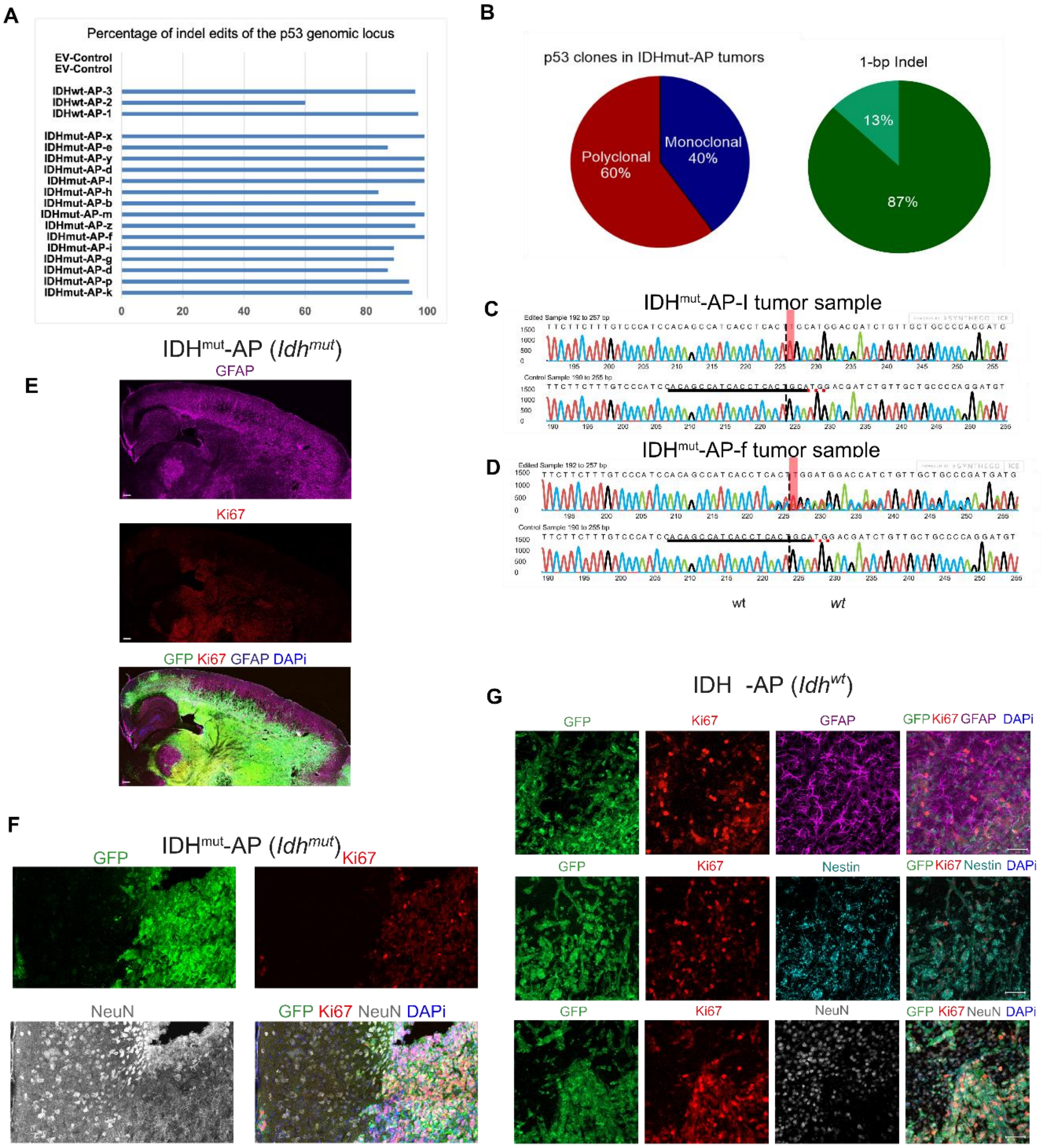

**Figure S2. Tumor clonality and immunofluorescence-based characterization of *$IDH^{wt-}$ and $IDH^{mut}$-AP tumors***. A. Sanger sequencing summarized from samples listed in the Table S1. The bar chart represents the percentage of indels detected at the p53 genomic locus around the gRNA target sites. **B.** Pie-charts displaying the clonality and types of indel edits of the p53 genomic locus in the $IDH^{mut}$-AP tumor samples (n=15 mice). **C.** Sanger sequencing trace showing a representative tumor sample with 1 base (T) (highlighted) added near the gRNA PAM site of the p53 genomic locus. **D.** Sanger sequencing trace showing a representative tumor sample with 2 clones with different bases (T, A) (highlighted) added near the gRNA PAM site of the p53 genomic locus. **E.** IF images of GFP, Ki67, and GFAP, along with DAPi staining, on 50µm sagittal sections of $IDH^{mut}$-AP fixed brain tissue from 9-14 months post-PE (n=5). Tile scans were generated using confocal microscopy. Images are representative of results from 5 mice. Scale 10mm. **F.** IF images of GFP, Ki67, NeuN, along with DAPi staining, on 50µm sagittal sections of $IDH^{mut}$-AP fixed brain tissue from 9-14 months post-PE. Tile scans were generated using confocal microscopy. Scale 1mm. **G.** IF images GFP, Ki67, GFAP, Nestin, NeuN, along with DAPi staining, on 50µm sagittal sections of $IDH^{wt}$-AP fixed brain tissue from 10-15 months post-PE (n=5). Tile scans were generated using confocal microscopy. Images are representative of results from 5 mice. Scale 50µm.

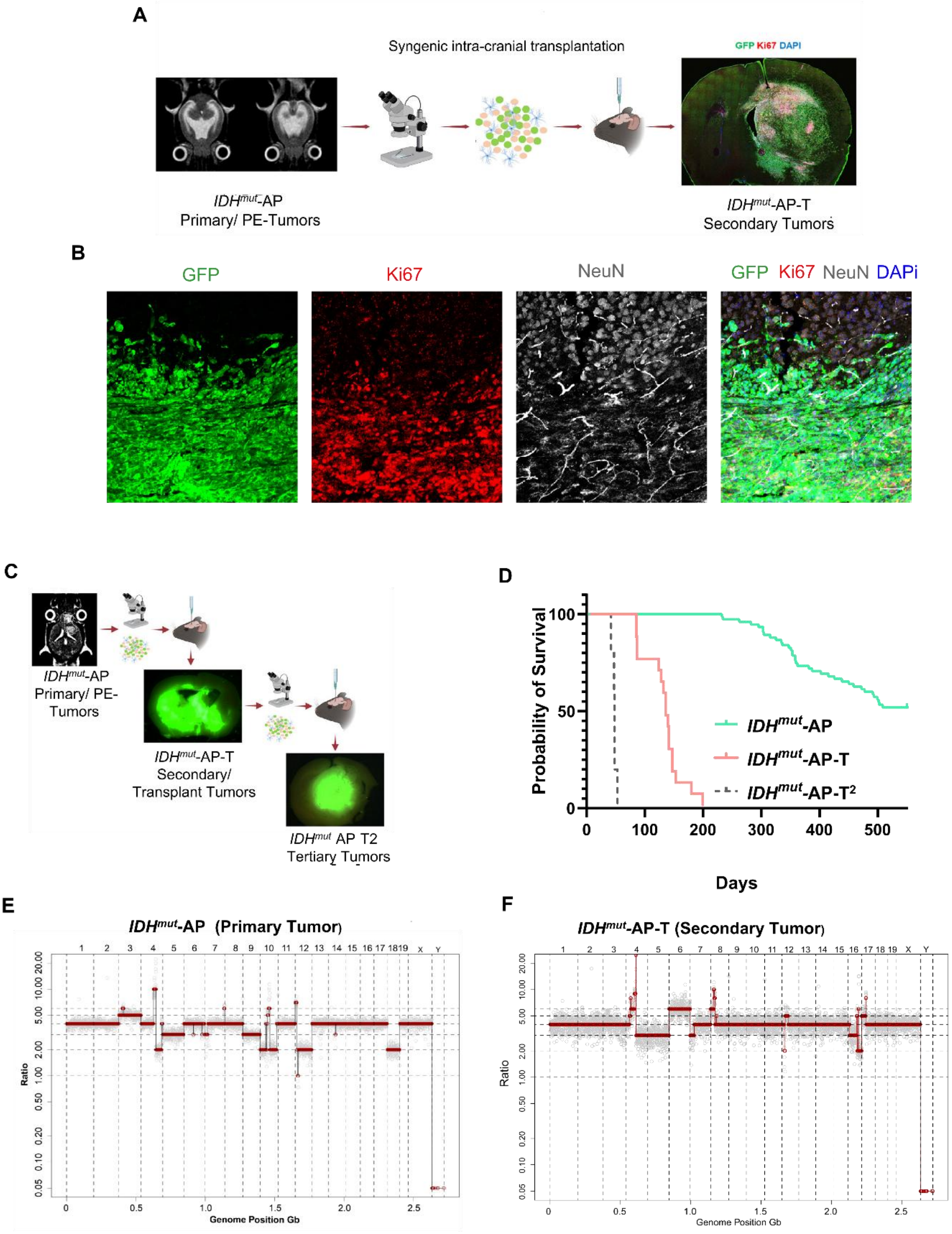

**Figure S3. Tumors from syngeneic transplant model recapitulate primary tumor morphology and CNAs. A.** Experimental schematic. After microdissection, 1*10e5 primary tumor cells (the majority GFP-positive) were injected intra-cranially into secondary Bl/6 recipient mice. **B.** IF staining of $IDH^{mut}$-AP-T coronal sections (50μm) of $IDH^{mut}$-AP-T mouse brains. GFP-green, Ki67-red, NeuN-grey, DAPI-blue. Images shown are representative of results from 5 mice analyzed at similar time points. Scale-50μm. **C.**

Schematic of serial transplantation of primary tumor cells into secondary followed by tertiary Bl/6 recipient mice via intra-cranial injections. In each case, tumors were micro-dissected, then 1*10e5 cells (the majority GFP-positive) were transplanted. **D.** Kaplan–Meier survival curve comparing primary, secondary, and tertiary tumors. The primary ($\mathrm{IDH}^{\mathrm{mut}}$-AP) and secondary ($IDH^{mut}$-AP-T) mice are the same as those shown in Figure 2B. The tertiary mice ($IDH^{mut}$-AP-$\mathrm{T}^2$; n=5), which were subjected to transplant of the $IDH^{mut}$-AP-T tumor cells, all reached the humane endpoint (median survival 45 days). **E.** Polyploid plot of the genome-wide copy-number profile of the 18 $IDH^{mut}$-AP tumors. **F.** Polyploid plot of the genome-wide copy-number profile of the 4 $IDH^{mut}$-AP-T tumors.

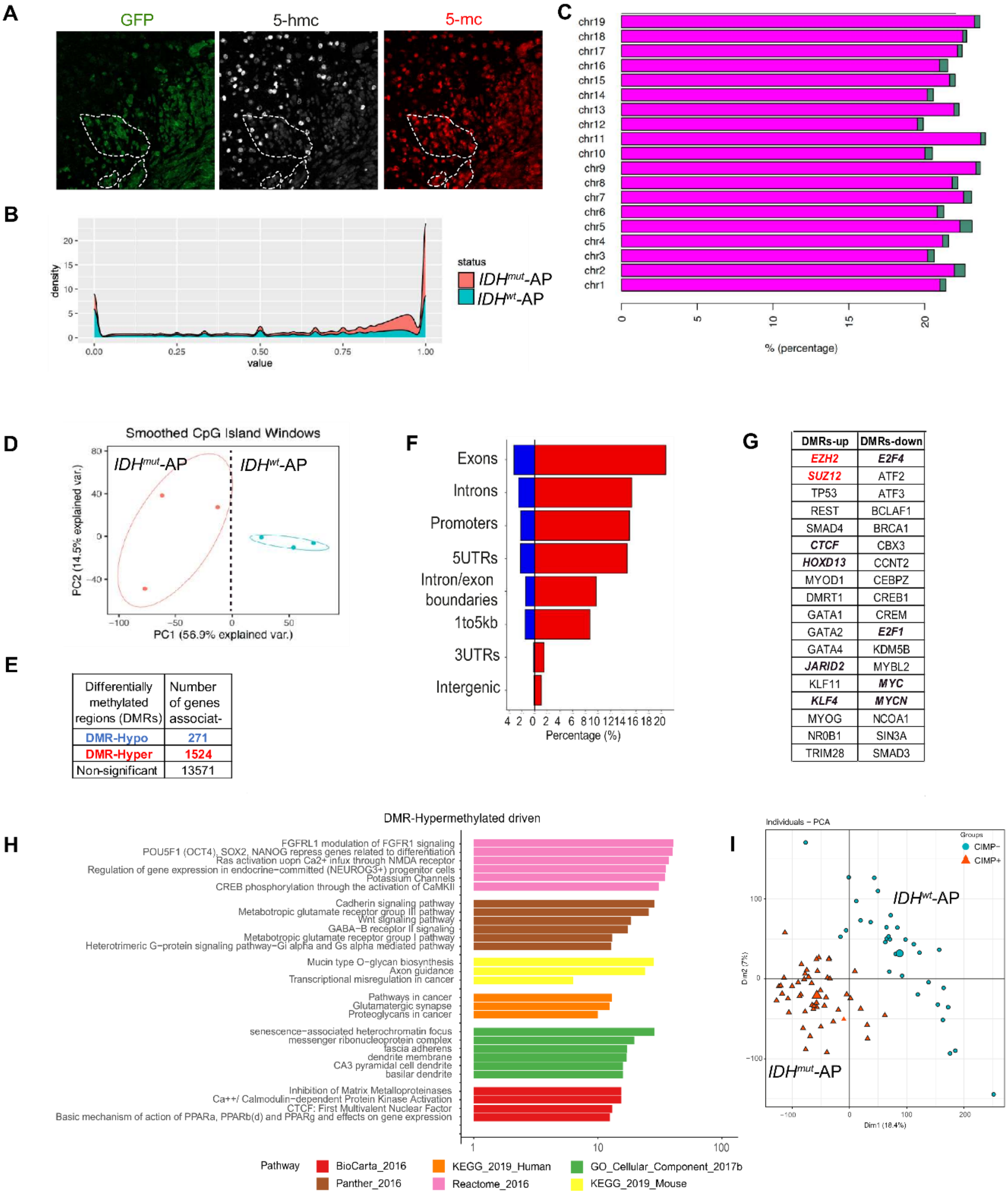

**E**

| Differentially methylated regions (DMRs) | Number of genes associat- |
| --- | --- |
| **DMR-Hypo** | **271** |
| **DMR-Hyper** | **1524** |
| Non-significant | 13571 |

**G**

| DMRs-up | DMRs-down |
| --- | --- |
| ***EZH2*** | ***E2F4*** |
| ***SUZ12*** | ATF2 |
| TP53 | ATF3 |
| REST | BCLAF1 |
| SMAD4 | BRCA1 |
| ***CTCF*** | CBX3 |
| ***HOXD13*** | CCNT2 |
| MYOD1 | CEBPZ |
| DMRT1 | CREB1 |
| GATA1 | CREM |
| GATA2 | ***E2F1*** |
| GATA4 | KDM5B |
| ***JARID2*** | MYBL2 |
| KLF11 | ***MYC*** |
| ***KLF4*** | ***MYCN*** |
| MYOG | NCOA1 |
| NR0B1 | SIN3A |
| TRIM28 | SMAD3 |

**Figure S4. Epigenetic murine profiling resembles human $IDH^{mut}$ gliomas. A.** $IDH^{mut}$-AP brain paraffin-embedded sections (5µm) stained using IF for GFP, 5-hmc, and 5-mc. Dotted white lines outline tumor area with comparative staining. Images are representative of results from 4 mice. Scale 50µm. **B.** Density plot displaying methylation beta values comparing brain tissue from $IDH^{wt}$-AP (n=3) in blue and $IDH^{mut}$-AP (n=3) in red. **C.** Methylation percentage on each chromosome from $IDH^{mut}$-AP tumor tissue (pink) and $IDH^{wt}$-AP tumor tissue (green). **D.** PCA plot displaying the difference in CpG methylation profiles in $IDH^{mut}$-AP (red dots) compared to $IDH^{wt}$-AP (blue dots). **E.** Table of number of genes associated with the differentially methylated regions (DMRs) for $IDH^{mut}$-AP *vs.*

$IDH^{wt}$-AP tumor tissue identified in volcano plot in Figure 3C. **F.** Bar plot displaying the percentage of the hypermethylated-DMRs (red) and hypomethylated-DMRs (blue) linked to the mentioned different genomic regions in the $IDH^{mut}$-AP tumors. **G.** List of top transcription factors identified from their predicted gene targets located within the DMRs in panel C. Essential components of the PRC2 complex are shown in red. **H.** Pathway analysis identifying biological programs based on the DMR-hypermethylated genes identified in the $IDH^{mut}$-AP tumors. **I.** Methylation PCA plot of patient tumors annotated by Turcan et al. 2012 [26] (N=81) and clustered using the mouse $IDH^{mut}$-AP DMR signature. Triangles denote CIMP+ samples, circles CIMP- samples. The larger triangle and circle denote the centroids of the CIMP+ and CIMP- groups, respectively.

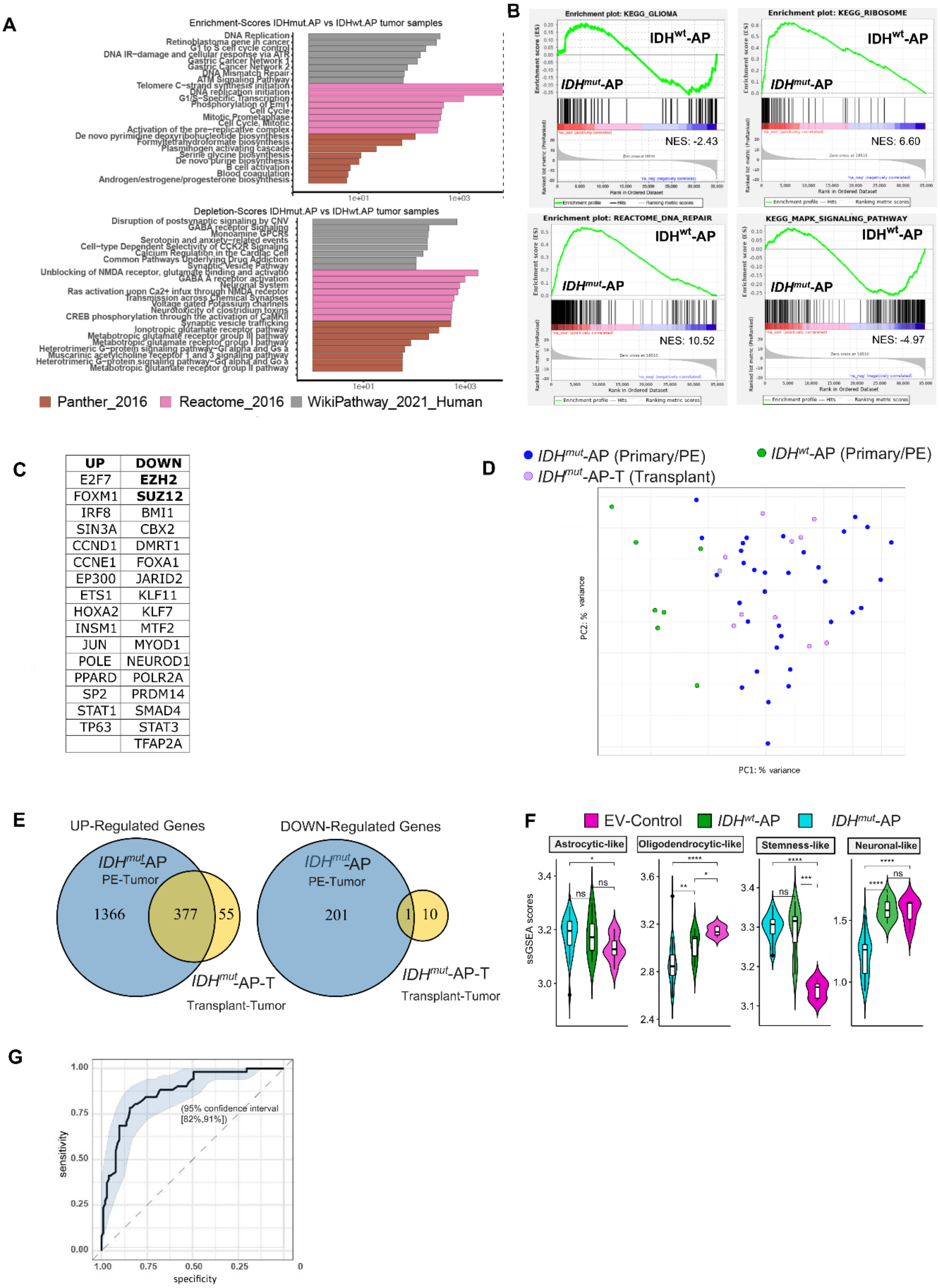

| UP | DOWN |
| --- | --- |
| E2F7 | **EZH2** |
| FOXM1 | **SUZ12** |
| IRF8 | BMI1 |
| SIN3A | CBX2 |
| CCND1 | DMRT1 |
| CCNE1 | FOXA1 |
| EP300 | JARID2 |
| ETS1 | KLF11 |
| HOXA2 | KLF7 |
| INSM1 | MTF2 |
| JUN | MYOD1 |
| POLE | NEUROD1 |
| PPARD | POLR2A |
| SP2 | PRDM14 |
| STAT1 | SMAD4 |
| TP63 | STAT3 |
| | TFAP2A |

**Figure S5. Differences in global transcriptomic profiles between $IDH^{mut}$-AP-(T) compared to $IDH^{wt}$-AP murine gliomas. A.** Pathway analysis identifying different biological programs based on the significantly differentially expressed genes (DESeq2) identified from RNA sequencing (RNA-seq) analysis comparing $IDH^{mut}$-AP to $IDH^{wt}$-AP tumor tissue. **B.** Gene set enrichment analysis (GSEA) plots for $IDH^{mut}$-AP versus $IDH^{wt}$-AP for the indicated gene sets from the KEGG and REACTOME databases. **C**. Top transcription factors identified from the DESeq2 list comparing $IDH^{mut}$-AP to $IDH^{wt}$-AP tumor tissue, based on their predicted targets. **D.** PCA-plot of results from RNA-seq analysis, displaying the co-clustering of $IDH^{mut}$-AP and $IDH^{mut}$-AP-T tumor samples, both distinct from $IDH^{wt}$-AP. **E.** Venn diagram representing the overlap between the DEGs identified from RNA-seq analysis of the tumor samples of $IDH^{mut}$-AP vs $IDH^{wt}$-AP and of $IDH^{mut}$-AP-T vs $IDH^{wt}$-AP. **F.** Violin plots displaying ssGSEA scores for signatures curated from literature reviews [66, 93, 68] applied to the murine normal brain (EV-Control) and to $IDH^{wt}$-AP and $IDH^{mut}$-AP tumors**. G.** Receiver operating characteristic (ROC)-random Forest plot displaying the accuracy of correctly predicting triple-mutant (i.e. $IDH^{mut}$; $ATRX^{def}$; $p53^{def}$) versus the rest of LGG/glioblastoma multiforme patients employing the $IDH^{mut}$-AP mouse model-derived transcriptional signature (mIDH-A).

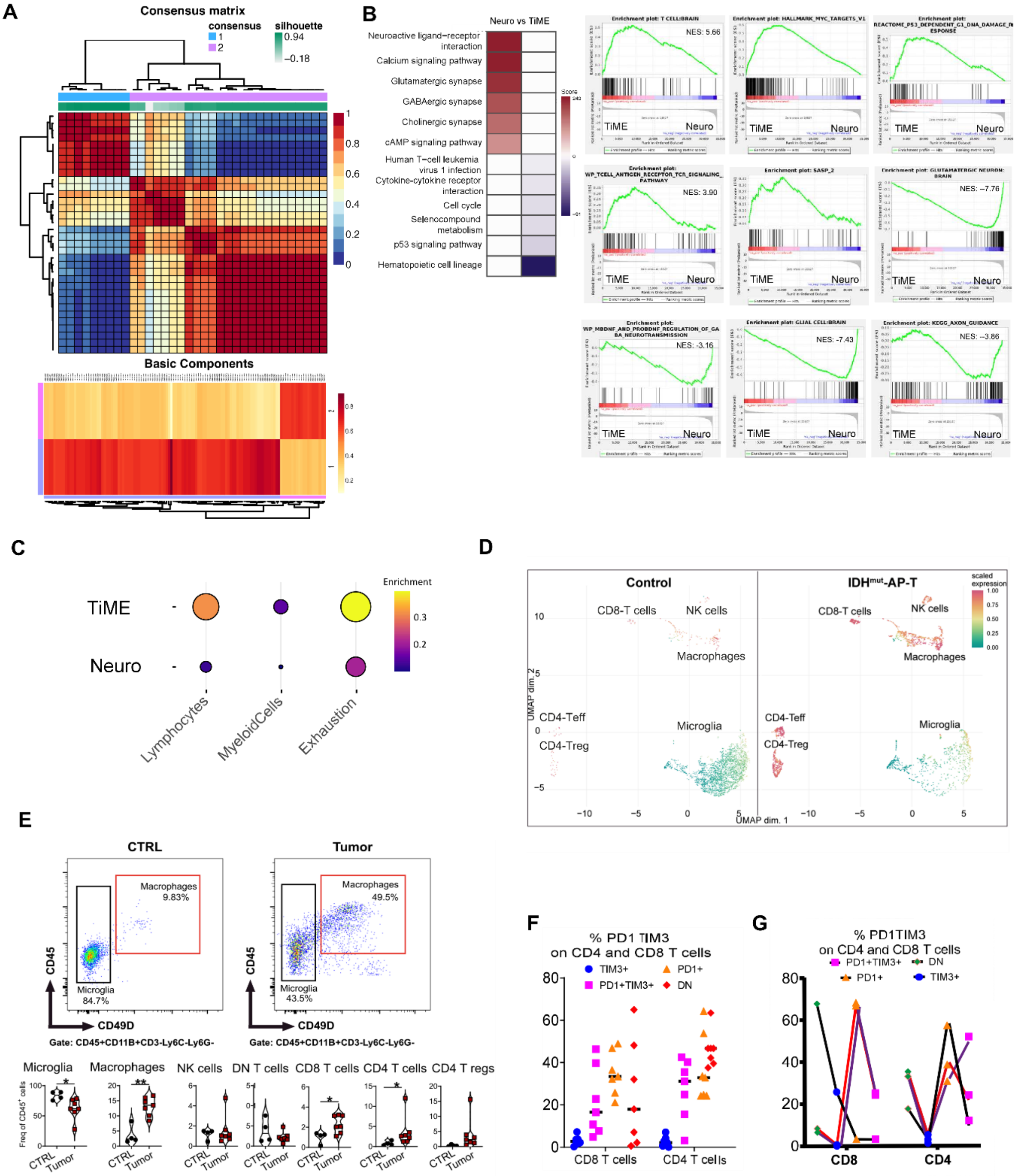

**Figure S6. Two biologically distinct subgroups (*TiME* and *Neuro*) identified with differences in immune microenvironment in murine $IDH^{mut}$-AP-(T) tumors. A.** Non-negative Matrix Factorization (NMF) plots (top and bottom) representing mean expression clusters of 34 RNA-seq multi-region samples from 16 individual $IDH^{mut}$-AP tumors. **B.** (Left) Heatmap of the mean expression score highlighting pathways enriched in *Neuro* versus *TiME* samples. NES, normalized enrichment score. (Right) GSEA plots for *TiME* versus *Neuro* samples based on our in vivo mouse models associated with terms from Hallmark, Reactome, and KEGG databases and published genesets. Top pathway summary from Biocarta and KEGG databases. Gene sets were compiled from the Gene Ontology pathway database. Significantly enriched gene sets were defined as FDR $< 0.1$, p-value $< 0.005$**. C.** Balloon plot displaying immune infiltration and activity in the murine *TiME* and *Neuro* sample subgroups. The mean enrichment scores, calculated using Gene Set Variation Analysis, for lymphocytes, myeloid cells and exhaustion are displayed for either subgroup. Values greater than 0 denote relative enrichment, those less than 0 depletion. The size and color of the circles reflects the relative enrichment/depletion. **D.** $IDH^{mut}$-AP-T and $IDH^{wt}$-AP (Control) tumors were processed and analyzed by FACS using the mouse lymphoid and myeloid panels, and the resulting high-dimensional data was analyzed using Uniform Manifold Approximation and Projection (UMAP) displaying 6 clusters. UMAP plots show the expression of T cell markers in the previously defined lymphoid clusters and myeloid clusters. **E.** (Top) Manual gating strategy used to identify the myeloid cell clusters comparing wild-type control brain tissue (CTRL; n=4) with $IDH^{mut}$-AP-T tumor tissue (Tumor; n=7). (Bottom) Violin plots comparing CTRL with Tumor, showing significant T cell infiltration in tumor. **F.** Percentages of CD8 and CD4 T cells positive for PD1 and/or TIM3 in $IDH^{mut}$-AP-T tumor samples. Positivity data were derived from flow cytometry staining. (DN=double negative T cells.) **G.** Percentages of CD8 and CD4 T cells positive for PD1 and/or TIM3 in $IDH^{mut}$-AP tumor samples (n=3). Positivity data were derived from flow cytometry staining. Lines connect data points from each of the individual PE-tumors. (DN=double negative T cells).

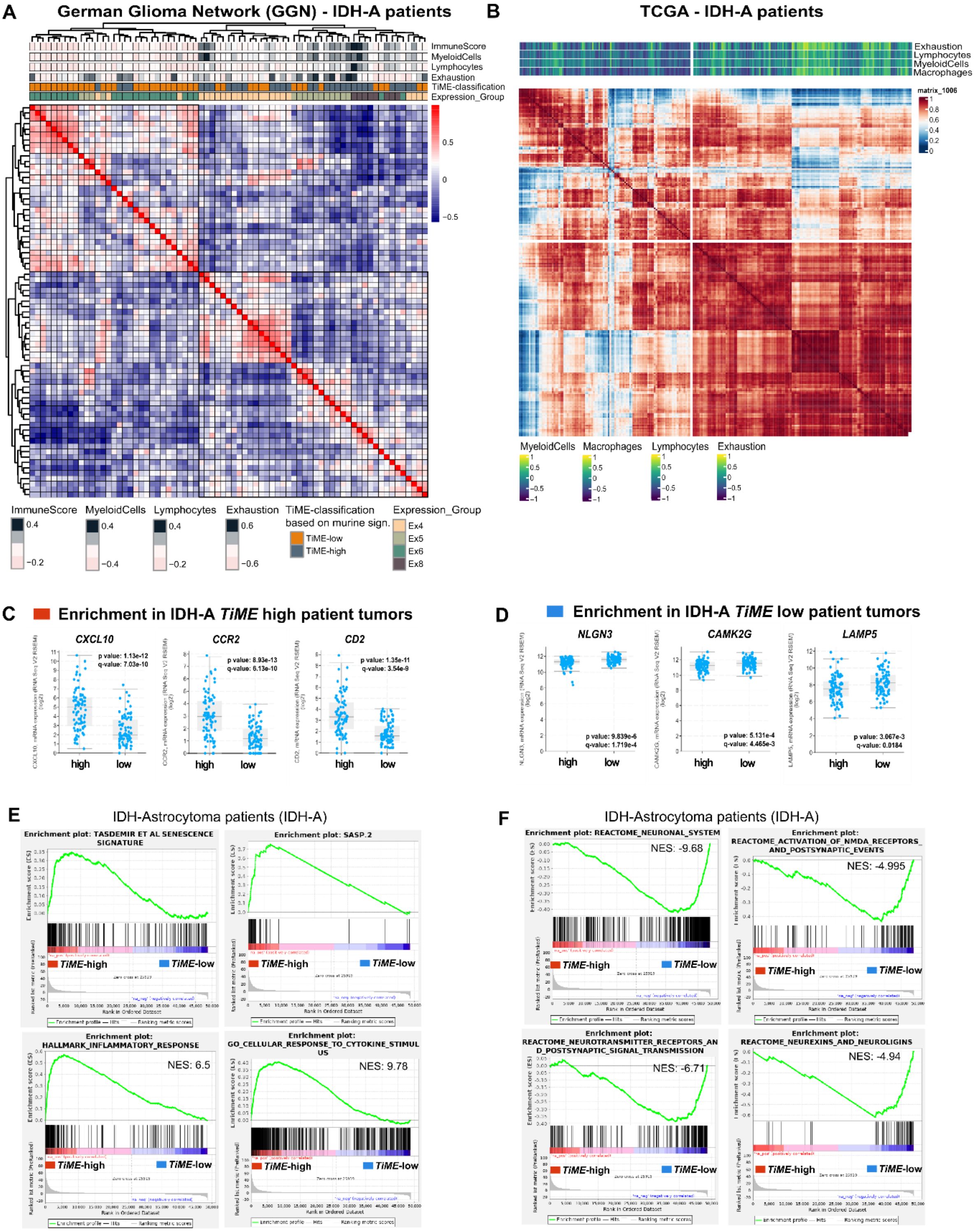

**Figure S7. Murine *TiME* signature identifies a patient tumor state resembling murine *TiME* features. A.** Heatmap representing German Glioma Network (GGN)-IDH A patient tumor cohort, in which expression-based clustering identified clusters enriched for *TiME*-low (orange) or *TiME***-**high (grey). Each square represents one patient sample. RNA-seq-associated expression data was used to derive the expression score. Binder et al. 2019 defined E2-5 IDH-A subgroup labelled [64]. Myeloid cells, Lymphocytes and Exhaustion scores were defined from immune deconvolution. **B.** Heatmap representing TCGA-IDH A patient tumor cohort, in which expression-based clustering identified two clusters. Each square representing one patient sample. RNA-seq-associated expression data was used to derive *TiME*-low and *TiME*-high expression scores. **C.** Box-plots displaying higher mRNA expression levels of 3 genes in TiME-high compared to the TiME-low tumors from the IDH-A TCGA patient cohort. **D.** Box-plots displaying higher mRNA expression levels of 3 genes in *TiME*-low compared to the *TiME*-high tumors from the IDH-A TCGA patient cohort. **E.** Gene set enrichment analysis (GSEA) plots between *TiME*-high and *TiME*-low annotated IDH-A TCGA patient tumors and terms that are enriched in *TiME*-high from the KEGG and REACTOME databases. NES, normalized enrichment score. **F.** Gene set enrichment analysis (GSEA) plots between *TiME*-high and *TiME*-low annotated IDH-A TCGA patient tumors and terms that are depleted in *TiME*-high from the KEGG and REACTOME databases. NES, normalized enrichment score.

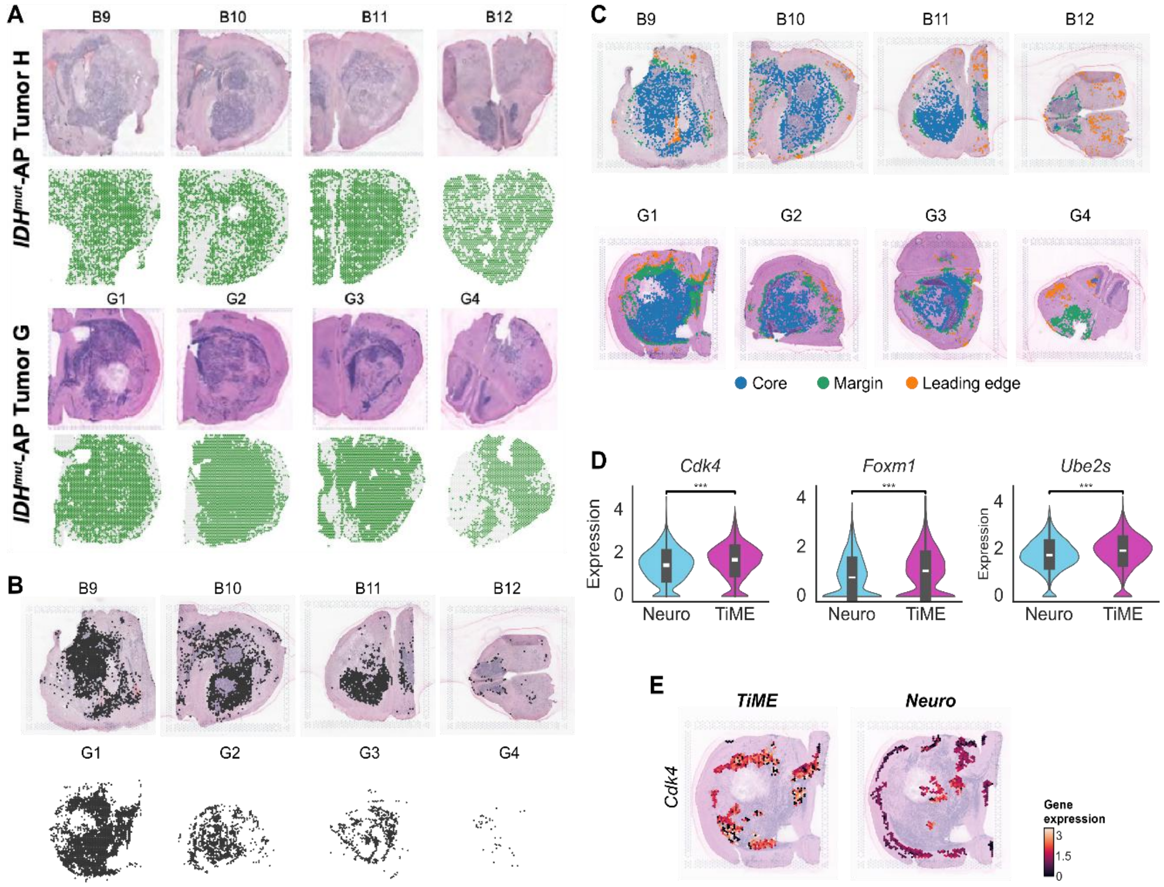

**Figure S8. 10X (Visium) Spatial Transcriptomic analysis of $IDH^{mut}$-AP tumors reveals co-existing *TiME* and *Neuro* regions within individual tumors with distinct proliferative and immune capacity. A.** Coronal sections were obtained from four distinct regions of the mouse brain from 2 individual mice. H&E staining was performed to align the tumor histology with expression data from each individual spot. GFP expression (shown in green) was accessed for each spot (see Methods) to visualize spots containing tumor cells. **B.** Labelling of tumor spots in each slide. Tumor spots (black) were labelled based on Ki67 expression or inferred presence of CNAs using inferCNVpy. **C.** Images of the coronal sections and the manual allocation of the tumor spots to the three regions of the tumor based on nuclei density from the H&E images. **D.** Correlations between *TiME/Neuro* programs and selected cell-intrinsic and tumor microenvironment programs. The color denotes the correlation coefficient, and stars denote the significance of association (Spearman correlation). * $p<0.05$; **$p<0.01$; ***$p<0.001$. **E.** Gene expression of cell cycle genes, *Cdk4*, *Foxm1* and *Ube2s* comparing *Neuro* versus *TiME* phenotypes ***$p<0.001$. F. Spatial mapping of *Cdk4* gene expression across *TiME* and *Neuro* in one slide.

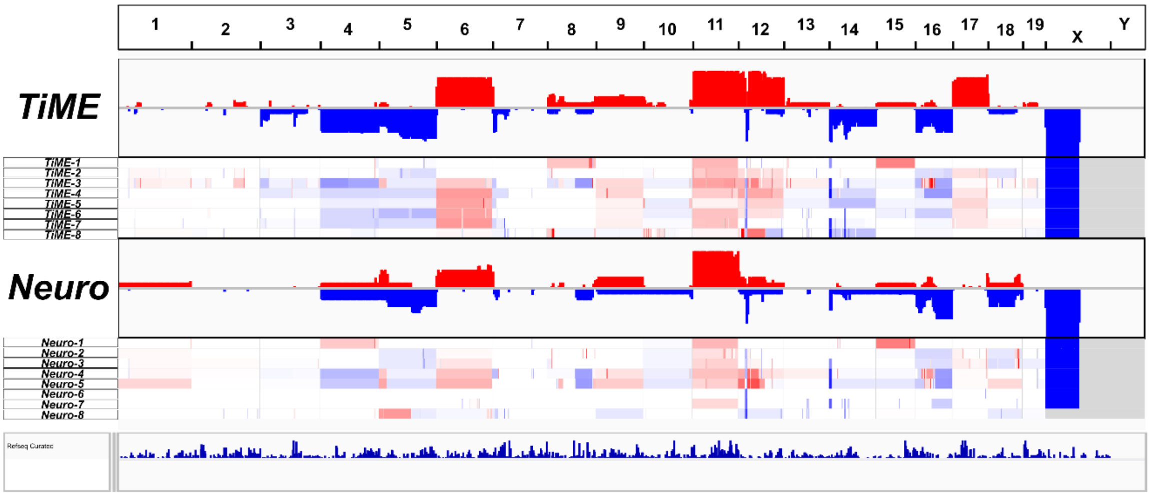

**Figure S9. Clonal and copy-number variants characterize *TiME* and *Neuro* subgroups.** sWGS data were analyzed with the IGV: Integrative Genomics Viewer; the image generated displays distinct CNAs identified in the $IDH^{mut}$-AP -***TiME*** and ***-Neuro*** samples, with each row representing an individual sample (N= 22 murine samples). Sum displays the summary chromosomal alterations of the samples from each group. Red denotes copy number gains; blue denotes copy number losses.
